# Robust single-cell analysis through subsampling reveals hidden naive T cell states in aging

**DOI:** 10.64898/2026.11.25.769365

**Authors:** Elior Rahmani, Samuel Alber, Shlomit Reich-Zeliger, Michal Mark, Oier Etxezarreta Arrastoa, Can Ergen, Allon Wagner, Eli Benuck, Oren Avram, Yun S. Song, Francisco J. Quintana, Ana C. Anderson, Tatjana Chavdarova, Michael I. Jordan, Yixin Wang, Nir Yosef

## Abstract

Single-cell genomics has been instrumental for studying the variation between cell states. Yet, the use of single-cell technologies to study variation between sample groups remains challenging, with findings often failing to replicate across cohorts. Here, we introduce a general framework for robust single-cell analysis that uses subsampling of individuals to identify statistical patterns that hold regardless of which unmeasured characteristics of those individuals covary with the condition of interest. Within this framework, a t-test for differential expression, a chi-squared test for differential composition, and a linear projection for contrastive representation learning outperform state-of-the-art alternatives in cross-cohort replicability. This identifies robustness by design, rather than refined distributional assumptions and model expressiveness, as a principal driver of reproducible discovery in single-cell studies. Applying robust contrastive learning to naive CD4^+^ T cells from human blood, we uncover eleven replicating age-associated subpopulations, largely uncharacterized, that express programs of other states and go undetected by standard analysis. One of them is most strongly defined by CTLA4, a checkpoint receptor considered a hallmark of antigen-experienced and regulatory T cells, yet carries a naive surface phenotype and is distinct from regulatory T cells. This population is conserved in mice and increases in frequency with age in both the CD4^+^ and CD8^+^ compartments. Upon stimulation, these cells exhibit attenuated proliferation compared with conventional naive T cells and enrichment of regulatory phenotypes. Blocking CTLA4 signaling largely restores the downstream activation program to that of conventional naive cells, suggesting these cells may be a reversible contributor to the age-associated decline in naive T-cell responsiveness. By prioritizing robustness over richer models, our framework enables discovery of previously hidden cellular heterogeneity and offers a general strategy for improving resolution and replicability in single-cell genomics. Code is available at github.com/robust-precision-medicine.

## Introduction

Single-cell studies have effectively elucidated cellular variation intrinsic to an organism, including cell-type-specific genetic programs, cell differentiation, and tissue development [1–3]. These processes typically produce strong and reproducible molecular signatures that can often be detected from a small number of single-cell samples (replicates), even in the presence of ascertainment and experimental biases (Figure 1a). In contrast, studying a heterogeneous condition that exhibits a broad spectrum of molecular and phenotypic variation across individuals, such as age-associated changes in immune function [4, 5], presents greater challenges. The molecular signatures of such heterogeneous conditions often fail to replicate across datasets (Figure 1b), limiting the ability of single-cell genomics to provide consistent biological insights.

**Figure 1:**
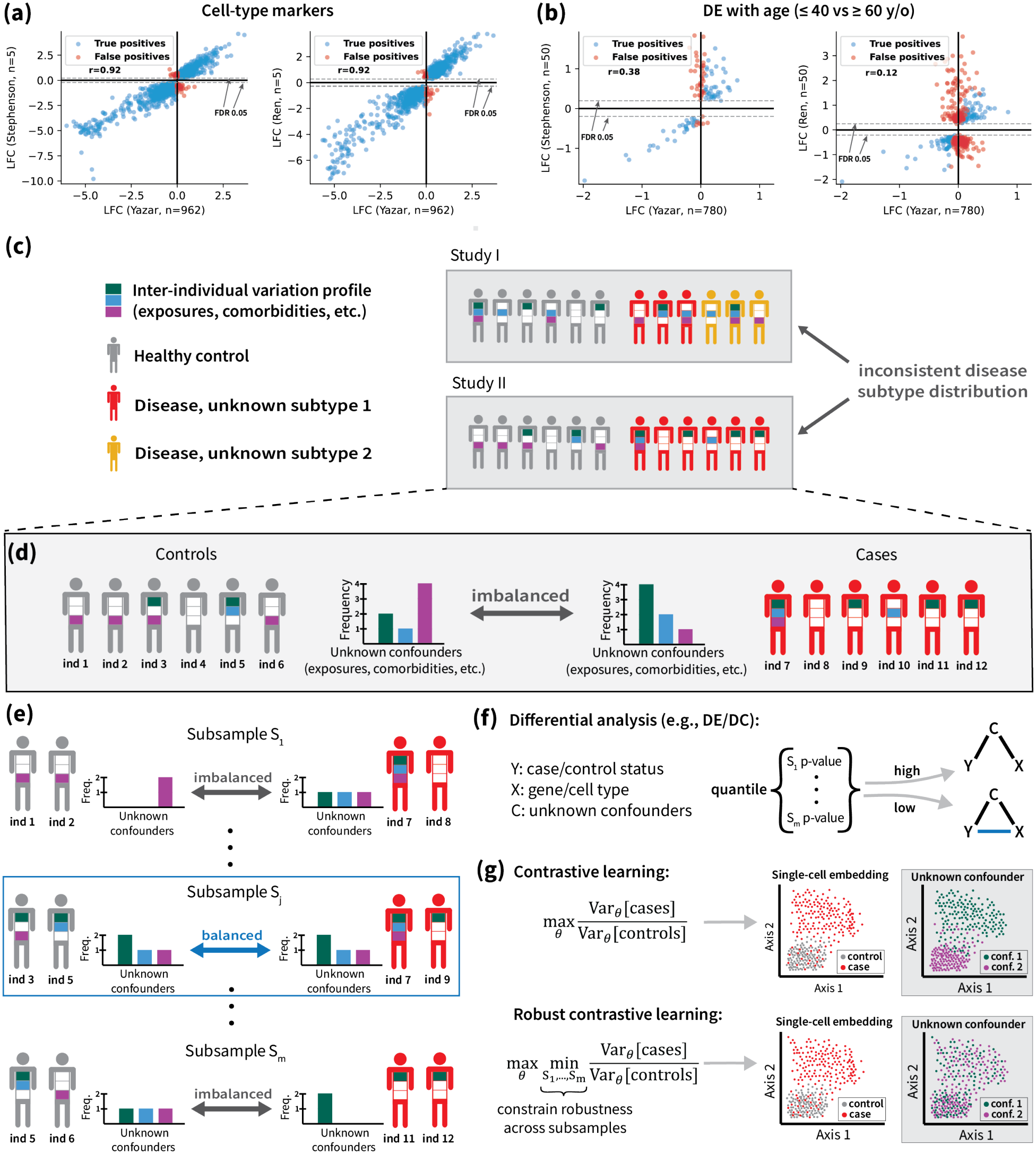
Addressing heterogeneity and confounding through data subsampling. (a) Log fold change (LFC) estimates of CD4 T cell marker genes across independent PBMC datasets. Shown are LFCs for significant genes derived from small subsets of the Stephenson and Ren datasets (y-axes; n=5 individuals) [14, 15], with true and false positive labels defined using the Yazar dataset (x-axis; n=962 individuals) [16]. (b) Same as (a), but for genes differentially expressed with age in CD4 T cells using larger subsets of the Stephenson and Ren datasets (n=50 individuals). (c–d) Conceptual illustration: inconsistencies across studies can arise from differences in the distribution of unknown disease subtypes or from imbalances between condition groups with respect to inter-individual variation (unknown confounders; illustrated by green, blue, and purple colors). (e) Some data subsamples may, by chance, be balanced for unknown confounders. (f) Statistical evidence across a sufficient fraction of subsamples is consistent with unconfounded correlation. (g) Unlike a standard contrastive model, a robust contrastive model uses consistency across subsamples to capture cellular heterogeneity independent of confounders.

Inconsistencies between studies can arise for a variety of reasons related to experimental design and data analysis, including poor data quality, lack of protocol standardization, and differences in data normalization. While these factors can, in principle, be controlled to a large degree, we highlight two key factors that are typically uncontrolled and pervasive in observational data and are expected to impede consistency across studies. First, different studies of the same heterogeneous condition may differently represent distinct subsets of effects within the population; for instance, due to different prevalence of unknown disease subtypes (Figure 1c). Second, unaccounted *confounders* — unwanted sources of variation due to cohort-specific ascertainment or experimental biases that correlate with both condition and molecular readouts — can lead to spurious findings (Figure 1d). Although methods exist to adjust for known covariates and batch effects [6–8] and to estimate latent confounders [9, 10], in practice, fully addressing unknown confounding remains an open problem — particularly when latent variation is entangled with the condition of interest.

These challenges are particularly pronounced in datasets with fewer than several hundred individuals. At small scales, studies of a heterogeneous condition may not adequately represent the full spectrum of variation across the population. Moreover, confounding effects are virtually inevitable: even randomized clinical trials, the gold standard for mitigating confounders, typically require sample sizes in the hundreds to prevent biases between condition groups [11, 12]. Insufficient random sampling from a population is expected to introduce *incidental* confounders, as condition groups may remain inadvertently imbalanced with respect to inter-individual variation: factors that are correlated with molecular variation, such as demographics, environmental exposures, and comorbidities [13]. These inevitable small-sample biases occur independently of, and can be further compounded by, study or experimental design flaws, which introduce *systematic* confounders — a limitation that is inherent to virtually all observational data regardless of sample size.

To overcome these challenges, we propose a framework for robust single-cell analysis that uses subsampling of individuals to identify molecular patterns that hold regardless of which unmeasured characteristics of those individuals covary with the condition of interest. By requiring this invariance, rather than increased model complexity, the framework naturally mitigates cohort-specific biases and enhances cross-dataset replicability. Applied to diverse analysis tasks — including differential gene expression (DE), differential cell-type composition (DC), and contrastive representation learning — it markedly improves replicability while accurately prioritizing true signals. When applied to investigate cellular heterogeneity with age, this approach reveals unexpected diversity within naive T cells, uncovering eleven age-associated subpopulations that elude standard analysis and challenging the classical view of this compartment as largely homogeneous.

## Results

### Methods overview: data subsampling meets unknown biases

Suppose our case-control dataset contains a subset of case individuals and a subset of control individuals that are matched (balanced) for all inter-individual variation that confounds our analysis (Figure 1e). Analyzing only this balanced subset would be a natural strategy for mitigating confounding effects. However, this cannot be achieved directly since we do not know which data subsets are balanced (or approximately balanced) with respect to the unknown confounders. Instead, we can approximate this strategy to attenuate confounding by evaluating the statistical test or model of interest across many random subsamples (of the case and control groups) and basing our conclusions on the subsamples that yield the weakest signals.

In the context of DE analysis of a gene, this amounts to computing a p-value for each subsample and calling the gene’s DE status based on subsamples with the least statistical evidence. As an extreme example, if at least one subsample is unconfounded, then a sufficiently small value of the largest p-value across subsamples implies a genuine signal of differential expression between cases and controls. This rationale applies broadly to comparative analyses, such as DE and DC, and is expected not only to mitigate confounding but also to highlight effects that are consistent across unobserved (unlabeled) disease subtypes present in the data.

Using the maximum p-value across subsamples to draw conclusions is expected to be overly conservative and thus underpowered. We therefore developed a non-parametric procedure to estimate the fraction of confounded subsamples, replacing the maximum statistic with a minimal quantile that achieves a target false discovery rate (FDR) (Figure 1f). Although any statistical test can be used within this framework, we employ the *t*-test and the chi-squared test for DE and DC analyses, respectively. We chose these tests for computational efficiency and to demonstrate that our framework improves robustness over state-of-the-art models despite relying on simple statistical tests that are notorious for their inflated empirical FDRs in standard DE [17] and DC analyses [18].

We further extend our subsampling strategy to learn latent cell embeddings. Standard cell embedding methods rely on unsupervised latent variable models, such as principal component analysis (PCA) and variational autoencoders (VAE) [6, 7, 19]. These models primarily capture dominant factors in the data, such as cell type, cell state, and technical artifacts, which may obscure more subtle molecular signals that are intrinsic to cellular heterogeneity within a condition (i.e., among cases). Contrastive models, instead, can be designed to capture condition-specific heterogeneity more effectively.

Unlike self-supervised contrastive learning methods, which contrast augmented views of the same cell against other cells to better resolve cell types and states [20, 21], here we employ a form of contrastive learning that yields *contrastive cell representations*: latent embeddings that highlight cell-state variation that is more pronounced (enriched) within cases compared to controls [22, 23].

We learn contrastive cell representations by maximizing the ratio of variance in the latent space between case and control cell embeddings. However, such representations can still be driven by unknown confounders. The spurious signal from a confounder depends on the specific case-control imbalance that produces it, so it weakens in subsamples of cases and controls that happen to be better balanced, whereas a genuine, condition-intrinsic signal persists however cases and controls are sampled. Requiring the contrastive objective to hold across all subsamples therefore retains real effects while suppressing confounding (Figure 1g).

### Robust differential expression analysis via subsampling-based *t*-test

We benchmarked a *robust t-test*, which integrates a standard *t*-test with our data subsampling approach, against several methods for DE analysis: a standard *t*-test, a Wilcoxon rank-sum test, and three pseudo-bulk methods: DESeq2 [24], edgeR [25], and limma [26]. While numerous methods for DE analysis exist, these are among the most widely used. Moreover, the latter three were shown to achieve state-of-the-art performance and overall good control of FDR in single-cell genomics [17].

We first leveraged a large dataset of single-cell RNA-seq (scRNA-seq) of peripheral blood mononuclear cells (PBMCs) from Yazar et al. [16] (n=962 individuals) to establish a gold standard for DE analysis with three factors: age (*≤*40 versus *≥*60 years old), sex, and cell-type identity (determined a priori using cell-type markers). Gold-standard differentially expressed genes (DEGs) and non-DEGs were defined based on consensus across the benchmarked methods (Methods). Identifying replicable age-associated DEGs represented the most challenging scenario among the three, as aging effects on gene expression were expected to be largely modest in magnitude and variable across individuals. In contrast, sex- and (more so) cell-type–associated markers served as positive controls, for which DE signals were anticipated to be stronger and more consistent across individuals, datasets, and methods.

We then evaluated the ability of the different methods to recover this gold standard when applied to independent datasets. To this end, we separately analyzed three additional cohorts of PBMCs for which age, sex and cell-type labels were available [14, 15, 27]. We focused our evaluation on CD4^+^ and CD8^+^ T cells, the cell populations exhibiting the most DEGs associated with age in the Yazar et al. data (265, 26, and 3,003 gold-standard DEGs for age, sex, and cell-type markers, respectively). The robust *t*-test achieved the highest area under the receiver operating characteristic (ROC) curve (AUC=0.95, compared with *≤* 0.84 for other methods) in identifying gold-standard age-associated DEGs, while controlling the FDR (Figure 2a). To provide a comprehensive comparison, we also ranked methods using additional criteria: the number of DEGs identified, correlation of estimated and gold-standard effect sizes, and concordance of effect directions. When ranking methods on each metric and averaging these ranks across all five metrics, the robust *t*-test consistently outperformed alternative methods (Figure 2b); this held true across different sample sizes and finer cell-type annotations (Supplementary Figures

**Figure 2:**
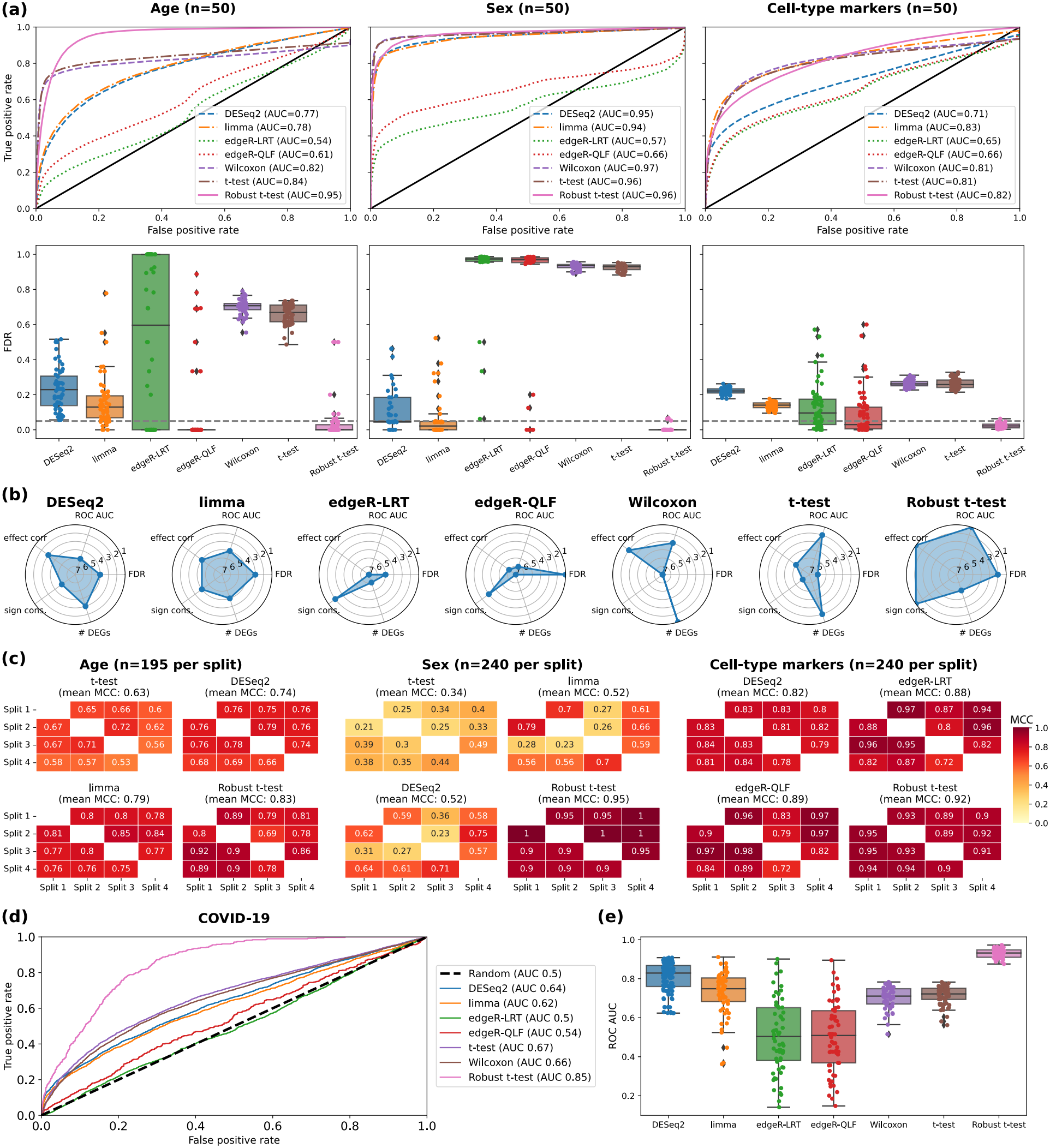
Benchmarking replicability in differential expression analysis. (a) Performance in identifying gold-standard DEGs associated with age, sex, and cell-type identity, assessed by mean ROC curves and false discovery rate (FDR) distributions across 60 randomly drawn data batches (*n* = 50 individuals each; 20 batches from each of three independent datasets). Dashed lines: target FDR (0.05). (b) Rank-based summary of performance for age-associated DEGs across the same 60 batches, showing area under the ROC curve (AUC), FDR, number of DEGs called, correlation between estimated and gold-standard effect sizes (“effect corr”; effect sizes are subsample averages, not robust estimates; see Methods), and concordance in effect direction (“sign cons.”). Radial axes: average method rank (higher is better). (c) Consistency of DEG detection across four random, disjoint partitions (splits) of the Yazar et al. dataset: for each ordered pair, DEGs from the row partition evaluated against those called in the column partition, with agreement quantified by the Matthews correlation coefficient (MCC; higher is better). (d) ROC curves in the Ren et al. dataset for validating mild/moderate COVID-19 DEGs identified in Stephenson et al. (e) Consistency of SLE DEGs across ten random discovery/validation splits of the Perez et al. dataset (ROC AUC distribution).

As expected, methods varied less in performance for sex and cell-type markers than for age (Figure 2a-b). The robust *t*-test, however, achieved the best average rank across the five metrics and the three comparative scenarios and was the only method that consistently maintained FDR control (Supplementary Figures

To assess whether larger datasets with hundreds of individuals may allow existing methods to perform on par with the robust *t*-test, we partitioned the Yazar et al. dataset (n=962 individuals) into large, disjoint portions, each treated as an independent cohort, and evaluated the consistency of each method’s results across these partitions. Since these partitions derive from a single dataset, they are expected to be more alike than truly independent datasets, so this analysis likely overestimates the cross-dataset consistency of all methods, and does so most for the methods least robust to differences between datasets. Nevertheless, the robust *t*-test consistently performed as the best or on par with the top-performing methods across all scenarios; in particular, it was the only method that maintained FDR control across all evaluations (Figure 2c and Supplementary Figure

Next, we benchmarked the methods for their consistency in detecting disease-associated DEGs across two independently collected PBMC COVID-19 cohorts—a UK-based cohort from Stephenson et al. (22 controls, 55 cases) and a China-based cohort from Ren et al. (20 controls, 42 cases; counts after quality control and filtering, see Methods) [14, 15]. The two cohorts differ in ancestry, recruitment, and disease severity stratification, providing a challenging test of cross-dataset replicability. For each method, we used the dataset from Stephenson et al. to identify DEGs between COVID-19 patients and healthy controls in seven major cell types (Methods). We first focused on mild/moderate COVID-19 cases, expecting this to be a more challenging scenario than severe cases, where stronger effects were anticipated. We then designated the DEGs identified in Stephenson et al. as the gold standard and evaluated each method’s ability to recover them in the Ren et al. dataset. The robust *t*-test was the top-performing method in terms of AUROC, achieving a 27% improvement over the second-best method (Figure 2d). We repeated the analysis, using the dataset from Ren et al. for discovery and the dataset from Stephenson et al. for validation and (in a separate set of tests) comparing the healthy controls to the severe COVID-19 cases. Considering both AUROC and the power to identify consistent DEGs, the robust *t*-test was the top-performing method across all combinations of discovery/validation datasets and disease severity, except in one setting where it ranked second (Supplementary Figure

As a second disease test case, we evaluated all methods in identifying DEGs associated with systemic lupus erythematosus (SLE) using a large PBMC dataset from Perez et al. (160 cases and 99 controls) [27]. In the absence of a second large PBMC dataset with SLE cases, we assessed each method’s consistency across ten random discovery/validation splits of the individuals in the Perez dataset. As before, the robust *t*-test was the top-performing method across all metrics (Figure 2e and Supplementary Figure

### Robust differential composition analysis via subsampling-based chi-squared test

We benchmarked a *robust chi-squared test*, which integrates a standard chi-squared test with our data-subsampling approach, against methods commonly used for DC analysis, including a standard chi-squared test, linear regression, robust linear regression, and negative binomial regression, as well as three methods developed specifically to control the FDR in DC analysis: scCODA [28], sccomp [29], and propeller [30].

We first evaluated each method’s ability to detect established age-associated changes in peripheral blood cell composition (*≤*40 versus *≥*60 years old) using the same four datasets as in the DE benchmarks [14–16, 27]. We assessed the false discovery rate and sensitivity of these analyses using a literature-derived gold standard. We defined a cell type as gold-standard differentially abundant with age if consistent evidence was reported across at least two independent studies in the literature — excluding the four benchmark datasets — with no identified study reporting a significant change in the opposite direction (see Methods and Supplementary Table

For all benchmark methods, we set the target FDR to 5%. With that, the robust chi-squared test achieved the lowest empirical FDR when the total sample size was at least 20 (10 per age group), and it was the most sensitive among methods that controlled FDR at the target level; no method controlled FDR at smaller sample sizes (Figure 3a). The analysis was particularly challenging in the Ren et al. dataset due to a severe imbalance in COVID-19 status between the two age groups (higher case prevalence in the *≥*60 group), which led most methods to spuriously call cell composition changes driven by COVID-19 status, thereby further increasing empirical FDR. When excluding the Ren et al. dataset from evaluation, the robust chi-squared test achieved the highest sensitivity among FDR-controlling methods (Figure 3b). Restricting the analysis to the particularly challenging Ren et al. dataset, only the robust chi-squared test and scCODA controlled FDR at the target level, with scCODA achieving marginally higher sensitivity (Supplementary Figure

**Figure 3:**
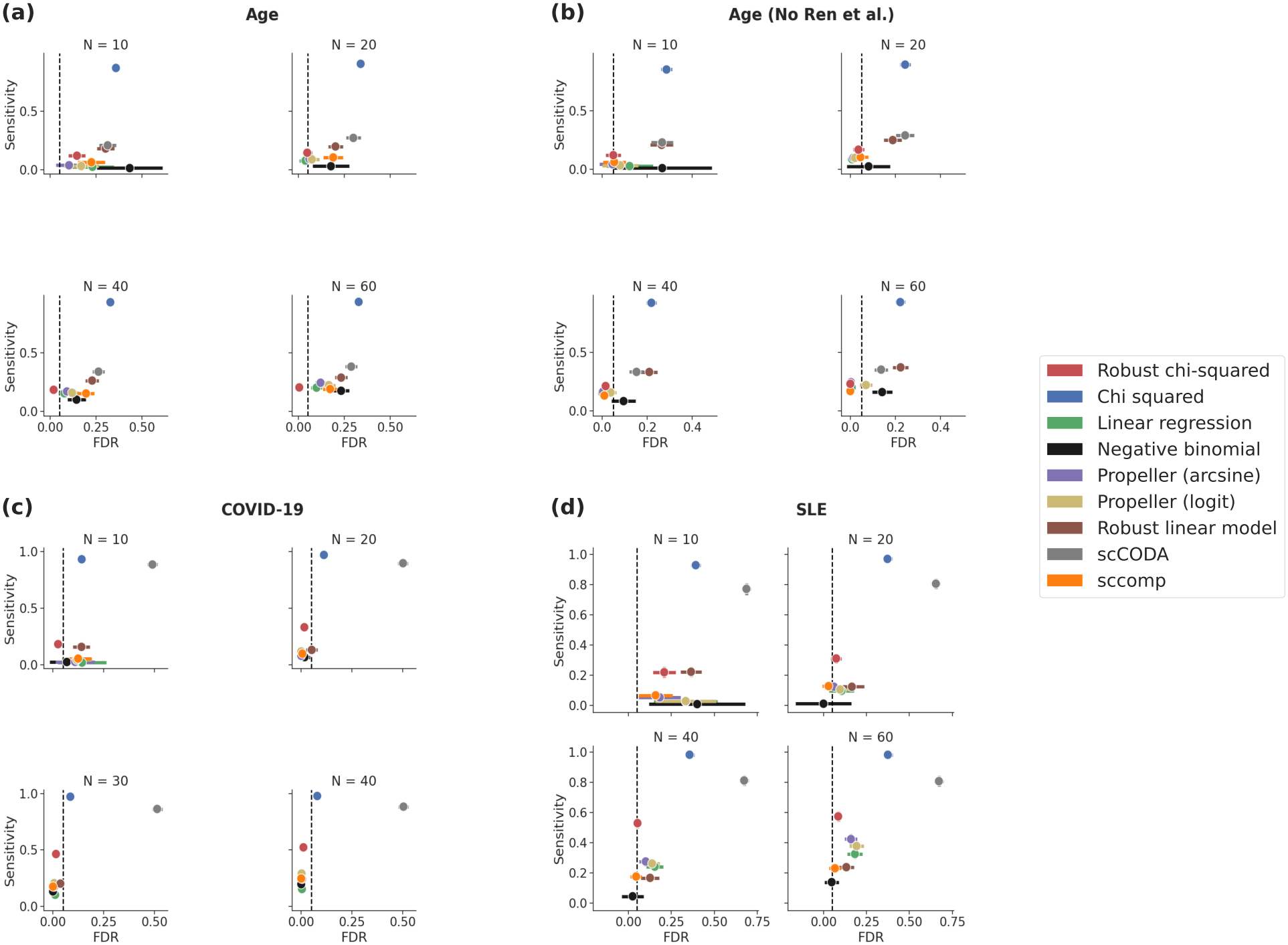
Benchmarking replicability in differential composition analysis. Empirical false discovery rate and sensitivity in identifying changes in peripheral blood cell composition associated with (a–b) age, (c) COVID-19, and (d) SLE. For each condition, performance was evaluated across randomly drawn data batches per batch size (*n ∈ {*10, 20, 40, 60*}* individuals with balanced condition groups): for age, 62 batches from each of four datasets; for COVID-19, 125 from each of Stephenson et al. and Ren et al.; and for SLE, 250 from Perez et al. Dashed vertical lines indicate the target false discovery rate (FDR) of 0.05; error bars show 95% binomial confidence intervals computed across these batches.

Using the Stephenson and Ren datasets, we next analyzed DC in seven abundant cell types that are consistently reported to vary in peripheral blood composition in COVID-19 and were designated as gold standard (see Methods and Supplementary Table

Lastly, we used the Perez et al. dataset to investigate SLE-associated DC. In the absence of multiple large-scale studies to define a reliable literature-curated gold standard, we defined our gold standard by holding out a subset of the data, applying all the DC methods to that left-out portion, and declaring the gold standard using a plurality vote procedure (Methods). We then used the remaining (non-held-out) data batch to estimate empirical FDR, focusing on 13 abundant cell types (mean composition *≥* 1%). The robust chi-squared test outperformed all alternative methods, achieving the highest sensitivity among those with low empirical FDR (Figure 3d). As an alternative metric, we also quantified inconsistencies across random data splits (Methods), finding a similar result (Supplementary Figure

### Robust contrastive learning identifies replicable disease heterogeneity tracking clinical severity

We next applied our framework to contrastive representation learning, yielding robust contrastive learning (RCL). Contrastive-representation methods such as cPCA [22] and cVI [23] aim to learn variation that is enriched in disease cases relative to control groups, but by fitting a single contrast over the full dataset they can be driven by cohort-specific or technical confounding. In RCL, the subsampling principle that underlies our approach for robust differential analysis becomes implicit: rather than resampling the data, RCL optimizes a min–max objective that retains only case-enriched variation robust to the worst-case subset of cases and controls, thereby suppressing confounding and recovering the most reproducible contrastive signal rather than the strongest one in any single data subset (Methods).

We benchmarked our RCL framework against contrastive PCA (cPCA) [22] and contrastive variational inference (cVI) [23]. We first focused on blood lymphocytes in COVID-19, which exhibit prominent interferon and activation programs that vary across patients — often tracking disease severity — providing a clear test case for evaluating contrastive representation models for capturing variation under realistic biological and technical settings [14, 31–33]. We compared the contrastive models using the dataset from Stephenson et al. as the discovery set and the dataset from Ren et al. as the replication set. We divided the samples in the discovery set into cases (COVID-19 patients with any severity) and controls (healthy study subjects) and inferred contrastive models using RCL and the two benchmark methods (two-dimensional hidden representation per method). We first considered models for naive CD8^+^ T cells, which we anticipated to be among the most challenging of the abundant cell populations, as they lack direct induction of infection-driven programs.

As a first performance metric, we projected the replication set onto the contrastive representation space obtained with the discovery set, expecting a successful contrastive model to reveal greater cell-level heterogeneity (and therefore higher variance) in cases than in controls. We quantified, for each study subject in the replication set, their *individual-level* variance: the variance of the embedding across all their cells. Notably, COVID-19 status was strongly confounded with batch in the discovery set, as seen in the concentration of Batch 1 individuals among cases (Figure 4a). Nevertheless, we found that with RCL, the separation between cases (higher individual-level variance) and controls (lower variance) was well maintained in the replication set (p=0.0022, Wilcoxon on individual-level variance) compared to the two benchmark methods (p*≥* 0.29). This case-enriched variance detected by RCL’s contrastive projections highlighted interferon-stimulated genes (ISGs; notably *IFI27* and *IFI44L*, Figure 4a). This is consistent with interferon exposure driving ISG expression in naive T cells during viral infection despite minimal antigen-driven activation.

**Figure 4:**
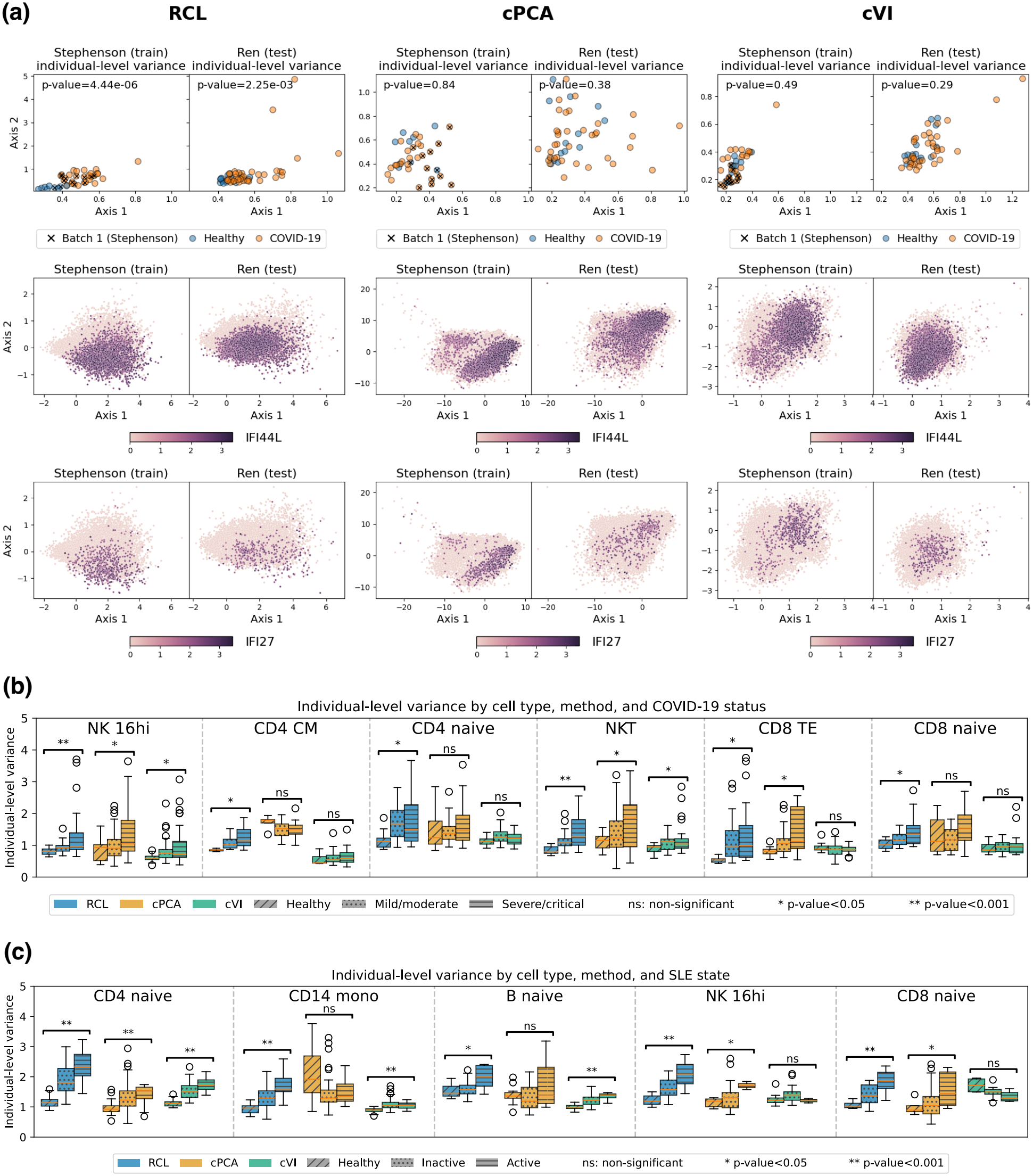
Benchmarking replicability of contrastive cell-representation models. (a) Naive CD8^+^ T cells: contrastive models for COVID-19 trained on the Stephenson data and replicated in the Ren data. Top: individual-level variance of the cell embeddings along the two learned axes, by group (COVID-19 vs. healthy) and model (columns); each point represents one study subject; p-values were calculated using the Wilcoxon rank-sum test. Bottom: single-cell embeddings of the same models, colored by expression of *IFI44L* and *IFI27*. (b) COVID-19: disease severity stratification in the Ren data using cell–type–specific models trained on the Stephenson data. Boxplots show the distribution of individual-level variance by method and cell type with outliers excluded for visualization purposes; p-values were calculated using linear regression of individual-level variance on severity. (c) SLE: same as (b), but for SLEDAI-defined stratification in non-European individuals from the Perez data using models trained on European individuals in the data.

Extending the analysis to five other cell populations abundant in these datasets yielded similar results: RCL consistently replicated case–control differences in individual-level variance across cohorts (Supplementary Figures

We next applied the different methods to SLE using the PBMC dataset from Perez et al. For each of five abundant cell populations, we trained models using cells from individuals of European ancestry and tested on non-European individuals (Methods). RCL and cVI performed similarly, each showing replicated case–control differences in individual-level variance in four of five cell types, whereas cPCA did so in only one cell type. Similarly to the COVID-19 analysis, the learned cell representations of most models visibly corresponded to variation in *IFI27* and *IFI44L* (Supplementary Figures

Train–test splits drawn from a single dataset can allow cohort-specific confounders to persist across the split. Sequencing batch offers a concrete example: case–control status is strongly correlated with it in both the European and the non-European individuals (Supplementary Figures

Stratifying patients by the SLE Disease Activity Index (SLEDAI) showed that RCL-derived individual-level variance increased with disease activity across healthy, inactive, and active disease states consistently across cell types, whereas cVI and cPCA showed inconsistent patterns (Figure 4c). Together, these analyses show that replicating a case–control difference is not, on its own, evidence of a meaningful representation. In both COVID-19 and SLE, only RCL consistently produced embeddings in which individual-level variation tracked clinical state.

### Robust contrastive learning reveals age-associated heterogeneity in naive T cells

The difficulty of learning a replicable contrastive representation depends on the balance between the case-enriched biological heterogeneity of interest and the confounding present in the data. In COVID-19 and SLE, the biological effect dominates: systemic immune activation drives a pronounced, coordinated response across many genes. In age-associated variation in naive T cells the balance is far less favorable, since molecular effects are markedly weaker relative to the confounding present. Having established RCL’s ability to recover replicable heterogeneity, we turned to this more challenging setting.

Age-related decline in the number and function of naive T cells compromises immune responses and is a hallmark of immunosenescence [34, 35]. Recent studies have identified molecular and functional diversity among naive T cells [36–40], yet the full landscape of age-related changes remains partially characterized. In particular, subtle age-associated programs in specific (and possibly rare) subsets of naive T cells may evade detection by standard transcriptomic approaches. We applied RCL to identify naive CD4^+^ T cell variation enriched in aged (*≥*60 years) versus young (*≤*40 years) individuals, hypothesizing that a successful model would reveal subtle age-associated modification of the naive compartment, beyond the overall decline in numbers.

We used the Perez SLE PBMC cohort from our benchmarks above, which offered a favorable balance between the number of study subjects and the number of cells per sample among the datasets we considered. The analysis included naive CD4^+^ T cells from 136 individuals aged *≤*40 and 33 aged *≥*60, contributing 218,602 and 37,067 cells, respectively. It included both healthy and SLE individuals (84 controls and 85 cases) to increase sample size, with the expectation that RCL’s robustness across data subsamples would help capture age-associated variation rather than disease status.

We first confirmed the well-known decrease in naive CD4^+^ T cell frequency with age (Figure 5a). We then learned a 10-dimensional contrastive representation of these cells. As anticipated, individual-level variance increased with age in the discovery data and replicated in three independent PBMC datasets [14–16] (Figure 5b). The same association held within disease strata, with individual-level variance increasing with age separately among healthy controls, SLE cases, and COVID-19 cases (Supplementary Figure

**Figure 5:**
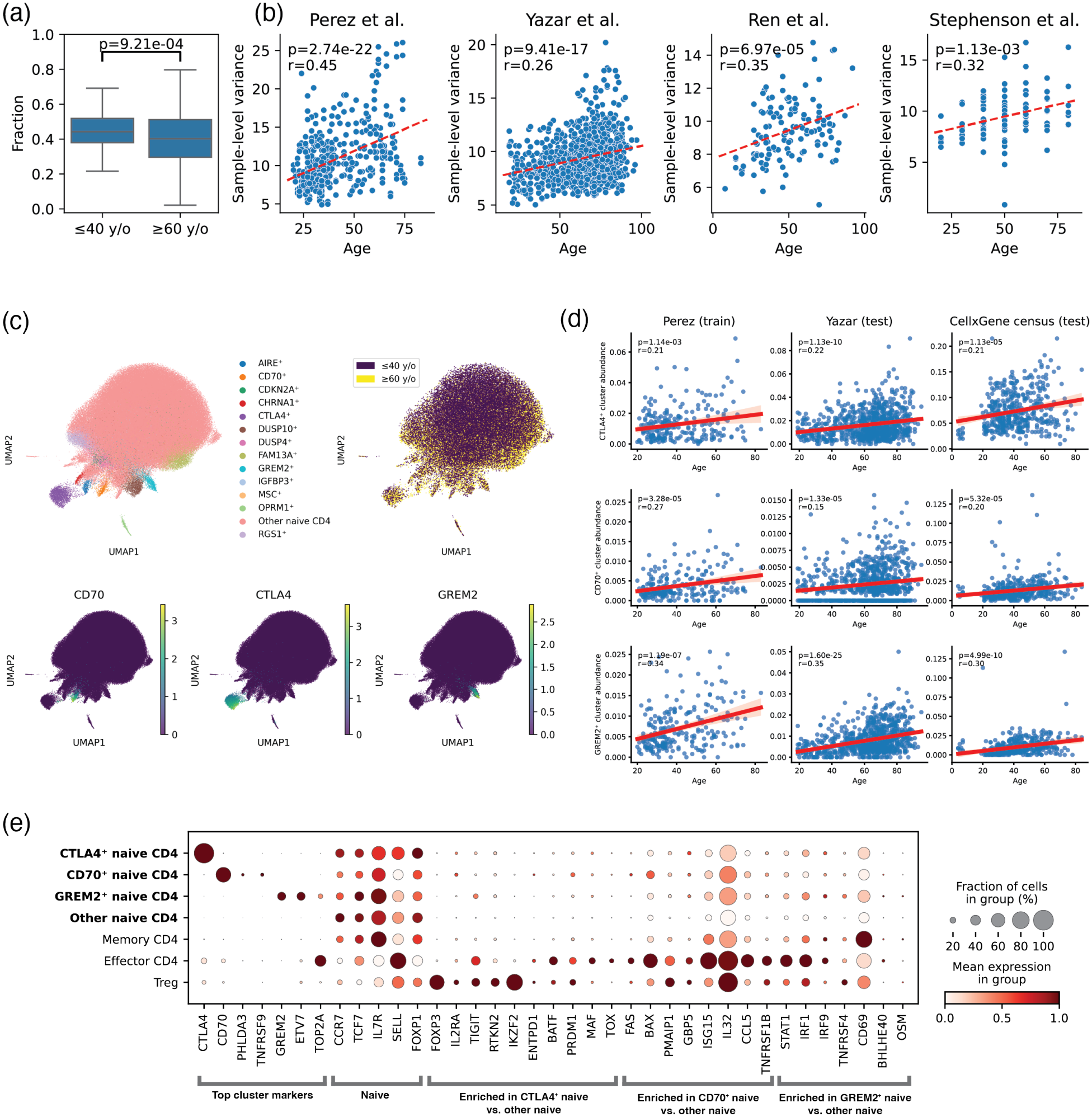
**Robust contrastive learning reveals age-associated heterogeneity in naive CD4**^+^ **T cells.** (a) Distribution of naive CD4^+^ T cell fraction (per sample, out of total cells) in the Yazar dataset, stratified by age group. (b) Sample-level variance of the RCL components as a function of age across four PBMC datasets, using all samples across the full age range; each dot represents one study subject (sample). (c) UMAP visualization of the RCL representation, highlighting 13 clusters enriched with age in the Perez discovery dataset. Each cluster is labeled by its most highly expressed gene relative to all other naive CD4^+^ T cells. (d–e) Characterization of the CTLA4^+^, CD70^+^, and GREM2^+^ clusters: (d) fraction within the naive CD4^+^ compartment as a function of age in the Perez and Yazar datasets and in the CellxGene Census; and (e) expression patterns of the clusters compared with other naive CD4^+^ T cells and with antigen-experienced CD4^+^ T cell populations, where color represents mean expression, scaled to the maximum across groups, and dot size represents the fraction of cells expressing the gene.

Clustering in the contrastive embedding space can reveal novel cell subsets that are differentially represented between cases and controls. This analysis detected thirteen clusters that showed a significant association with age (Figure 5c), all in the direction of increased frequency within the naive CD4^+^ compartment (p*<*0.05, FDR adjusted), which itself declines with age (Figure 5a). Notably, each of these subpopulations has a median abundance below 5% of naive CD4^+^ T cells, a scale at which abundance estimates are expected to be noisy, limiting statistical power to detect replicable age associations. Nonetheless, after projecting the large, held-out Yazar dataset onto the discovery representation space and assigning its cells to the discovery clusters (Methods), the age-associated increase replicated for ten of the thirteen subpopulations (p*<*0.05; Figure 5d and Supplementary Figure

Three of the five sample-wide age-associated subpopulations occupied a coherent region of the embedding in each of the four PBMC datasets evaluated (Supplementary Figures

Differential expression analysis against other naive CD4^+^ T cells showed that all three age-associated subpopulations retained canonical naive markers, including *CCR7*, *TCF7*, *IL7R*, *SELL*, and *FOXP1*, while up-regulating genes associated with activation, effector, or regulatory phenotypes (Figure 5e; Supplementary File 1). These expression patterns were consistent across the four PBMC datasets we analyzed (Supplementary Figure

Relative to other naive CD4^+^ T cells, the CTLA4^+^ cluster was distinguished by *CTLA4*, its most differentially expressed gene by a wide margin. *CTLA4* is a regulatory T (Treg)-associated immune checkpoint [41], and the cluster showed increased expression of several other canonical Treg-associated genes, including *FOXP3*, *IL2RA*, *TIGIT*, *RTKN2*, *IKZF2* (Helios), and *ENTPD1* (CD39) [42] — together with *DUSP4*, a phosphatase that stabilizes *FOXP3* [43], and *FCRL3*, linked to Treg dysfunction [44]. This enrichment, however, is relative to other naive cells; Tregs expressed these markers at markedly higher levels than the CTLA4^+^ cluster (Figure 5e and Supplementary Figure

Beyond the Treg-associated signature, the CTLA4^+^ cluster exhibited elevated expression of transcription factors associated with effector differentiation and T-cell dysfunction (*BATF*, *PRDM1*, *MAF*, and *TOX*), as well as activation markers (*HLA-DRA*, *HLA-DRB1*, *TNFRSF4*, *TNFRSF1B*, *ICOS*). As with the Treg-associated genes, this elevation is relative to other naive CD4^+^ T cells; effector CD4^+^ populations expressed these markers at markedly higher levels than the CTLA4^+^ cluster (Figure 5e and Supplementary Figure

The CD70^+^ cluster was most notably defined by high expression of CD70, a co-stimulatory molecule that is known to accumulate on T cells with age and contribute to age-associated immune dysfunction through enhanced inflammatory cytokines and susceptibility to apoptosis [45]. Consistent with a dysfunctional state, the cluster expressed *TNFRSF9* (4-1BB), *PRDM1* (Blimp-1), and *ENTPD1* (CD39), all associated with a weak activation or differentiation signal [46–48]. Multiple pro-apoptotic genes were upregulated, including *FAS*, *BAX*, and the p53 target genes *PHLDA3* and *PMAIP1* [49, 50]. Despite retaining the canonical naive transcriptional markers, this cluster also upregulated activation-inducible MHC class II genes (*HLA-DRB1*, *HLA-DRB5*, *HLA-DQB1*, *HLA-DPA1*, *CD74*) [51]. Additionally, the cluster expressed interferon-stimulated genes (*GBP5*, *ISG15*), inflammatory mediators (*IL32*, *CCL5*), and the TNF receptor *TNFRSF1B*. Collectively, these cells appear to represent IFN-responsive, inflammatory, and apoptosis-primed T cells that accumulate with age within the phenotypically naive CD4^+^ T cell compartment.

The GREM2^+^ cluster showed a pronounced type I interferon signature, with upregulation of *STAT1*, *IRF1*, *IRF9*, and numerous interferon-stimulated genes, including *ISG15*, *MX1*, *IFI44L*, *GBP1*, *GBP2*, *GBP5*, and *TRIM22*. This signature is reminiscent of a CD4^+^ISG15^+^ naive population previously described in mice; however, the ISG15^+^ population was enriched in young animals, whereas the GREM2^+^ cluster accumulates with age, suggesting a distinct biological context [52]. The second most highly upregulated gene was *ETV7*, an interferon-stimulated transcription factor recently identified as a central node driving CD8^+^ T cell terminal exhaustion [53], though its role in CD4^+^ T cells remains unexplored. The cluster also expressed *TOP2A*, indicating active proliferation, along with T cell activation markers including *TNFRSF4* (OX40), CD69, the activation-induced transcription factor *BHLHE40* [54], and the inflammatory cytokine *OSM* [55]. The cluster’s most distinctive feature was pronounced expression of *GREM2*, a BMP antagonist not previously characterized in T cell biology; notably, *NOG*, another BMP antagonist, was downregulated. Collectively, this signature suggests a distinct population of interferon-experienced naive CD4^+^ T cells that accumulates with age while retaining surface markers of naive identity.

To complement our analysis, we ran RCL again on the Perez (discovery) dataset, this time reversing the roles of the age groups to identify cellular variation enriched in younger compared to aged individuals. This revealed a cluster of naive CD4^+^ T cells most strongly defined by expression of *SOX4*. The SOX4^+^ cluster was recovered in all four PBMC datasets and in lymphoid organs [56], and its abundance decreased with age in each of the four PBMC datasets and in the CellxGene Census compendium (Supplementary Figure

Together, these analyses reveal distinct age-associated subpopulations within phenotypically naive CD4^+^ T cells, including regulatory-enriched (CTLA4^+^), apoptosis-primed (CD70^+^), and interferon-experienced (GREM2^+^) transcriptional phenotypes that accumulate with age, and RTEs (SOX4^+^) that decline. Critically, none of the age-enriched clusters was detectable using a standard unsupervised cell embedding analysis [7] (Supplementary Figure

### CTLA4^+^ naive-phenotype T cells represent a distinct age-associated state

Among the age-associated naive-phenotype T-cell subpopulations identified in our analysis, we prioritized the CTLA4^+^ cluster for experimental analysis. CTLA4 is well established as a marker of Tregs and activated conventional T cells, where it limits T-cell activation by competing with CD28 for the co-stimulatory ligands CD80/CD86 and by reducing their availability on antigen-presenting cells, including through trans-endocytosis [41, 59]. Its expression is normally acquired upon activation and differentiation, making its appearance in cells that retain a naive phenotype difficult to reconcile.

To establish a murine model for experimental validation, we first investigated whether CTLA4^+^ naive-phenotype T cells were also present in mice by analyzing two published scRNA-seq datasets. The first comprised splenic T cells from 78 male C57BL/6 mice sampled at ten age points spanning 2 to 27 months (n=5–10 mice per age point) [57]. The second was derived from the Tabula Muris Senis atlas and included splenic T cells from young (3 months old; n=6) and aged (18–24 months old; n=6) mice [58]. Projecting naive T cells from both datasets onto the human-derived contrastive space (transferred to mouse via gene orthology; Methods) revealed CTLA4^+^ clusters in both CD4^+^ and CD8^+^ compartments, and both populations increased in frequency with age within their respective naive compartments (Figure 6a,b). The He et al. dataset contained enough cells to also distinguish sufficiently large effector and regulatory compartments, placing the CTLA4^+^ populations in context. As in human, the two CTLA44^+^ populations (CD4, CD8) expressed activation- and regulatory-associated genes at levels above other naive cells but well below the Treg, effector, and terminal-effector compartments of their lineage, and under gene signatures of these non-naive compartments they scored closer to naive than to those compartments (Supplementary Figures

**Figure 6:**
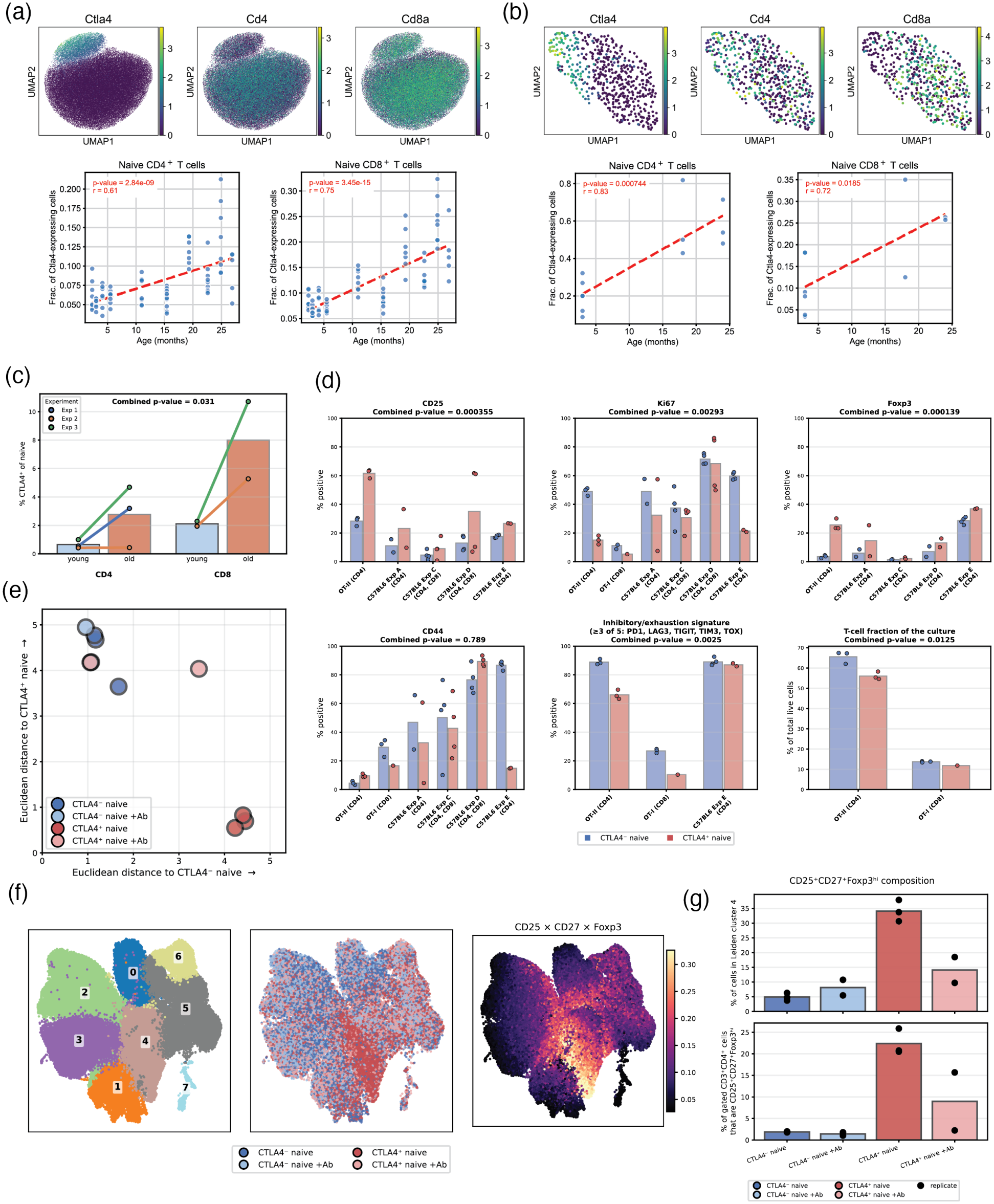
**CTLA4**^+^ **naive-phenotype T cells are present in mice, increase in frequency with age, and mount a reversible attenuated activation program.** (a and b) Naive splenic T cells in two independent mouse scRNA-seq datasets: the He et al. data [57] (a) and Tabula Muris Senis [58] (b). Top: UMAPs of the cells projected onto the human-derived contrastive space, colored by *Ctla4*, *Cd4*, and *Cd8a* expression. Bottom: fraction of Ctla4-expressing cells against age; each point is one mouse, and the p-values and dashed lines are based on linear regression. (c) CTLA4^+^ fraction in naive CD4^+^ and CD8^+^ T cells isolated from young (3–6 months) and aged (16–18 months) mice, measured by flow cytometry. Bars represent group means, and points represent individual samples, each pooled from multiple mice; lines connect the young and aged samples of one independent experiment (three with CD4^+^, two with CD8^+^). Combined p-value is based on a stratified sign-flip test. (d) Percentage of cells positive for the indicated markers, and the T-cell fraction of the culture (live T cells as a percentage of all live cells), after stimulation of sorted CTLA4*^−^* naive versus CTLA4^+^ naive-phenotype T cells in the OT-II (CD4^+^) and OT-I (CD8^+^) models and in four independent C57BL/6 experiments (A, C, D, E; CD4^+^ and CD8^+^ cells pooled, except Foxp3, which is evaluated in CD4^+^ cells only); markers not measured in a given model are omitted. Bars represent means, and points represent replicate cultures; combined p-values are based on a stratified permutation test. (e–g) CD3^+^CD4^+^ gated cells in the OT-II model: sorted CTLA4*^−^* and CTLA4^+^ naive-phenotype T cells stimulated with or without blocking antibodies against CTLA4, CD80 and CD86 (Ab). (e) Mean distance of each replicate to the CTLA4*^−^* and to the CTLA4^+^ replicates in standardized marker space. (f) CytoVI embedding of 70,366 cells from 10 cultures, corrected for culture-to-culture variation; UMAPs colored by Leiden cluster, group (cell numbers matched, plotting order randomized), and the co-expression (product) of CD25, CD27 and Foxp3. (g) Percentage of cells in the cluster enriched for CD25^+^CD27^+^Foxp3^hi^ cells (cluster 4 in (f); top), and of CD25^+^CD27^+^Foxp3^hi^ cells quantified directly from the markers (bottom). Bars represent group means, and points represent replicate cultures.

We next isolated naive CD4^+^ and CD8^+^ T cells from spleens of young (3–6 months) and aged (16–18 months) mice by magnetic-bead-based depletion of non-naive populations using biotinylated antibodies against lineage markers (including CD25, among others, to exclude regulatory T cells). Using flow cytometry on the remaining cells, we defined the CD4^+^ naive cells as CD4^+^CD62L^+^CD44^lo^ and the CD8^+^ compartment as CD8^+^CD62L^+^ (too few cells for reliable CD44 gating; Methods). Each of three independent experiments contributed one young and one aged CD4^+^ sample, and two of them also a CD8^+^ pair, each pooled from multiple (between 6 and 10) mice to increase cell counts. Within each naive compartment (CD4^+^ or CD8^+^), we quantified the CTLA4^+^ fraction by flow cytometry. Consistent with the transcriptomic findings, this fraction was generally low (between 1 and 8 percent), but higher in aged animals. To maximize statistical power, we analyzed the CD4^+^ and CD8^+^ compartments separately and combined their evidence in a stratified test (compartment as a stratum), confirming a significant age association (p = 0.031, stratified sign-flip test; Figure 6c). This age-associated difference persisted under more stringent CTLA4-positivity thresholds (Supplementary Figure

Next, we isolated conventional (CTLA4*^−^*) and CTLA4^+^ naive-phenotype CD4^+^ and CD8^+^ T cells and compared their responses to stimulation in three independent mouse models: OT-II (CD4^+^) and OT-I (CD8^+^) T-cell receptor (TCR)–transgenic mice and wild-type C57BL/6 mice (four experiments, denoted Exp A–D; two with CD4^+^ and two with both CD4^+^ and CD8^+^, cultured separately). OT-II and OT-I mice carry transgenic TCRs that render their CD4^+^ and CD8^+^ T cells, respectively, specific for a defined ovalbumin peptide, enabling antigen-specific stimulation by syngeneic APCs; unlike non-specific stimulation with anti-CD3/anti-CD28, this approach preserves the physiological interaction with APCs and therefore does not bypass CTLA4 mediated regulation through its ligands CD80 and CD86. C57BL/6 T cells were activated polyclonally with anti-CD3/anti-CD28. Consistent with the established inhibitory function of surface CTLA4, we expected CTLA4^+^ naive-phenotype cells to respond more weakly to activation than their CTLA4*^−^* counterparts. To test whether the response pattern was reproducible across independent models and to maximize statistical power, we quantified markers of the T-cell activation program by spectral flow cytometry, evaluating each experiment and lineage separately and combining the evidence across them.

Upon stimulation, CTLA4^+^ naive-phenotype T cells presented elevated expression of the early activation marker CD25 and of Foxp3 relative to CTLA4*^−^* naive cells, yet showed reduced proliferation (Ki67), and reduced co-expression of activation-associated inhibitory receptors and regulatory markers (PD1, LAG3, TIGIT, TIM3, and TOX; p*<*0.003 for all tests, stratified permutation test), whereas CD44 did not differ between the groups (p = 0.79) (Figure 6d). The CD25 and Ki67 differences were the most robust, holding whether quantified as percent-positive, mean, or median intensity and across lineage-gating stringencies (Supplementary Figure

An additional, marker-independent measure is consistent with the decrease in Ki67 and the activation-associated regulatory program (elevated CD25 and Foxp3). Antigen-specific stimulation in the OT-II and OT-I models requires antigen-presenting cells (APCs), so unlike the anti-CD3/anti-CD28 stimulated C57BL/6 cultures, which contained sorted T cells only, these cultures also contained irradiated APCs and other splenocytes. Since irradiation prevents these non-T cells from dividing, the T-cell fraction of the culture rises only as T cells divide, and we therefore used it as a proxy for cumulative proliferation over the assay, complementing Ki67, which reports only recent cycling. By this measure, CTLA4^+^ cells expanded less in both models (combined p = 0.0125, stratified permutation test; Figure 6d), and this difference held across a wide range of lineage-gate stringencies (Supplementary Figure

Given that CTLA4 was the defining feature of these cells, we asked whether blocking the CTLA4–CD80/CD86 axis during activation would relieve their attenuated response to antigens. To test this, we used the same spectral flow cytometry panel to study the effects of anti-CTLA4 together with anti-CD80 and anti-CD86 blocking antibodies on CTLA4^+^ and CTLA4*^−^* naive CD4^+^ cultures from the OT-II model (Figure 6e). To quantify the pertaining effects, we computed two scores for each sample: the first quantified its similarity to CTLA4*^−^* naive cells cultured without blocking antibodies (hereafter, unblocked), in terms of the same markers used above (Ki67, CD25, CD44, Foxp3, and the inhibitory/exhaustion co-expression signature). The second score quantified the similarity to unblocked CTLA4^+^ naive-phenotype cells.

We observed that CTLA4 and CD80/CD86 blockade shifted the CTLA4^+^ cultures toward the CTLA4*^−^* profile and away from that of the unblocked CTLA4^+^ cultures (p = 0.10, exact permutation test; the minimum attainable value with three unblocked and two blockade-treated CTLA4^+^ replicates). These results were consistent across similarity metrics, expression-quantification metrics, and gating stringencies (Supplementary Figures

Finally, we asked whether this shift reflects discrete subpopulations in the cell culture rather than a graded change across all cells. We embedded the CD4 T cells (CD3^+^CD4^+^) from all OT-II stimulated cultures using CytoVI [60] and clustered them (Figure 6f). One of the resulting clusters was dominated by the unblocked CTLA4^+^ naive-phenotype group and captured CD25^+^CD27^+^Foxp3^hi^ cells. It accounted for roughly a third of the unblocked CTLA4^+^ naive-phenotype cultures (34%) against 5% of the CTLA4*^−^* naive cultures; under blockade it accounted for 14% of the CTLA4^+^ cultures, closer to the CTLA4*^−^* groups than to their unblocked counterparts (Figure 6g, top). Quantifying the CD25^+^CD27^+^Foxp3^hi^ population directly from the flow cytometry markers, without clustering, reproduced this ordering: about 22% of the unblocked CTLA4^+^ cultures against 2% of the CTLA4*^−^* cultures, and 9% under blockade (Figure 6g, bottom). This CD25^+^CD27^+^Foxp3^hi^ enrichment was robust to the gate definition (Supplementary Figure

The emergence of the CD25^+^CD27^+^Foxp3^hi^ cluster suggests that activation of CTLA4^+^ naive-phenotype cells leads to the development of a regulatory phenotype. These cells also account for part of the elevated CD25 expression of CTLA4^+^ cultures: removing them reduced the CD25 enrichment in the CTLA4^+^ arm by about a third on average (Supplementary Figure

Together, these results identify a population that retains a naive surface phenotype while displaying an activated, regulatory-associated transcriptional program, and that increases in frequency with age across the CD4^+^ and CD8^+^ compartments. Functionally, our results suggest that surface CTLA4 restrains these cells, attenuating the activation program they mount in response to antigen and favoring the emergence of regulatory-like cells. Blocking the CTLA4–CD80/CD86 axis largely restored their activation program and reduced that subpopulation. Their enrichment within the aging naive compartment, together with the reversibility of this attenuated response, is consistent with the possibility that they represent a reversible contributor to the age-associated decline in naive T-cell responsiveness [34, 35].

## Discussion

Inter-individual variation that is unrelated to the condition under study is a recognized obstacle in single-cell analysis and more broadly in genomics. Methodological attention has focused largely on addressing potential confounding effects using methods that adjust for known batches and covariates [6–8, 19, 26, 61] and methods that infer latent confounding factors from the data [9, 10, 62, 63]. Different methods will prove effective in different settings. Virtually all, however, share one underlying strategy: define or model the unwanted variation, then remove its influence, either explicitly as covariates in a statistical model, implicitly through a generative model, or by transforming the data to eliminate the estimated variation. This strategy has several intrinsic limits.

The number of hidden confounding factors to model is unknown, and when the goal is de novo discovery, there is no way to tell whether a given choice has sufficiently removed confounding effects. More fundamentally, a confounder is by definition correlated with the condition of interest, so a factor estimated to capture it will itself be correlated with the condition. Adjustment then attributes at least part of the variation shared by the estimated factor and the condition to the factor, leaving only the signal that survives holding it fixed; genuine condition effects are thereby attenuated or even lost [64, 65]. Furthermore, methods for inferring latent confounding factors most often impose a global (i.e., genome-wide), low-dimensional structure on the hidden variation, which may not match confounding that acts heterogeneously across genes and programs.

Larger datasets do not solve these problems. Incidental imbalances attenuate as sample size grows, but systematic confounding may not; in fact, our differential expression benchmarks show that several methods exhibit worse empirical FDR control at larger data sizes (e.g., *n* = 50 in Figure 2a versus *n* = 20 in Supplementary Figure

Here, robustness asks a different question: not what remains once a putative confounder is held fixed, but which effects persist as the confounder-condition imbalance varies across subsamples. Since their shared variation is never removed in this approach, an effect correlated with confounders present in the data retains its full magnitude, rather than only in the residual form that adjustment leaves behind. The requirement is instead that the effect be detectable regardless of how cases and controls are imbalanced.

The specific solution is task-dependent: the calibrated quantile procedure that yields a robust differential test is not the min–max objective that yields a robust contrastive representation. We nonetheless expect the subsampling principles described here, and in several cases the present implementations, to transfer broadly to various tasks in single-cell analysis, such as gene-program and module discovery, cell-cell communication inference, trajectory analysis, and single-cell eQTL mapping, all of which are susceptible to the same inter-individual confounding. Although we worked exclusively with scRNA-seq, nothing in the framework is transcriptome-specific, and we expect it to extend to other single-cell modalities.

Our differential analyses instantiate the subsampling principle by applying a standard statistical test across many small subsamples, with the feature-level summary derived from a data-calibrated quantile of the resulting p-values. We used the *t*-test for DE and the chi-squared test for DC — tests known to yield inflated empirical FDR in single-cell data [17, 18], so their calibration and competitive performance within our framework can be credited to robustness rather than to the tests themselves. Across two analysis tasks, four PBMC cohorts, and five conditions, robustness contributed more to replicability than model sophistication, and it warrants treatment as a primary design criterion in the analysis of heterogeneous conditions.

Our benchmark covered the methods in widest use, which is the relevant comparison for our claim — not that these tests are necessarily best, but that making a simple test robust under our framework substantially improves on standard practice. Other tests may do better, in particular once made robust in the same way. While any test returning a p-value can be substituted in this framework, a key consideration should guide that choice. Since each subsample contains only a few individuals per condition group, the test must extract signal from very little sample-level data. Cell-space tests retain sensitivity in this regime, as each individual contributes many cells, whereas pseudo-bulk tests collapse each individual to a single profile. Cells from the same individual are not independent, but this does not compromise validity here, as the per-subsample p-values do not serve as tests but rather as input for calibrating gene-level testing. Sensitivity also serves that calibration: detecting weak confounding is what permits sufficiently high quantiles to be estimated, and hence adequate protection against confounding.

The same pattern holds for contrastive representation learning. As with the differential tests, our aim was to demonstrate the value of prioritizing robustness using a simple model: RCL learns a linear projection, wrapped in a min–max objective over subsamples. Here too, robustness contributed more to replicability than model expressiveness — in particular, this linear model outperformed a deep generative model applied to the same data. As before, our goal was neither to benchmark comprehensively nor to arrive at the best possible contrastive algorithm: other models could in principle be adapted to the same min–max principle, and the current RCL objective could be extended to learn nonlinear representations, both of which are natural directions for future work.

Our approach has several limitations. Intuitively, it appears to rely on some data subsamples being entirely unconfounded, a requirement that may not hold in practice. In fact, the requirement is weaker: it suffices that there exist subsamples in which the true signal dominates the confounding effects — though this condition cannot be verified directly. It is least suited to datasets in which individual samples contribute few cells, since many subsamples will then carry too little information and the procedure will be underpowered. We addressed confounding at the level of individuals; however, confounding can also act at the level of cells, through variation in capture efficiency, ambient RNA, or cell-state composition within an annotated type. Empirically, our results were robust without explicit treatment of such effects, but adapting the present formulation to explicitly address known or hidden cell-level confounding may improve performance further. We considered binary conditions only; categorical and continuous phenotypes will require adaptation of both the subsampling scheme and the calibration. The framework is also more computationally demanding than standard analysis, since the differential procedures evaluate many subsamples under multiple permutations and RCL optimizes a worst-case objective rather than a single contrast; faster optimization and approximate calibration would broaden its applicability. Finally, in a setting with negligible confounding, robust analysis would be expected to underperform standard analysis, being conservative by design—though this is arguably not the typical regime for observational single-cell studies.

Applying RCL to naive CD4^+^ T cells revealed eleven reproducible age-associated subpopulations, each below 5% of the compartment at median. This is consistent with converging evidence that naive T cells, long regarded as homogeneous and quiescent, are heterogeneous in phenotype, function, and differentiation state [66, 67]. Of these, the SOX4^+^ cluster provided the clearest correspondence to a previously reported age-associated naive subpopulation, recapitulating the recent-thymic-emigrant signature described by Bohacova et al. [68]. The remaining populations may also overlap, at least in part, with states described by other approaches. In particular, cells combining a naive phenotype with non-naive features have been reported before, including memory CD8^+^ T cells that retain naive markers and accumulate with age [69] and stem-like memory T cells [70]. Outside the memory axis, CD45RA^+^FOXP3^lo^ resting Tregs [71] and Th1-poised naive CD4^+^ subsets [40] carry regulatory and helper-lineage programs, respectively, while retaining a naive phenotype.

We pursued experimental validation and initial characterization of the CTLA4^+^ population, but the remaining clusters raise questions of their own. The CD70^+^ and GREM2^+^ clusters, for example, suggest different underlying processes: the former, with pro-apoptotic and MHC class II programs and no detectable counterpart in lymphoid organs, may represent a short-lived state restricted to peripheral blood and arising from inflammatory exposure; the latter, defined by a type I interferon program and by *GREM2*, a BMP antagonist with no described role in peripheral T cells, may reflect ongoing interferon signaling in the aging periphery, and may correspond to the interferon-responsive naive subset recently described in mouse and human [67].

The replication of the identified clusters guards against cohort-specific biases, but not against reproducible technical artifacts. For instance, ambient RNA content in a sample is not random but biased by the abundance and fragility of the cell populations present, which are largely consistent across studies of the same tissue. This contamination can therefore generate clusters that reproduce across datasets, and if the abundance or viability of the populations contributing most to ambient content shifts with age, these clusters will also track age reproducibly without corresponding to a discrete cell state. Experimental validation will be required to establish the relevance of the identified clusters to naive T cells in aging. That said, our validation of the unexpected CTLA4^+^ naive-phenotype population indicates that at least some of these clusters reflect genuine, previously unrecognized biology.

The CTLA4^+^ population expresses Treg-associated genes at higher levels than other (CTLA4*^−^*) naive cells, but at levels well below those of Tregs, and retains the naive program transcriptionally and in surface phenotype. Their frequency increases with age in the CD4^+^ and CD8^+^ compartments, and their activation response to stimulation is attenuated. Together, these features are consistent with cells that have received chronic, low-grade activating input without completing differentiation, whether through tonic TCR engagement, homeostatic proliferation, or the inflammatory milieu of the aging immune system.

In the CD4^+^ OT-II cultures, blockade of CTLA4 together with CD80 and CD86 during stimulation at least partly relieved the attenuated activation, shifting these cells toward the response profile of conventional CTLA4*^−^* naive cells. It also reduced the CD25^+^CD27^+^Foxp3^hi^ subpopulation that likely emerges preferentially from CTLA4^+^ naive-phenotype CD4^+^ cells; the same blockade left CTLA4*^−^* cultures unchanged. The attenuated program and this regulatory-like output therefore appear linked, marking CTLA4^+^ naive-phenotype CD4^+^ T cells as a putative reservoir from which regulatory-like cells can develop on stimulation. The attenuated profile itself was not confined to antigen-specific stimulation: it also appeared under plate-bound anti-CD3/anti-CD28 without APCs, where CD28 is engaged directly by antibody, so CTLA4 cannot withhold costimulation by competing for CD80 and CD86. This therefore raises the possibility of an additional mechanism by which the activation of these cells is attenuated, which merits additional studies.

These findings have potential implications for CTLA4-directed immunotherapy. Surface CTLA4 is constitutive on Tregs, whereas on other T cells it is induced by activation [72], with expression persisting on exhausted T cells [73] and, to a lesser extent, on memory CD4^+^ T cells [74]. The CTLA4^+^ naive-phenotype population described here indicates that the surface CTLA4^+^ compartment is broader than assumed. Indeed, in each of the four PBMC cohorts we analyzed, the median per-sample ratio of CTLA4^+^ naive-phenotype CD4^+^ T cells to Tregs exceeded one (1.2 to 8.0). These ratios suggest that CTLA4^+^ naive-phenotype T cells are not a negligible fraction of the circulating surface-CTLA4^+^ compartment and should be taken into consideration, especially for older individuals.

In summary, we show that in the analysis of heterogeneous conditions, robustness across random subsamples of the data is a more reliable route to replicable findings than refined distributional assumptions and model expressiveness. Instantiated in differential expression, differential composition, and contrastive representation learning, this principle improved cross-cohort replicability using simple models and revealed replicating age-associated subpopulations of naive T cells that had escaped standard analysis. The same approach can now be directed at other cell types, tissues, conditions, and applications, where treating robustness as a design criterion rather than a post hoc check may surface comparable structure wherever single-cell findings have failed to replicate.

## Methods

### Robust single-cell analysis using data subsampling

#### Robust differential analysis

We perform robust DE and DC analysis by evaluating multiple randomly drawn subsamples of the data. Given a dataset with a binary condition of interest (e.g., case/control status), we generate *u* random data subsamples, each consisting of a small, fixed number of samples (e.g., two or three) per condition group. For a feature *j* under test, representing a gene in DE analysis or a cell type in DC analysis, we employ standard statistical DE/DC testing to calculate a p-value based on each subsample. This results in a set of p-values *p_j_*_1_*, …, p_ju_*.

To determine whether feature *j* is differentially variable with the condition, we first define a feature-specific parameter *q_j_ ∈* [0, 1], representing the fraction of subsamples expected to be confounded. Thus, even under the null hypothesis, which states that feature *j* is not differentially variable in the studied population, we expect a fraction *q_j_* of the subsamples to yield deflated p-values due to confounding effects. Consequently, under the null, a fraction of 1 *− q_j_* of the p-values *p_j_*_1_*, …, p_ju_* are expected to be derived from unconfounded subsamples and thus follow a Uniform(0, 1) distribution.

We define the *q_j_*-th quantile of *p_j_*_1_*, …, p_ju_* as our robust statistic for assessing differential variation. We aim to set *q_j_* low enough to maintain sensitivity while ensuring it is high enough to prevent an inflated Type I error rate. In particular, we choose *q_j_* to be sufficiently large, such that a fraction of 1 *− q_j_* of the subsamples corresponding to the highest p-values are unconfounded with high probability. Thus, for a properly selected value of *q_j_*, at least a fraction 1 *− q_j_* of the largest p-values are expected to follow Uniform(0, 1). This enables us to derive a parametric distribution that bounds the distribution of our robust statistic, thereby allowing us to compute a final feature-level p-value *p_j_* while bounding the Type I error rate at the desired level.

Since *q_j_* is unknown, we estimate it from the data using a non-parametric procedure. We expect the fraction of data subsamples affected by incidental confounders to be invariant to random permutations of the condition labels (see Subsections

With larger cohorts, even as we use larger subsample sizes, the probability that some randomly drawn subsamples are approximately balanced with respect to confounders increases, although achieving this may require drawing more subsamples. Our general strategy is therefore to increase both the subsample size and the number of subsamples as the total sample size increases, aiming to improve statistical power while maintaining robustness. See Supplementary Methods for full derivations, implementation details, hyperparameter choices, and a discussion of why the procedure empirically bounds the Type I error rate without explicitly modeling systematic confounders.

#### Robust contrastive learning

We learn robust contrastive representations by identifying contrastive variation that is consistent across subsamples of the data. Given a case/control status for each sample in the data, we define a feature or combination of features in the data as contrastive if its variance is higher among cells from cases than among cells from controls.

Let *X_i_ ∈* ℝ*^s_i_×m^* be a normalized cell-by-gene gene expression count matrix collected from sample *i ∈ {*1*, …, n}*. In a typical application, the matrices *{X_i_}* include only cells from one cell population of interest (e.g., cells of a particular type). We further denote (*S*^(0)^*, S*^(1)^) as a pair of small, fixed-size subsets of control and case samples, respectively, representing a subsample of the data.

We seek a representation of the cells where, across all data subsamples, the lowest observed variance ratio between cases and controls is maximized. To achieve this, we learn a unit vector *v* that projects the cells in *X_i_* into a robust contrastive latent space via the linear transformation *X_i_v*. For a mean-centered matrix *X_i_*, the term *v^T^ X_i_^T^ X_i_v* corresponds to the variance of the cells of sample *i* in the representation space. Therefore, we optimize the following objective:

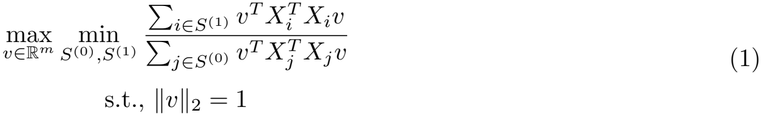

The maximization with respect to *v* is designed to find the most contrastive variation, while the minimization with respect to *S*^(0)^ and *S*^(1)^ is designed to ensure robustness across data subsamples. This formulation falls into a well-studied class of min-max (or max-min) problems that are often used to induce robustness to out-of-sample distribution [75–78]. Learning multiple contrastive projection vectors is possible by constraining each new projection to be orthogonal to previously computed projections.

The minimization over discrete sample subsets in Eq. (1) is computationally hard. In practice, we relax the problem by replacing subsets with sample-weighted combinations, yielding a smooth objective that we optimize using a projected gradient ascent–descent method. Importantly, this relaxation is not merely heuristic: we prove that it is tight, in the sense that the relaxed and original problems have the same solutions. Full derivations, the proof, and optimization details are provided in the Supplementary Methods.

### Benchmark datasets and cell-type annotation

We analyzed four large PBMC single-cell RNA-seq datasets: Yazar et al. [16]; Stephenson et al. [14] and Ren et al. [15] (COVID-19); and Perez et al.[27] (SLE). When cells were collected from an individual at multiple time points, we retained a single time point per individual. This yielded 1,248,980 cells from 962 individuals in Yazar et al.; 437,437 cells (22 controls, 43 mild/moderate cases, 12 severe cases) in Stephenson et al.; 456,953 cells (20 controls, 31 mild/moderate cases, 11 severe cases) in Ren et al.; and 1,243,188 cells (99 controls, 160 cases) in Perez et al. Raw UMI counts were normalized by library size (per-cell totals scaled to 10,000) and log1p transformed. For consistency across datasets, we performed automated cell-type annotation with CellTypist [79] (model Healthy_COVID19_PBMC, v2).

### Benchmarking differential expression analysis

#### Robust *t*-test

We applied our robust differential analysis with per-subsample p-values computed using a two-sample *t*-test on cell-level expression across conditions. The choice of per-subsample *subset size* and the number of subsamples controls both the sensitivity and the robustness of the test and depends on the sample size; for more details on the choice of statistical test and hyperparameters, see Subsection

#### Baseline and competing differential expression methods

We benchmarked the robust *t*-test against two simple baselines — a standard two-sample *t*-test and the Wilcoxon rank-sum test — and three pseudo-bulk methods: DESeq2, edgeR, and limma. We implemented DESeq2 using the DESeq2 R package (version 1.38.0), limma using the limma R package (version 3.54.0) with trend=TRUE, and edgeR using the edgeR R package (version 3.40.0). For edgeR, we evaluated both the likelihood-ratio test (LRT) mode (glmLRT) and the quasi-likelihood F-test (QLF) mode (glmQLFTest) due to significant observed differences in FDR control. We adjusted for known covariates, including age, sex, disease state, and processing batch, in all pseudo-bulk analyses, except when a covariate served as the phenotype under evaluation. Ancestry and ethnicity were included as additional covariates only in the Perez et al. dataset, where these variables were available.

#### Data processing

All DE tests were conducted at the cell-type level using the CellTypist labels. For each tested cell type, we removed genes expressed in *<* 5% of cells or detected in *<* 5% of individuals. For cell-type-marker analyses, we used the 8,000 most variable genes to accommodate the large number of DEGs. Since the SLE analysis was repeated across multiple random splits of the entire Perez et al. cohort, we limited the analysis to the 3,000 most variable genes for computational efficiency. In all other analyses, we used the 5,000 most variable genes. Individuals were included for a given analysis only if they contributed *≥* 100 cells of the cell type under test; the sole exception was the construction of gold-standard DEGs and non-DEGs in the Yazar et al. cohort, where we used a *≥* 50-cell threshold, given the large number of individuals and the relatively small number of cells per individual (1,273 total cells on average).

#### Defining gold-standard DEGs and non-DEGs

Gold-standard DEGs and non-DEGs for age, sex, and cell-type identity were derived from the Yazar et al. cohort by consensus across all benchmarked methods except edgeR, which we excluded due to empirically unstable FDR control. For each evaluated gene, we computed the minimum p-value across the included methods. Gold-standard non-DEGs were defined as the 500 genes with the largest across-method minimum p-values. Gold-standard DEGs were defined as the intersection of genes called FDR significant (*q ≤* 0.10; Benjamini–Hochberg) by all included methods. To provide a realistic genome-wide background for procedures that borrow information across genes—either to estimate null distributions (our robust differential analysis) or to stabilize per-gene models (DESeq2, edgeR, limma)—we added 2,000 genes sampled at random that did not belong to either gold-standard set; these background genes were excluded from all performance evaluations.

#### Evaluation metrics

Performance was assessed against the gold-standard labels using: (i) ROC AUC; (ii) Pearson correlation between estimated and gold-standard effect sizes (computed among gold-standard DEGs only); (iii) sign consistency, defined among gold-standard DEGs as the proportion for which the estimated effect direction matched the gold-standard direction; (iv) the number of DEGs identified; and (v) the empirical FDR, reported only when a gold standard was available. In analyses without a gold standard and involving multiple discovery/validation splits of the same dataset, we additionally reported the Matthews correlation coefficient (MCC) [80].

#### Calling DEGs associated with age, sex, and cell-type identity

Using the CellTypist labels, we defined the CD4 compartment as the collection of naive CD4^+^ T, central memory CD4^+^ T, and IL22-producing CD4^+^ T cells; we defined the CD8 compartment as the collection of naive CD8^+^ T, effector memory CD8^+^, and terminal effector CD8^+^ T cells. DEGs and non-DEGs were called within each compartment, and evaluation metrics were calculated after pooling results across CD4 and CD8. For the higher-resolution analyses, we used the five most abundant annotations in Yazar et al.: naive CD8^+^, naive CD4^+^, terminal effector CD8^+^, naive B, and CD16-high NK cells.

To study sample-size effects, we constructed random batches of *n* = 20 and *n* = 50 individuals by downsampling the Perez et al., Stephenson et al., and Ren et al. cohorts with balanced conditions (e.g., half *≤* 40 years and half *≥* 60 years for age analyses). For cell-type-marker analyses, we used *n/*2 individuals per batch and split each individual into two pseudo-samples — cells of the tested cell type versus all remaining cell types — yielding *n* pseudo-samples per batch. High-resolution analyses were evaluated at *n* = 20 only to satisfy the *≥* 100 cells-per-sample inclusion criterion.

#### Cross-partition consistency analysis (Yazar et al. cohort)

To evaluate the consistency of DEG detection across partitions of the Yazar et al. dataset, we divided it into four disjoint, condition-balanced partitions and analyzed each partition independently (top 5,000 highly variable genes; individuals with *≥* 100 cells of the tested cell type). For every ordered pair of partitions, one served as discovery and the other as validation: DEGs were defined as the genes called FDR-significant in the discovery partition, and non-DEGs as the 75% least-significant genes in that partition (by largest p-value, excluding DEGs). We used a relatively lenient FDR threshold (0.1) to obtain a larger DEG set, and thus more signal for the evaluation.

#### Cross-dataset COVID-19 analyses

In the Stephenson et al. and Ren et al. COVID-19 PBMC datasets, we analyzed seven cell types that met the inclusion criteria in both datasets: naive B, CD14^+^ monocytes, central memory CD4^+^, naive CD4^+^, naive CD8^+^, CD16-high NK, and NK T cells. Inclusion required, within each dataset and cell type, at least 10 cases and 10 controls, and each included individual contributed *≥* 100 cells of that type. The same set of cell types was used for both mild/moderate and severe COVID-19 analyses. For COVID-19 severity in Ren, we used author-annotated categories (healthy, mild/moderate, severe/critical). In Stephenson, we pooled mild and moderate into “mild/moderate,” and grouped severe and critical as “severe.”

#### SLE analyses (Perez et al. cohort)

We repeatedly partitioned the Perez et al. dataset into disjoint discovery/validation splits. For each CellTypist-defined cell type, inclusion required at least 50 SLE cases and 50 controls, and each included individual contributed *≥* 100 cells of that type. The analyzed cell types included naive CD4^+^, CD14^+^ monocytes, naive B, CD83^+^CD14^+^ monocytes, terminal effector CD8^+^, CD16-high NK, naive CD8^+^, CD16^+^ monocytes, and MAIT cells.

### Benchmarking differential composition analysis

#### Robust chi-squared test

We applied our robust differential analysis with per-subsample p-values computed using Pearson’s chi-squared test of independence on cell-type counts across conditions. Unlike the *t*-test we used for DE, which operates at the cell level, the chi-squared test operates on sample-level counts and is therefore less sensitive at very small sample sizes. Accordingly, we adjusted the robust differential analysis framework to improve sensitivity for DC analysis. First, we used larger per-subsample subset sizes than in DE: a subset size of 3 (3 cases and 3 controls) for small data (*n ≤* 20) and 5 for larger data. Second, since DC involves far fewer hypotheses (cell types) than DE (genes), we also increased the number of subsamples (2,500) to improve sensitivity by stabilizing the null distribution of *p*-values (Supplementary Methods). Third, rather than combining Beta- and Binomial-based p-value calibration as in DE, we applied only Beta-based calibration, as combining both was empirically overly stringent for quantile estimation (Supplementary Methods). We used 20 permutations of the condition labels in all analyses, except for the age analysis in the Ren et al. dataset, where we used 200 permutations to accommodate the severe imbalance in COVID-19 status between age groups; the larger permutation set yielded a more reliable null distribution that better reflected the observed confounding.

#### Baseline and competing differential composition methods

We benchmarked the robust chi-squared test against two simple baselines, a standard chi-squared test and linear regression, using cell counts and log1p-transformed cell proportions, respectively, along with five other widely-used alternatives: robust linear regression, negative binomial regression, scCODA [28], sccomp [29], and propeller [30]. We implemented scCODA using the scCODA Python package (version 0.1.8) with automatic reference selection, sccomp using the sccomp R package (version 1.4.0), and propeller using the speckle R package (version 1.0.0). We separated propeller into arcsin-based transformations and logit-based transformations due to a noticeable difference in their performance. For negative binomial regression, linear regression, and robust linear regression, we used the GLM, OLS, and RLM functions from the statsmodels package. The negative binomial model was configured with dispersion parameter *α* = 1 and per-sample library size (total cell counts) as an offset.

#### Data processing and defining gold-standard differential composition

All DC tests used CellTypist-derived labels. We considered only abundant cell types with frequency *≥* 1% in each PBMC dataset included in a given analysis, yielding 15 CellTypist-defined cell types for the COVID-19 analysis, 13 for SLE, and 11 for age. We did not benchmark methods for sex-associated DC due to the limited number of cell-type composition changes identified in both the PBMC datasets we analyzed and the published literature. To ensure reliable per-individual composition estimates, we included only samples with at least 750 total cells.

To construct gold-standard lists of cell types differentially abundant with age and COVID-19, we further restricted to cell types showing consistent evidence across at least two independent studies in the literature (excluding the datasets used for benchmarking), with no studies we identified reporting significant opposite-direction changes. The gold standard list for age included eight cell types: effector memory CD8+ T cells, CD14+ monocytes, naive CD4+ T cells, naive CD8+ T cells, terminal effector CD8+ T cells, CD16-high NK, CD16+ monocytes, and central memory CD4+ T cells (Supplementary Table

For SLE, where robust literature support was more limited, we retained all cell types with frequency *≥* 1%, resulting in 13 cell types: the eight cell types from the age analysis plus switched memory B cells, IL22-producing CD4+ T cells, MAIT cells, CD83+CD14+ monocytes, and naive B cells. To construct a gold standard for the SLE analysis, for each method, we used a plurality-vote procedure across the other methods on a held-out split (i.e., all samples not used in the data batch under evaluation). For a given data batch and a given method, we collected results from running all other methods on the held-out split. We assigned a ground-truth label based on the category — significantly over-represented, significantly under-represented, or non-significant — that occurred most frequently across the methods.

#### Evaluation metrics

Sensitivity was defined as the true-positive rate against the gold standard, where a true positive required a DC call in the correct direction (increase or decrease in composition). Empirical FDR was defined as the false-positive proportion among the cell types called. For the age and COVID-19 analyses — where only literature-curated cell types were evaluated to avoid penalizing previously undetected small effects — a false positive was defined as a DC call in the incorrect direction. In the SLE analysis, false positives also included any non–gold-standard cell type called DC. As a secondary evaluation for SLE — where a literature gold standard was unavailable — we approximated FDR using the inconsistency rate of each method across data batches, computed as the proportion of discordant findings among all statistically significant results (discordance defined by disagreement in DC status or effect direction). To evaluate sensitivity across sample sizes, we normalized each method’s number of discoveries by the maximum number of discoveries achieved by any method at that sample size. For each metric, we report the mean across data batches, with binomial confidence intervals to quantify uncertainty.

#### Calling DC with age, COVID-19, and SLE

To study sample-size effects, we generated random data batches of size *n ∈ {*10, 20, 40, 60*}* by downsampling the Yazar, Perez, Stephenson, and Ren datasets with balanced condition groups (e.g., half *≤* 40 years and half *≥* 60 years for age analyses). For each *n*, we evaluated random batches: for age, 62 per dataset (four datasets); for COVID-19, 125 per dataset (Stephenson and Ren); and for SLE, 250 from Perez. In the age analysis, all models except the standard and robust chi-squared included disease status and sex as covariates. In the COVID-19 and SLE analyses, all models except the standard and robust chi-squared included age and sex as covariates.

### Benchmarking contrastive learning models

#### Robust contrastive learning

We implemented RCL following Eq. (1), setting the subset size to 1 (i.e., one case and one control) — the appropriate choice given the small number of samples available for training in these analyses, which required only a minimum of five individuals per condition group (see below) — and computing the top two RCL components. Unlike the robust differential analyses, we did not explicitly draw random subsamples; instead, we optimized the objective with respect to the worst-case (i.e., least signal) combination of subsets. See Supplementary Methods for details.

#### Competing contrastive learning methods

We benchmarked RCL against cPCA [22] and cVI [23]. For cPCA, we used the Python package contrastive (v1.2.0), set the contrastive hyperparameter (alpha) to the first nonzero value chosen by the authors’ affinity-matrix spectral-clustering approach for hyperparameter selection, and retained the top two contrastive PCs. For cVI, we used contrastive-vi (v0.2.0) and set the salient (contrastive) latent dimensionality to two (n_salient_latent=2) to match the number of components evaluated for RCL and cPCA.

#### Data processing

Cell-type–specific models were trained using CellTypist labels. For COVID-19, we considered cell types with at least five cases and five controls, each contributing at least 300 cells in both the Stephenson and Ren datasets, yielding six cell populations: naive CD8+, terminal effector CD8+, naive CD4+, central memory CD4+, CD16-high NK, and NK T cells. For SLE, we required at least five cases and five controls with at least 300 cells in both the European and non-European strata, yielding five populations: naive CD8+, CD16-high NK, naive B, CD14+ monocytes, and naive CD4+ cells. Each model was trained on the 1,000 most variable genes within cases, selected for each cell type separately.

For COVID-19 severity in Ren, we used author-annotated categories (healthy, mild/moderate, severe/critical). In Stephenson, we pooled asymptomatic, mild, and moderate into “mild/moderate,” and grouped severe and critical as “severe.” For SLE in Perez, we stratified cases by SLEDAI, defining active disease as SLEDAI *≥* 5; controls were assigned SLEDAI = 0.

#### Evaluation metrics

For each individual, we computed individual-level variance as the variance of the individual’s cell embeddings along each of the two contrastive axes (components) and summed the two variances to obtain a total variance. Case–control differences were tested by comparing total variance between groups using the Wilcoxon rank-sum test. Patient stratification was assessed by linear regression of individual-level variance on ordinal severity/activity categories, coded as 0, 1, 2 (COVID-19: control, mild/moderate, severe; SLE: control, inactive, active), to accommodate the modest sample sizes.

### Identifying age-associated subpopulations in naive CD4 T cells

#### scRNA-seq datasets of PBMCs

We used the same four PBMC datasets, preprocessing, and CellTypist annotations described above. The Perez et al. [27] dataset served as the discovery cohort, and the Yazar et al.[16], Stephenson et al.[14], and Ren et al.[15] datasets served as independent replication cohorts. Age groups were defined as young (*≤* 40 years) and aged (*≥* 60 years). Model fitting and comparisons between age groups used only individuals in these two groups, whereas associations between abundance and age were evaluated over the full age range available in each dataset. All other discovery-cohort analyses likewise used the cells of these two age groups, and only the naive CD4^+^ cells of individuals passing the cell-count filter below; the replication cohorts were used in full.

Both healthy and SLE individuals in the Perez et al. dataset were included in discovery in order to increase sample size. Individuals were included in model fitting and in cluster-abundance analyses only if they contributed at least 300 naive CD4^+^ T cells; this filter was not imposed when computing individual-level variance, since it would have left too few samples in the Stephenson et al. and Ren et al. datasets. Throughout, T-cell compartments are the CellTypist labels: within the CD4^+^ lineage, naive (CD4.Naive), central memory (CD4.CM), effector (CD4.EM and CD4.Prolif) and regulatory (Treg) cells; within the CD8^+^ lineage, naive (CD8.Naive), effector (CD8.EM and CD8.Prolif) and TEMRA (CD8.TE) cells.

#### CITE-seq of lymphoid organs

We used the multimodal (CITE-seq) atlas of human immune cells from Wells et al. [56], which provides matched gene expression and surface protein measurements across multiple tissues from adult donors. Here we used the MMoCHi [81] annotations provided with the data rather than CellTypist, because MMoCHi assigns cell types using the coupled surface protein measurements in addition to gene expression and its annotations are therefore expected to be more accurate; consistency with the annotation used for the PBMC cohorts mattered less in this case, since this dataset was not part of the benchmarking analyses.

Cells annotated as naive CD4^+^ T cells were projected onto the discovery contrastive space and assigned to the discovery clusters exactly as for the PBMC replication cohorts, in a process described below. To ask whether these subpopulations are present outside peripheral blood, we restricted this analysis to bone marrow, spleen, and the inguinal, thoracic, and mesenteric lymph nodes. The surface-phenotype comparison does not bear on tissue of origin, and blood was therefore retained for it: we compared the CTLA4^+^ and GREM2^+^ clusters with every other CD4^+^ T cell subset annotated in the data (naive, central memory, effector memory, terminally differentiated effector memory, tissue-resident memory, and regulatory T cells) across these tissues and blood, using the surface protein measurements of CD45RA and CD62L, CD95 and CD122, CD69 and CD25, KLRG1 and CD127, and CD28 and CD27. The CD70^+^ cluster was not evaluated here, as only a single cell was assigned to it across the tissues examined, compared with 2,356 cells for the CTLA4^+^ cluster and 32 for the GREM2^+^ cluster. The same comparison was made for the CTLA4^+^ cluster within naive CD8^+^ T cells (571 cells), against the other CD8^+^ subsets (naive, central memory, effector memory, TEMRA and tissue-resident memory).

The CTLA4^+^ naive CD4^+^ cells of this dataset were compared with the remaining naive CD4^+^ cells and with the MMoCHi-annotated Tregs by the same *t*-test as in the PBMC cohorts, considering genes expressed in more than 1% of the cells of one group and in at least 0.1% of the cells of the other. Each comparison was repeated against only the CD45RA^+^ cells of the compared population, gated on the CITE-seq CD45RA protein at the decision boundary of a two-component Gaussian mixture, to compare the CTLA4^+^ naive cells with resting rather than activated Tregs.

#### CellxGene Census data

We used the CellxGene Census (version 2024-07-01) through the cellxgene-census Python package, restricting the query to primary data (is_primary_data == True) and excluding the datasets used elsewhere in this work. Retrieving full expression matrices across hundreds of datasets via the Census was impractical, and the Census does not provide harmonized annotations at the resolution required here; we therefore retrieved only the genes needed for this analysis and identified naive CD4^+^ T cells directly from marker expression. Cells were required to express at least two of *CD3D*, *CD3E*, *CD3G*, *TRAC*, *TRBC1*, and *TRBC2* ; at least two of the naive markers *CCR7*, *TCF7*, *IL7R*, *SELL*, and *FOXP1* ; and either to express *CD4* or to lack expression of both *CD8A* and *CD8B*. Donor age was parsed from the development_stage field, and donors reported only as an age range were discarded. Since only a small set of genes was retrieved, cluster abundance could not be defined here by projection onto the contrastive space; instead, for each donor we quantified the fraction of naive CD4^+^ T cells expressing the gene that defines each cluster (*CTLA4*, *CD70*, *GREM2*, or *SOX4*). The analysis was restricted to blood samples from donors with no reported disease and with at least 300 naive CD4^+^ T cells, and abundance was regressed on age by ordinary least squares. Since cells were required to express T-cell receptor, naive and lineage markers, naive CD4^+^ T cells with low detection of these transcripts were discarded; the denominator is therefore smaller than the true naive compartment and the reported fractions are over-estimates. The association with age assumes this loss does not itself depend on age.

#### Robust contrastive learning

We applied RCL to naive CD4^+^ T cells from the Perez et al. discovery cohort, treating aged individuals (*≥* 60 years) as “cases” and young individuals (*≤* 40 years) as “controls”. To enable application of the learned representation across all datasets, we restricted the gene space to the intersection of the genes present in the four PBMC datasets and in the CITE-seq dataset. Within the intersected gene space, we selected the 2,000 most variable genes (using scanpy [82], flavor=“seurat_v3”, raw counts) among the aged individuals only, so that gene selection reflected variability within the group targeted by the analysis. Using a subset size of two (two aged and two young individuals per subsample), we learned ten projection vectors (the contrastive representation model), which together define the linear transformation from gene expression to ten contrastive components (i.e., a ten-dimensional contrastive representation). Cells from all datasets were mapped into this representation using the model genes; within each dataset, each component was then scaled by its standard deviation, so that downstream clustering and variance estimates were not dominated by an individual component or by dataset-specific scale. To identify heterogeneity enriched in younger rather than aged individuals, we repeated the entire procedure with the roles of the two age groups reversed (young individuals as “cases”), which yielded the SOX4^+^ cluster. As a non-contrastive reference, we trained an scVI model [7] on the same cells and genes, using the sample identifier, processing cohort, and SLE status as categorical covariates, and computed a UMAP from its latent space.

#### Data and statistical analysis

The fraction of naive CD4^+^ T cells was compared between age groups in the Yazar et al. dataset using a two-sided Wilcoxon rank-sum test. To calculate individual-level variance, we computed the variance of the individual’s cell embeddings along each of the ten contrastive components and summed the ten variances to obtain a single individual-level variance. We regressed this value on age using linear regression separately in each dataset and within disease strata (healthy individuals, SLE cases, and COVID-19 cases).

To define subpopulations, we used scanpy to build a neighbor graph on the ten contrastive components of the cells in the discovery dataset and clustered them using the Leiden algorithm at a deliberately high resolution (7.5) [83], chosen so that small, niche subpopulations would be resolved rather than absorbed into larger clusters; this yielded 288 clusters. For visualization, UMAP embeddings were computed separately within each dataset from its own scaled projections. Since a high resolution yields many small and poorly separated clusters, we computed cluster centroids in the contrastive space and retained the 50 clusters with the largest mean pairwise distance to all other centroids — a cap that limits the multiple-testing burden of the abundance tests below and thereby preserves power, and that is applied without reference to age. For each retained cluster, we computed its abundance within the naive CD4^+^ compartment of each individual and tested for an increase with age using a one-sided Wilcoxon rank-sum test between the two age groups, controlling the FDR at 5% across the 50 clusters (Benjamini-Hochberg), which yielded 15 significant clusters. Two of these did not form visually distinct clusters in the embedding and were not carried forward, leaving 13 subpopulations, each labeled by the gene most specifically expressed in it relative to the other clusters.

To evaluate the same subpopulations in the replication cohorts, we trained a random forest classifier (100 trees) on the discovery cells, using the ten contrastive components together with the union of the ten most differentially expressed genes of each cluster (*t*-test of each cluster against the remaining naive CD4^+^ cells) as features. Cells from the replication cohorts were assigned to clusters with this classifier; per-individual abundances were then computed among individuals contributing at least 300 naive CD4^+^ T cells and tested with the same one-sided Wilcoxon rank-sum test. Abundance within the naive CD4^+^ compartment was additionally regressed on age as a continuous variable by ordinary least squares. For the subpopulations with replicated age association, we repeated this regression in the replication cohorts using all cells of the sample as the denominator in place of the naive CD4^+^ compartment. In both analyses, individuals were included if they contributed at least 300 naive CD4^+^ T cells.

To check whether the CTLA4^+^ subpopulation exists in naive CD8^+^ T cells too, we projected the naive CD8^+^ cells of all five datasets onto the contrastive representation learned on naive CD4^+^ cells, using the same 2,000 model genes and scaling each component by its standard deviation within the dataset as above, and assigned them to clusters with the same random forest classifier. The abundance of the CTLA4^+^ cluster within the naive CD8^+^ compartment was regressed on age in the Perez et al. and Yazar et al. datasets; since naive CD8^+^ cells are fewer, individuals were included if they contributed at least 50 naive CD8^+^ cells.

To place the abundance of the CTLA4^+^ naive-phenotype population in context, we compared it with the abundance of regulatory T cells in the same samples. Regulatory T cells were taken as the cells carrying the CellTypist Treg annotation, from the same annotations used throughout. The CTLA4^+^ population was defined in two ways. First, as the cells assigned to the CTLA4^+^ cluster — directly in the discovery cohort, and by the random forest classifier described above in the replication cohorts. Second, and independently of the contrastive representation, as the cells carrying the CellTypist naive CD4^+^ T cell annotation with log-normalized *CTLA4* expression of at least 1 (requiring non-zero expression instead gives nearly identical results); this definition serves as a check that the comparison does not depend on the learned representation or on the cluster assignment procedure. For each individual we computed the ratio of the number of CTLA4^+^ naive CD4^+^ T cells to the number of regulatory T cells, and summarized each dataset by the median of this ratio across its individuals, giving one value per dataset. Individuals were included if they contributed at least 300 cells in total and at least one cell of each of the two populations compared, so that the ratio was both defined and non-zero. The two definitions gave nearly identical medians, and the values reported are those obtained with the cluster-based definition.

To characterize differential expression between clusters, we tested each of them against all remaining naive CD4^+^ cells with a *t*-test, after excluding ribosomal protein genes. In the discovery cohort, genes were called differentially expressed at a Bonferroni-corrected threshold of 0.05 over all tested genes and an absolute log fold change above 0.25; in the replication cohorts, the same test was restricted to the discovery gene set, with Bonferroni correction over that set. Genes were required to be expressed in more than 1% of cells either in the cluster or in the background population, so that a handful of expressing cells could not produce an extreme fold change. Reported markers are the genes called differentially expressed, in the same direction,in both the discovery dataset (Perez) and the largest replication dataset (Yazar).

To compare the CTLA4^+^ population with the non-naive compartments, we derived a gene signature for each compartment in the discovery dataset, for the compartments defined above. Each non-naive compartment was tested against the remaining cells of its lineage with a *t*-test over the genes shared by all datasets, excluding ribosomal protein genes, and its signature comprised the genes upregulated at a Bonferroni-corrected threshold of 0.05 with a log fold change of at least 1 and expressed in more than 1% of the compartment’s cells. Each cell was scored by the mean expression of the signature genes after scaling each gene to unit variance across the cells of the lineage. Signatures were derived once in the discovery dataset and applied unchanged to the replication cohorts, with the scaling recomputed within each dataset.

### Mouse scRNA-seq datasets

#### Mouse aging cohorts

We used the spleen data of the Tabula Muris Senis atlas [58], combining its 10x and Smart-seq2 datasets and retaining cells annotated by the authors as T cells. Counts were normalized to a total of 10,000 per cell and log1p-transformed. To isolate naive T cells, we clustered the cells with the Leiden algorithm (resolution 0.1) and retained the cluster with the highest mean expression of the naive markers *Ccr7*, *Tcf7*, *Il7r*, *Sell*, and *Foxp1* ; within that cluster, cells were further required to express at least two of these markers and at least one of *Cd4*, *Cd8a*, and *Cd8b1*. The four oldest mice (30 months) yielded too few naive T cells to meet the inclusion criterion described below — expected at that age — and are therefore excluded from this analysis.

For the He et al. dataset [57] we used the authors’ processed object of splenic T cells (raw UMI counts and cluster annotations; one library per mouse), with ages converted from weeks to months, and normalized the counts in the same way. Since naive T cells were annotated by the authors, we retained the eight clusters annotated as naive CD4^+^ or CD8^+^ T cells (including the subclusters the authors labelled early-activated, *Isg15*, and stem-like) in place of the clustering step, and additionally applied the same marker requirements as above.

#### Downstream analysis

The two datasets were analyzed in the same way. The contrastive representation learned from human naive CD4^+^ T cells was transferred to mouse by mapping each human gene symbol of the model to its counterpart symbol in mouse, retaining the genes present in the dataset at hand, and applying the corresponding components of the projection matrix; mouse cells were then mapped into the representation by this linear transformation. This left 1,649 of the model genes in the He et al. cohort and 1,517 in Tabula Muris Senis (out of 2,000 genes in the human model). A neighbor graph and a UMAP embedding were computed from these projections separately within each dataset. Cells were called CTLA4^+^ if *Ctla4* expression was above zero, and for each sample we computed the fraction of CTLA4^+^ cells among naive T cells, separately in the CD4^+^ (*Cd4*) and CD8^+^ (*Cd8a* or *Cd8b1*) compartments, retaining samples that contributed more than ten cells of the compartment in question, and regressed this fraction on age by linear regression.

In the He et al. cohort, the CTLA4^+^ naive cells of each lineage were additionally compared with the remaining naive cells and with the non-naive compartments defined from the authors’ annotations: CD4^+^ effector (CD4 TEM) and regulatory (resting and activated Tregs) cells, and CD8^+^ effector (CD8 TEM and *Gzmk* clusters) and terminal-effector cells. Each comparison used a *t*-test on the log-normalized expression, excluding ribosomal protein genes and genes detected in 0.5% or fewer of the cells of either group, with differential expression called at a Bonferroni-corrected threshold of 0.05 over all genes and an absolute log fold change above 0.25. Gene signatures of the non-naive compartments were derived and scored as in the human analysis.

### Experimental profiling of CTLA4^+^ naive-phenotype T cells

#### Naive T cell purification

Spleens were harvested from C57BL/6, OT-II, or OT-I mice, red blood cells were lysed with ACK lysis buffer, and the remaining splenocytes were washed and resuspended in MACS buffer (PBS, 0.5% BSA, 2 mM EDTA). Naive CD4^+^ T cells were enriched by negative selection with a Naive CD4^+^ T Cell Isolation Kit (Miltenyi Biotec) according to the manufacturer’s protocol: splenocytes were incubated with a cocktail of biotin-conjugated antibodies against non-CD4^+^ lineage markers, including CD25, followed by anti-biotin microbeads, and the labeled non-target cells were depleted by passage through an LS column on a MACS separator (Miltenyi Biotec). Because CD25 is included in the depletion cocktail, regulatory T cells are removed at this step. The untouched, CD4-enriched fraction was then incubated with anti-CD62L microbeads and enriched by positive selection on a second LS column, yielding a fraction highly enriched for naive CD4^+^ T cells. Naive CD8^+^ T cells were isolated by the same procedure, using the corresponding naive CD8^+^ T cell isolation kit.

#### CTLA4-based sorting

MACS-enriched naive T cells were stained for surface CD3, CD4, CD44, and CD62L, together with CTLA4 and a viability dye, and sorted by fluorescence-activated cell sorting (FACS) on a five-laser BD FACSAria into CTLA4^+^ and CTLA4*^−^* populations. Cells were gated on live, single lymphocytes and then on CD3^+^CD4^+^ (or CD3^+^CD8^+^) CD62L^+^CD44*^−^* before separation by CTLA4 expression.

#### Cell culture

Sorted CTLA4^+^ and CTLA4*^−^* T cells were cultured in complete RPMI-1640 medium (10% FBS, 1% penicillin/streptomycin, 1% non-essential amino acids, 1% sodium pyruvate, 2 mM L-glutamine, and 50 µM β-mercaptoethanol) at 37*^◦^*C in a humidified 5% CO_2_ incubator for 3–7 days. C57BL/6 cells were stimulated polyclonally with plate-bound anti-CD3 (1 µg/ml) and anti-CD28 (3 µg/ml) antibodies to drive activation and proliferation. For OT-II and OT-I cells, stimulation was instead provided by irradiated APCs pulsed with OVA peptide (OVA_323-339_ at 5 µg/ml) for OT-II cells, or by splenocytes pulsed with SIINFEKL peptide for OT-I cells, at a 1:1 T cell-to-APC ratio. Where indicated, anti-CTLA4 (5 µg/ml; clone 9H10), anti-CD80 (5 µg/ml; clone 16-10A1), and anti-CD86 (5 µg/ml; clone A17199H) blocking antibodies were added to the cultures.

#### Spectral flow cytometry acquisition

Cells were stained with fluorochrome-conjugated antibodies and acquired on a five-laser Cytek Aurora spectral flow cytometer. Instrument quality control was performed before each acquisition according to the manufacturer’s recommendations. Single-stained reference controls were used to generate a spectral signature for each fluorochrome, and unstained cells were included to define autofluorescence. Spectral unmixing was performed with the instrument software, and the unmixed FCS files were exported for downstream analysis.

Unmixed FCS files were pre-gated in FlowJo (BD Life Sciences): samples were first gated on forward- and side-scatter parameters to exclude debris, followed by doublet exclusion using forward-scatter area and height parameters, and, where a viability dye was included (all experiments but C57BL/6 Exp C), by exclusion of dead cells using a viability dye (Live/Dead Blue, Invitrogen). The retained events were exported for analysis. All gating and quantification reported here were performed on these exported files with the pipeline described below; every threshold, whether fitted from the data or set manually, was applied identically to all samples within an experiment, except where noted.

#### Quantification of naive-phenotype CTLA4^+^ cells

Splenocytes were acquired on a BD FACSAria without stimulation, with one pooled sample per age group per compartment in each of three experiments (Exps 1–3); CD4^+^ cells were acquired in all three experiments and CD8^+^ cells in two, giving five age-matched pairs. Fluorescence intensities were compensated using the spillover matrix recorded at acquisition and arcsinh-transformed with cofactor 150. Lymphocytes were gated on scatter by excluding events below the second percentile of FSC-A, events at detector saturation, and the upper 5% of SSC-A. Samples that had not been (sufficiently) pre-enriched for the lineage of interest, and CD4^+^ samples in which CD4 was clearly bimodal, were additionally gated on the corresponding lineage marker. Naive cells were then defined as CD62L^+^CD44^lo^ for CD4^+^ and CD62L^+^ for CD8^+^: CD62L positivity was set at the decision boundary of a two-component Gaussian mixture fitted to the marker, that is, the intensity between the two component means at which a cell becomes more likely to belong to the high-expression component than to the low-expression one. The CD44^lo^ boundary was set at the density valley between the two largest kernel-density peaks of CD44, since CD44 is broadly expressed in these samples and its lower mode is not a true negative population. CD44 was not used for CD8^+^ cells, in which naive cells were too few to fit a stable lower mode.

Since CTLA4 is rare and unimodal here, a mixture-based threshold does not apply; CTLA4 positivity was instead called at median + *k ·* SD, with the standard deviation estimated from the negative half of the distribution reflected about the median, using *k* = 3 by default. Every threshold was fitted once per experiment on the pooled young and aged cells of that experiment and applied identically to both samples, so that a difference between age groups cannot arise from gating. The readout was the percentage of CTLA4^+^ cells within the naive compartment. Each compartment was tested by an exact one-sided paired sign-flip permutation test on log_2_ (aged*/*young) across experiments, with an increase with age as the alternative hypothesis specified a priori by the single-cell analyses. The two compartments were then combined in a stratified sign-flip test with compartment as a stratum, in which each stratum is standardized by its own exact null so that neither compartment dominates and the pooled null is the Cartesian product of the per-stratum nulls; with five pairs, the smallest attainable p-value is 2*^−^*^5^ = 0.031.

#### Evaluation of activation profile in response to stimulation

Spectral flow data were arcsinh-transformed with cofactor 500. Six independent stimulation experiments were analyzed: OT-II (CD4^+^; three CTLA4*^−^* and three CTLA4^+^ cultures), OT-I (CD8^+^; three CTLA4*^−^* and one CTLA4^+^), and four C57BL/6 experiments: Exp A (CD4^+^; one young and one aged mouse per CTLA4*^−^*/CTLA4^+^ arm), Exp B (CD4^+^ and CD8^+^; one young and one aged mouse per arm and lineage), Exp C (CD4^+^ and CD8^+^; two replicate cultures per arm and lineage) and Exp D (CD4^+^; four CTLA4*^−^* and two CTLA4^+^ cultures). Exp D was acquired in the same run and with the same panel as OT-II; Exps A–C were acquired on separate days, each with its own panel. A fifth C57BL/6 acquisition (CD4^+^ and CD8^+^) was excluded before analysis: CD25, Ki67, CD44 and Foxp3 were all unimodal in its lineage-gated cells.

In OT-II and OT-I, T cells were gated per tube: CD4^+^ (OT-II) or CD8^+^ (OT-I) at the antimode (density valley) of a two-component Gaussian mixture, and CD3^+^ by the same rule where CD3 was bimodal (OT-II; in OT-I CD3 was unimodal and not used). Fitting per tube in this case is deliberate: the fraction of T cells in these cultures vary with expansion, so a single pooled cut would track the T:APC ratio rather than the lineage marker. In the C57BL/6 experiments, the mixture fits did not yield valid thresholds consistently, so T cells were gated manually, one CD3 and one CD4 (or CD8) threshold per experiment and lineage. We quantified CD25, Ki67, CD44, and Foxp3, together with an inhibitory/exhaustion signature defined as the percentage of cells positive for at least three of PD1, LAG3, TIGIT, TIM3, and TOX.

Positivity thresholds for the readout markers (CD25, Ki67, CD44, Foxp3 and the five signature markers) were set manually, one per marker and experiment, on the density of the lineage-gated cells pooled over the CTLA4*^−^* and CTLA4^+^ arms. CD25 was not available in the OT-I panel; the inhibitory/exhaustion signature was evaluated only where the panel carried all five of its markers (OT-II, OT-I and Exp D); Foxp3 was evaluated on CD4^+^ cells only. Each readout was compared between the CTLA4*^−^* and CTLA4^+^ arms by a two-sided stratified permutation test, with experiment *×* lineage as strata so that cultures are relabeled only within one acquisition and lineage. Within each stratum the difference in arm means was standardized by its own exact permutation null. The standardized differences were summed across strata and compared with the pooled null, enumerated exactly when small enough and otherwise sampled (200,000 draws). Within an experiment, CD4^+^ and CD8^+^ cultures are pooled for display only.

As a marker-independent readout of expansion in the two antigen-specific models, which contain APCs as a non-expanding denominator, we quantified the fraction of live T cells among all recorded events (CD3^+^CD4^+^ in OT-II, CD8^+^ in OT-I) and applied the same permutation test (20 *×* 4 = 80 arrangements; smallest attainable p-value 0.0125).

#### CTLA4 blockade

In the blockade experiment (OT-II), each culture was summarized by the five readouts described above as percent positive, standardized across samples; the mean and median arcsinh intensity were used as alternative quantifications in sensitivity analyses. Cells were gated CD3^+^CD4^+^ with one CD3 threshold per arm rather than per culture, so that tube-to-tube variation in the gate could not itself create apparent distances between cultures. Each arm’s CD3 threshold was fitted on the pooled cells of its replicates free of unmixing artifacts (two cultures carried a large population of events with a spectral unmixing error; see below) and then applied to all replicates of the arm, as the density valley of a two-component Gaussian mixture or, for the CTLA4^+^ arm (components overlap, without a valley), as the mixture’s decision boundary. CD4 was gated with a single threshold shared by all arms and learned inside the CD3^+^ cells (i.e., after excluding APCs), with the threshold (mixture antimode) fitted on replicates with a bimodal CD4 distribution and applied to every replicate. One of the two affected cultures, an antibody-treated CTLA4^+^ culture, recovered under a stringent CD3/CD4 gate (where remaining cells become indistinguishable from the clean cultures; Supplementary Fig.

Each culture was placed on a map by its mean distance to the naive cultures and its mean distance to the unblocked CTLA4^+^ cultures, excluding the culture itself when computing the distance to its own group, using Euclidean distance (based on the five readouts described above as the features) as the primary metric and cosine and correlation distances as sensitivity analyses. The shift was tested by an exact one-sided label-permutation test of the hypothesis that unblocked CTLA4^+^ cultures lie farther from the naive group than antibody-treated ones, over the (^5^_2_) = 10 relabelings of the blocked and unblocked CTLA4^+^ cultures, for which the smallest attainable p-value is 0.10.

#### Quantification of the CD25^+^CD27^+^Foxp3^hi^ population

The population was defined by manually setting CD25, CD27, and Foxp3 thresholds per experiment, shared by all arms, and quantified as the percentage of gated CD3^+^CD4^+^ cells per tube. In OT-II, the CTLA4^+^ and CTLA4*^−^* cultures were compared by an exact two-sided permutation test (smallest attainable p-value 0.10). In the CD4^+^ tubes of C57BL/6 Exps A–D, the population was tested by a one-sided stratified permutation test (CTLA4^+^ *>* CTLA4*^−^*, the direction fixed by the OT-II result), with experiments as strata and replicates (tubes) as samples, both for the gated fraction and for the abundance of the corresponding CytoVI clusters.

#### CytoVI embeddings of the CD4^+^ stimulation experiments

For each CD4^+^ stimulation experiment (OT-II and C57BL/6 Exps A–D) we fitted a separate CytoVI model [60] to the lineage-gated T cells (all four arms in OT-II), using the arcsinh-transformed intensities (cofactor 500) of all stained markers in that experiment’s panel except the lineage markers used for gating (CD3, CD4). Each model used the markers available in its experiment (19 for OT-II; 15, 16, 13 and 19 for Exps A–D). Models were trained with the tube as the batch covariate, and the latent representation was used to build a nearest-neighbor graph, a UMAP embedding and Leiden clusters. Since the arm is nested within the batch covariate, the batch correction absorbs part of the arm contrast, so structure that survives it is a conservative finding.

#### Fresh cells staining (unstimulated splenocytes)

Splenocytes from three C57BL/6 mice (6 month old) were harvested without stimulation. Red blood cells were lysed using ACK lysis buffer, and the resulting splenocytes were washed and stained with the indicated fluorochrome-conjugated antibodies, either directly (two of the three mice) or after anti-CD3 enrichment (all three), and acquired using a spectral flow cytometer (five-laser Cytek Aurora). Prior to sample acquisition, instrument quality control was performed according to the manufacturer’s recommendations. Single-stained reference controls were used to generate spectral reference signatures for each fluorochrome, and unstained cells were included to define autofluorescence. Spectral unmixing was performed using instrument software, and the resulting unmixed FCS files were exported for downstream analysis.

Unmixed data were pre-gated in FlowJo for singlets and live cells, exported, and arcsinh-transformed with cofactor 500, followed by manual gating as follows. Lymphocytes were gated on scatter, CD4^+^ and CD8^+^ cells on a CD4/CD8 quadrant shared by all tubes, and within each tube and lineage, we gated naive cells (CD62L^+^CD44*^−^*), central memory (CD44^+^CD62L^+^), and effector (CD44^+^CD62L*^−^*) cells. CTLA4 and Foxp3 were gated manually, with the unstained control as the background reference, and the percentage of Foxp3^+^ cells among the CTLA4^+^ cells of each subset (naive, central memory, effector) was reported per tube and lineage with Wilson 95% confidence intervals. CD25 was not assessable in this run (its single-stain control was no brighter than the unstained tube).

## Acknowledgments

T.C. was supported by the Swiss National Science Foundation (SNSF), grants P2ELP2_199740 and P500PT_214441 during the majority of this work, and acknowledges support from the Vienna Science and Technology Fund (WWTF), grant ID 10.47379/VRG25019. Y.W. was supported in part by funding from the Office of Naval Research under grant N00014-23-1-2590, the Department of Energy under grant DE-SC0026902, the National Science Foundation under grant DMS-2310831, DMS-2428059, IIS-2435696, IIS-2440954, a Michigan Institute for Data Science Propelling Original Data Science (PODS) grant, Two Sigma Investments LP, and LG Management Development Institute AI Research. Any opinions, findings, and conclusions or recommendations expressed in this material are those of the authors and do not necessarily reflect the views of the sponsors.

