## Supplementary Materials for "Robust single-cell analysis through subsampling reveals hidden naive T cell states in aging"

### 1 Supplementary Figures

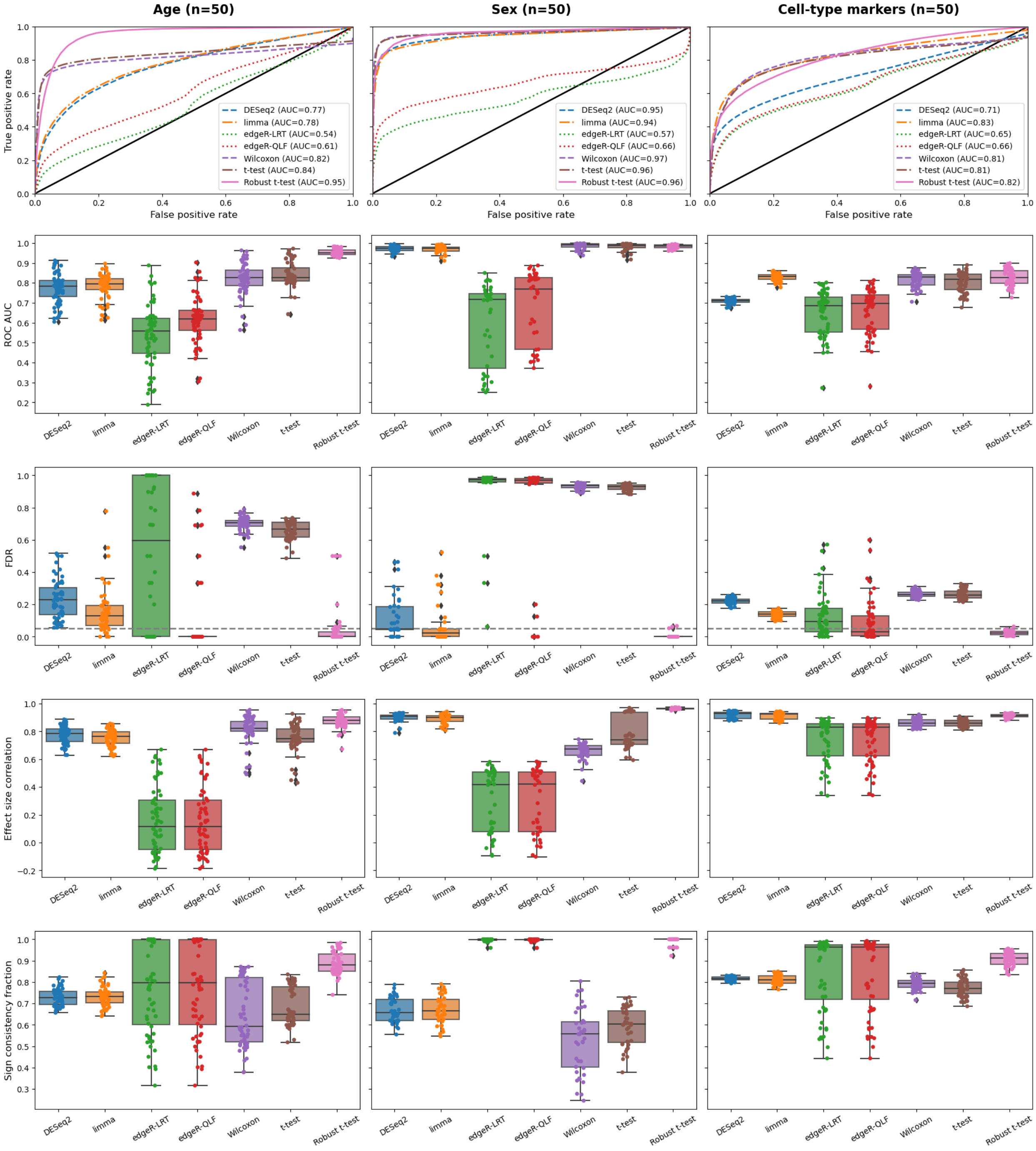

Figure S1: Performance in identifying gold-standard DEGs associated with age, sex, and cell-type identity in $CD4^+$ and $CD8^+$ T cells across 60 randomly drawn data batches ($n = 50$ individuals each; 20 batches from each of three independent datasets). Receiver operating characteristic (ROC) curves demonstrate the mean area under the ROC curve (AUC) across the 60 batches, and boxplots show the distribution — across the data batches — of the ROC AUC, false discovery rate (FDR), correlation between estimated and gold-standard effect sizes, and concordance in effect direction (sign). Horizontal dashed lines indicate the target FDR (0.05).

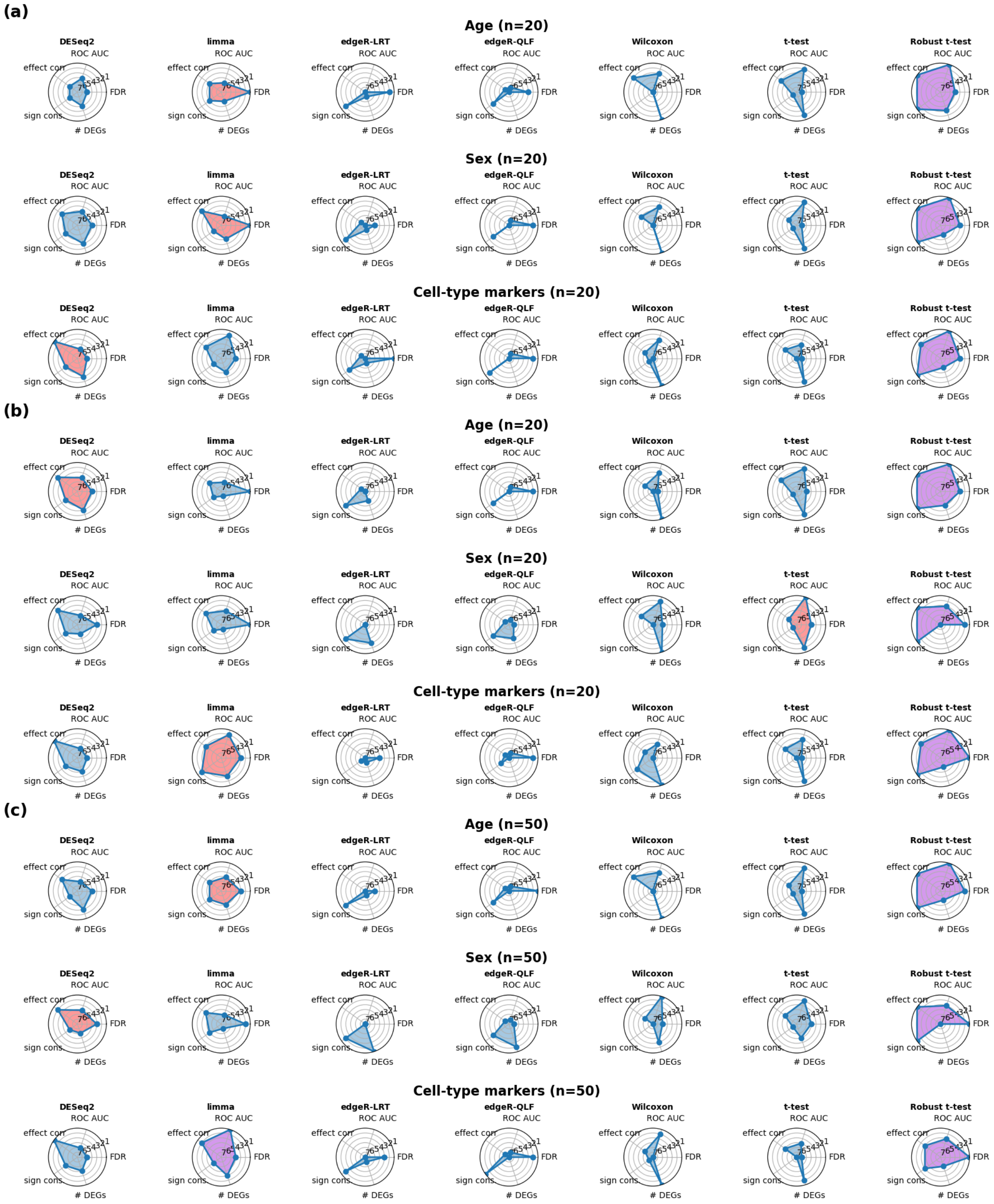

Figure S2: (a) Rank-based summary of performance in identifying gold-standard DEGs with age, sex, and cell-type identity in $CD4^+$ and $CD8^+$ T cells, showing area under the ROC curve (AUC), false discovery rate (FDR), number of DEGs called, correlation between estimated and gold-standard effect sizes (“effect corr”), and concordance in effect direction (“sign cons”). Radial axes indicate method rank (higher is better) based on average performance across 60 data batches of 20 individuals each (20 batches per dataset across three independent datasets). In each row, the radar plot for the top-performing method, based on the average rank across all metrics, is highlighted in violet, and the second-best method is highlighted in red. (b) Same analysis as in (a), but applied to five cell subtypes: naive $CD4^+$ T, naive $CD8^+$ T, $CD8^+$ effector T, naive B, and CD16-high NK cells. (c) Same analysis as in (a), but using batches of 50 individuals each.

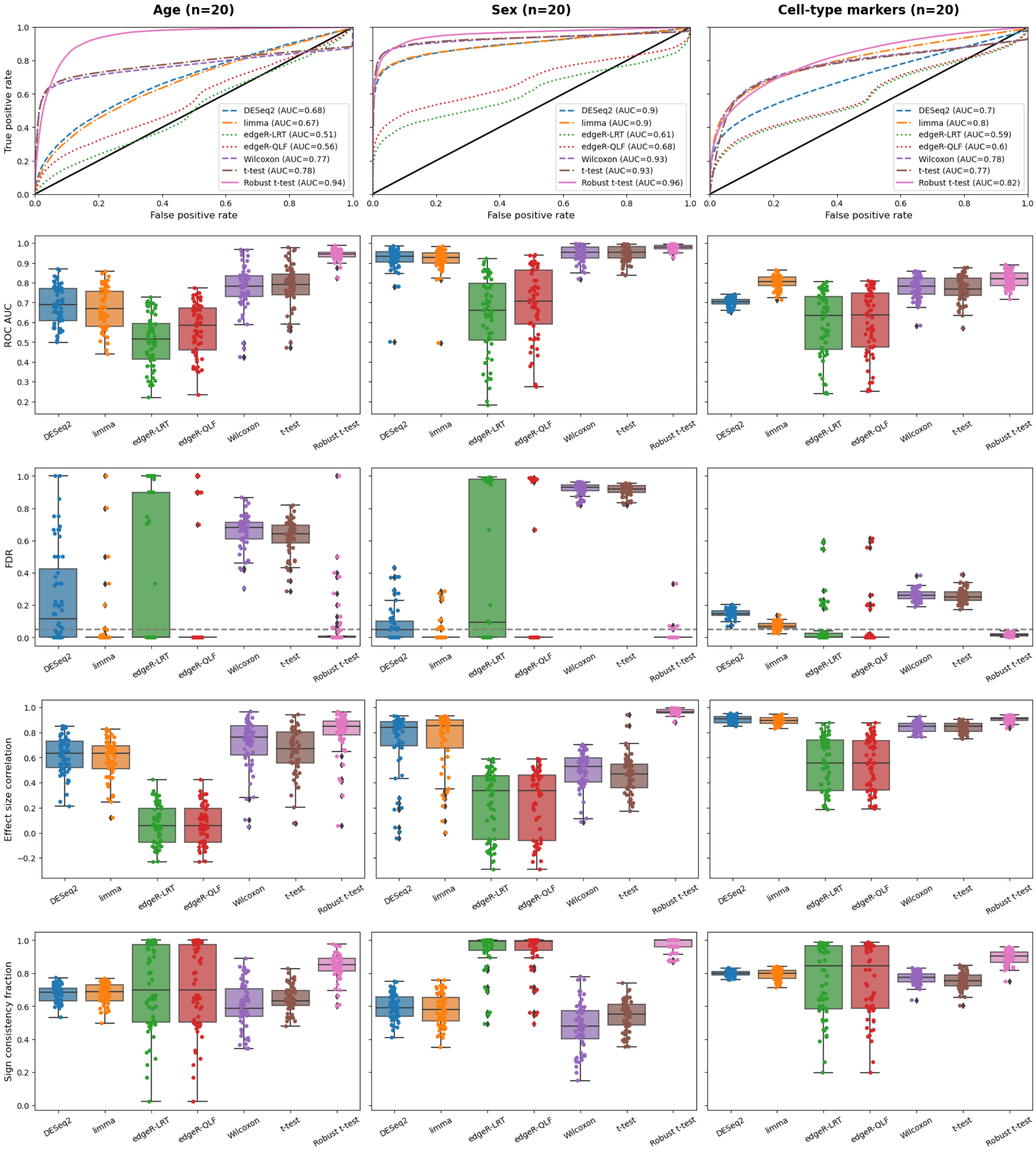

Figure S3: Performance in identifying gold-standard DEGs associated with age, sex, and cell-type identity in $CD4^+$ and $CD8^+$ T cells across 60 randomly drawn data batches ($n = 20$ individuals each; 20 batches from each of three independent datasets). Receiver operating characteristic (ROC) curves demonstrate the mean area under the ROC curve (AUC) across the 60 batches, and boxplots show the distribution — across the data batches — of the ROC AUC, false discovery rate (FDR), correlation between estimated and gold-standard effect sizes, and concordance in effect direction (sign). Horizontal dashed lines indicate the target FDR (0.05).

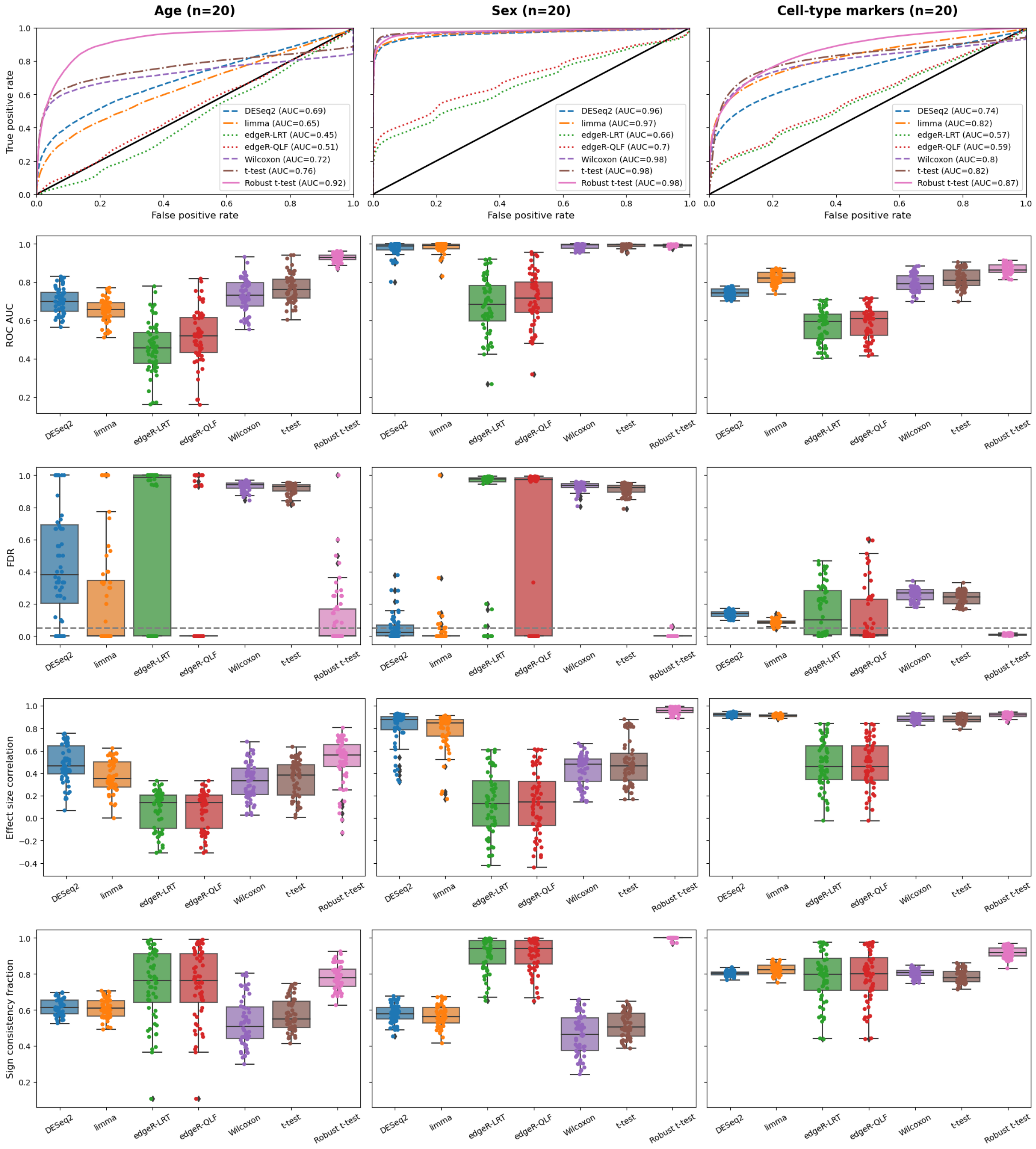

Figure S4: Performance in identifying gold-standard DEGs associated with age, sex, and cell-type identity across five cell subtypes, including naive $CD4^+$ T, naive $CD8^+$ T, $CD8^+$ effector T, naive B, and CD16-high NK cells. Receiver operating characteristic (ROC) curves demonstrate the mean area under the ROC curve (AUC) across 60 randomly drawn data batches ($n = 20$ individuals each; 20 batches from each of three independent datasets). Boxplots show the distribution — across data batches — of the ROC AUC, false discovery rate (FDR), correlation between estimated and gold-standard effect sizes, and concordance in effect direction (sign). Horizontal dashed lines indicate the target FDR (0.05).

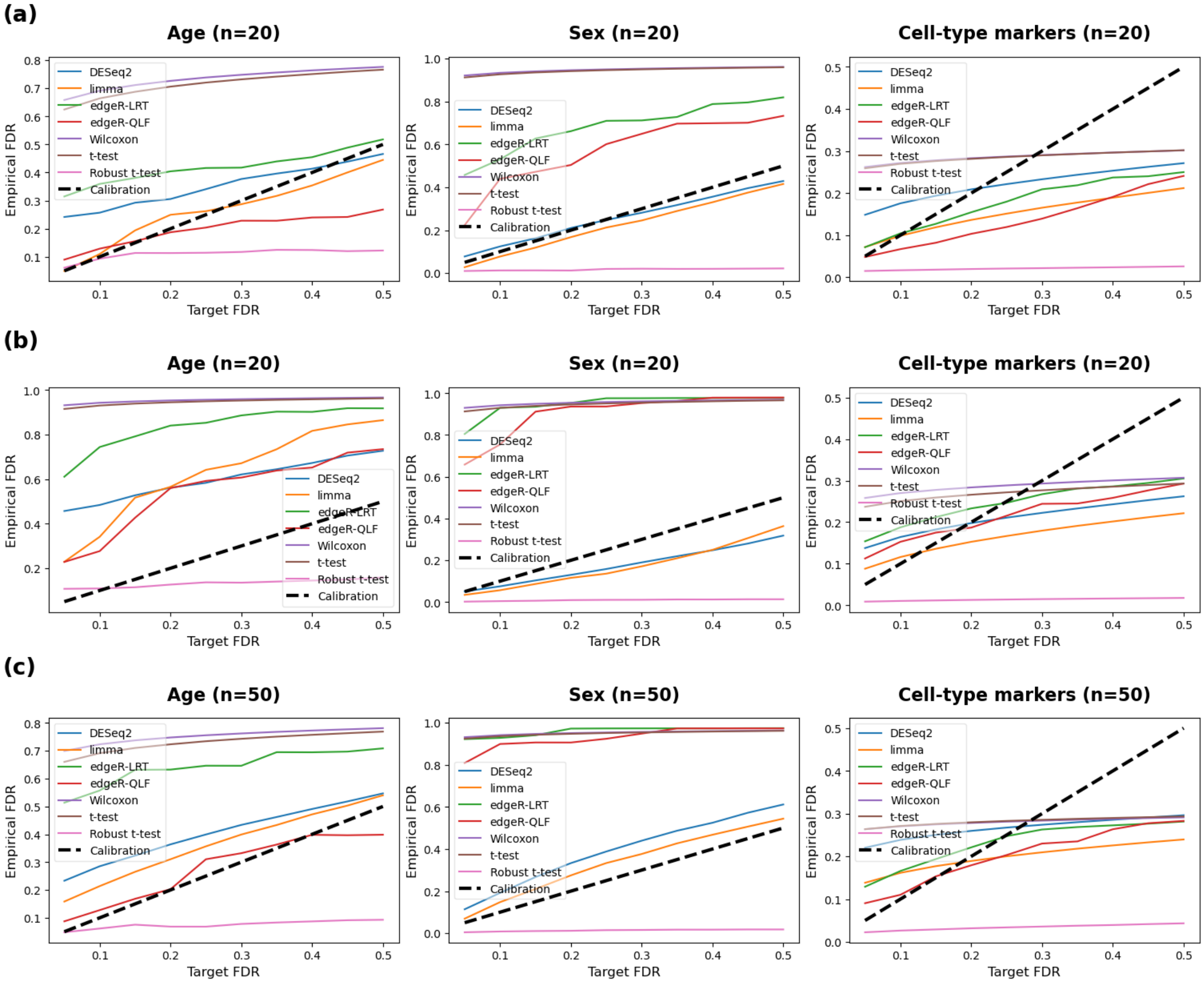

Figure S5: (a) Calibration of Type I error rates in identifying gold-standard DEGs associated with age, sex, and cell-type identity in $CD4^+$ and $CD8^+$ T cells. Shown are empirical false discovery rate (FDR) levels for varying target FDR thresholds, averaged across 60 randomly drawn data batches ($n = 20$ individuals each; 20 batches from each of three independent datasets). Deviations above the dashed black line indicate inflated Type I error rates, and deviations below the line indicate conservative error rates. (b) Same as (a), but evaluated across five cell subtypes: naive $CD4^+$ T, naive $CD8^+$ T, $CD8^+$ effector T, naive B, and CD16-high NK cells. (c) Same as (a), but using $n = 50$ individuals per data batch.

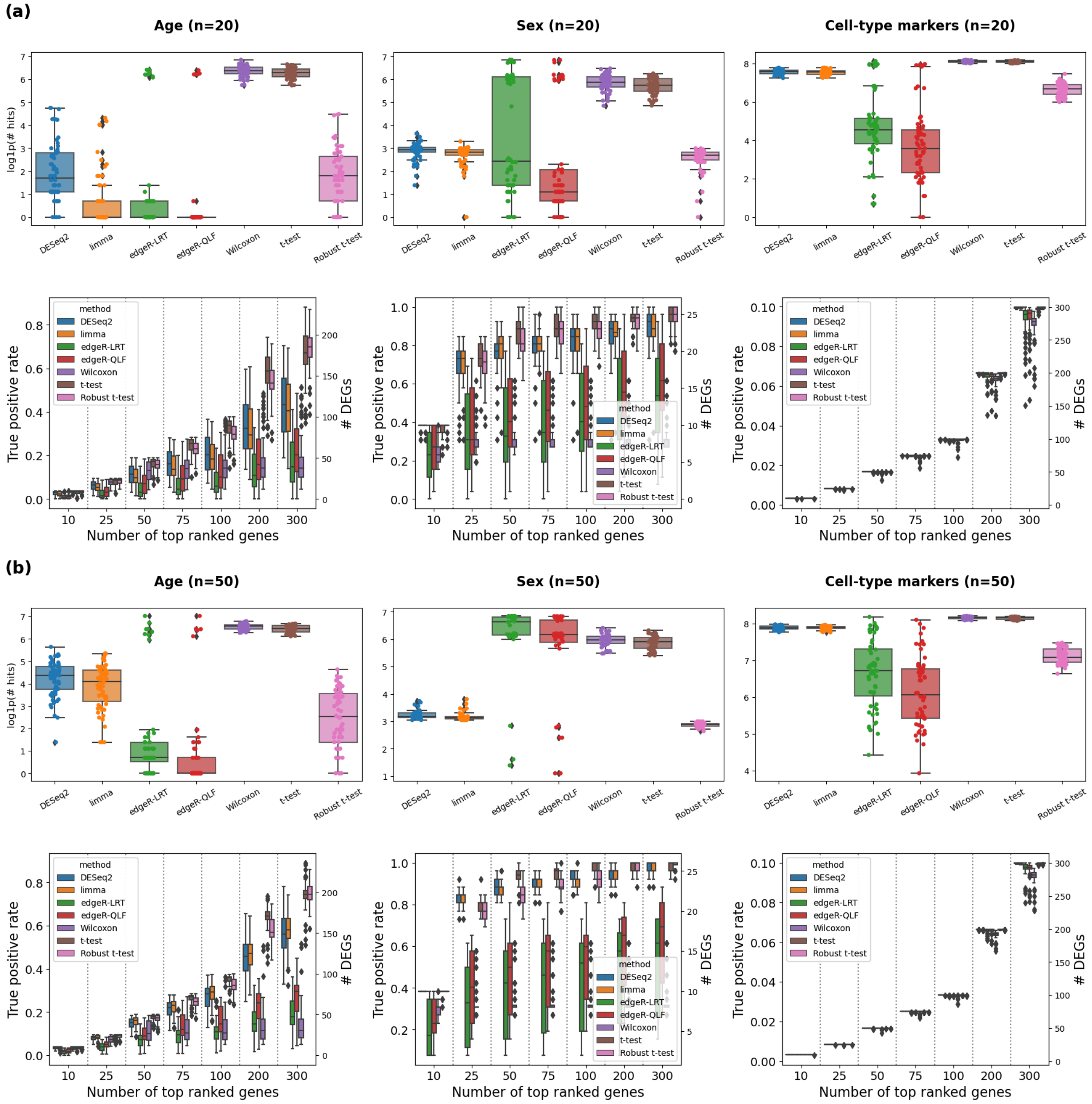

Figure S6: Sensitivity and power in identifying gold-standard DEGs associated with age, sex, and cell-type identity in $CD4^+$ and $CD8^+$ T cells. Shown are the distributions of the log-scaled number of significant genes and the true positive rate, defined as the fraction of gold-standard DEGs among top-ranked genes across varying thresholds. Each distribution is based on 60 randomly drawn data batches (either $n = 20$ or $n = 50$ individuals per batch; 20 batches from each of three independent datasets).

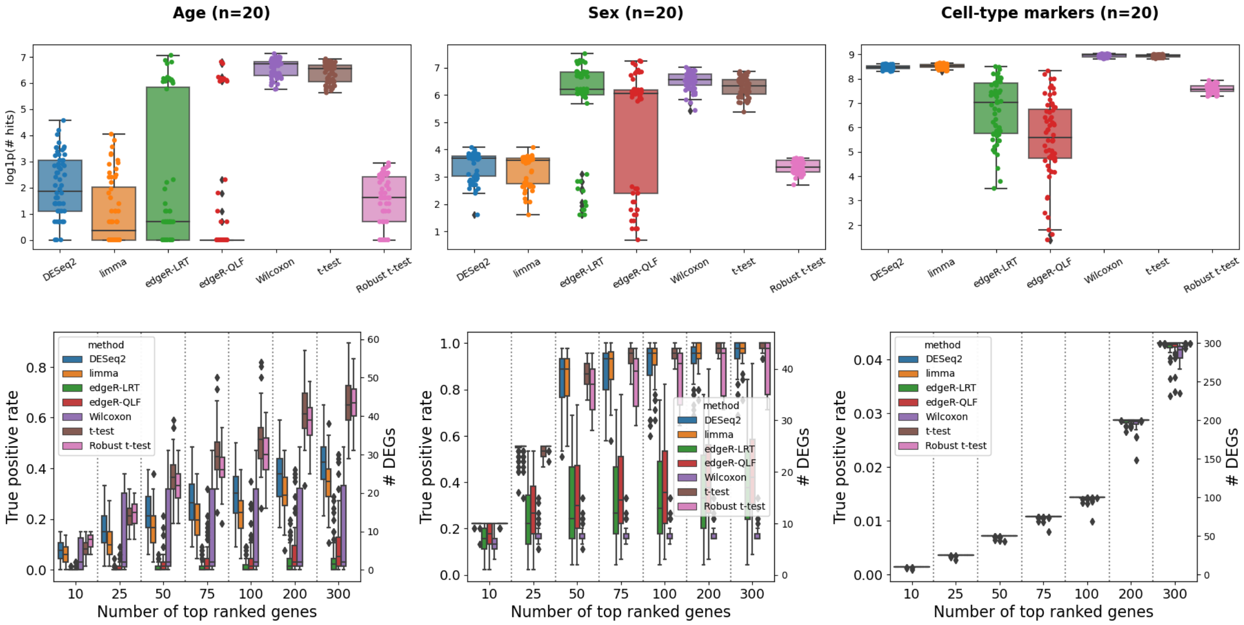

Figure S7: Sensitivity and power in identifying gold-standard DEGs associated with age, sex, and cell-type identity in five cell subtypes, including naive $CD4^+$ T, naive $CD8^+$ T, $CD8^+$ effector T, naive B, and CD16-high NK cells. Shown are the distributions of the log-scaled number of significant genes and the true positive rate, defined as the fraction of gold-standard DEGs among top-ranked genes across varying thresholds. Each distribution is based on 60 randomly drawn data batches ($n = 20$ individuals per batch; 20 batches from each of three independent datasets).

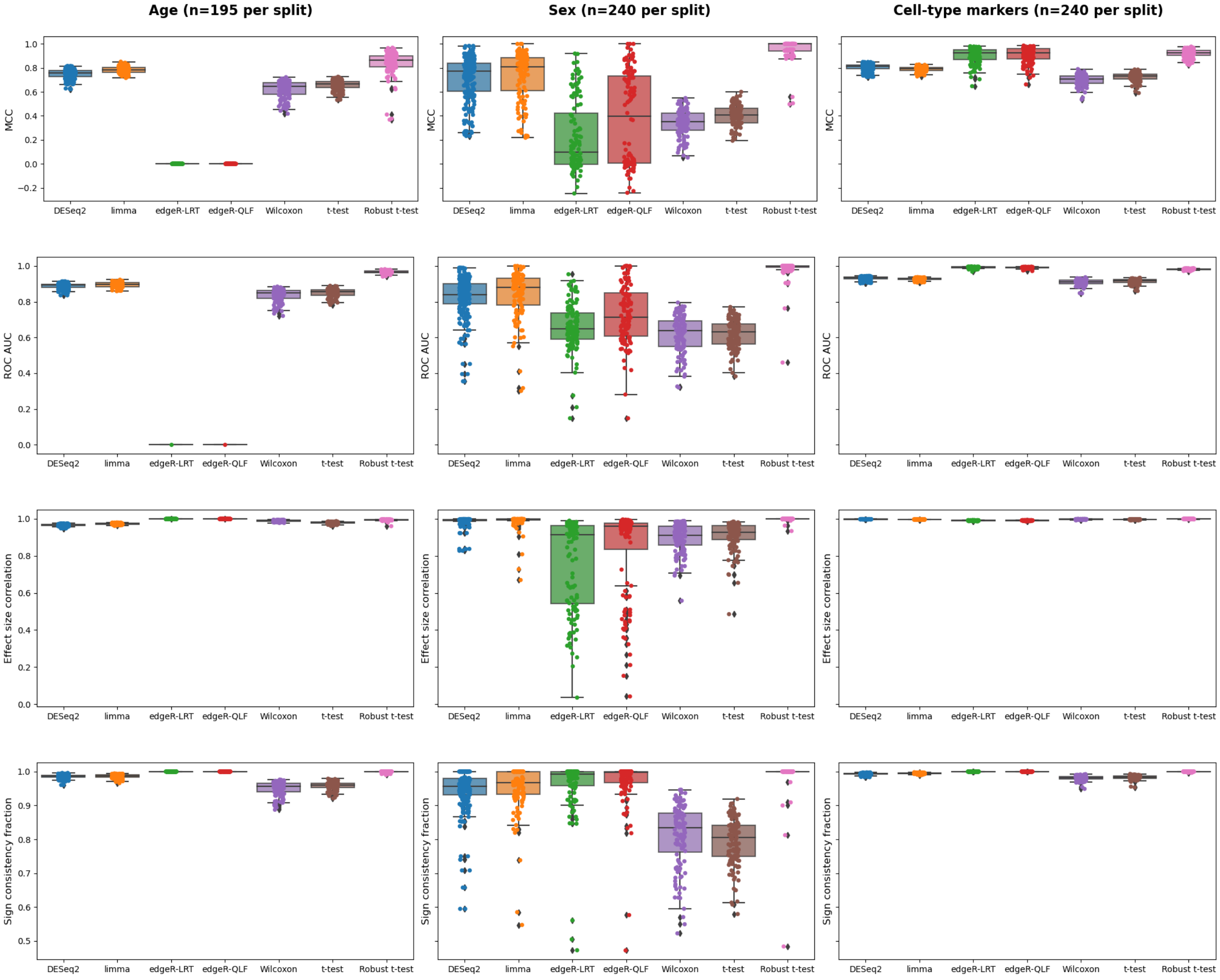

Figure S8: Consistency of DEGs associated with age, sex, and cell-type identity in $CD4^+$ and $CD8^+$ T cells across random splits of the Yazar et al. dataset. Each discovery/validation split pair was evaluated using the Matthews correlation coefficient (MCC), area under the receiver operating characteristic curve (ROC AUC), correlation between estimated effect sizes, and concordance in effect direction (sign). Boxplots show distributions across ten independent four-way splits of the dataset.

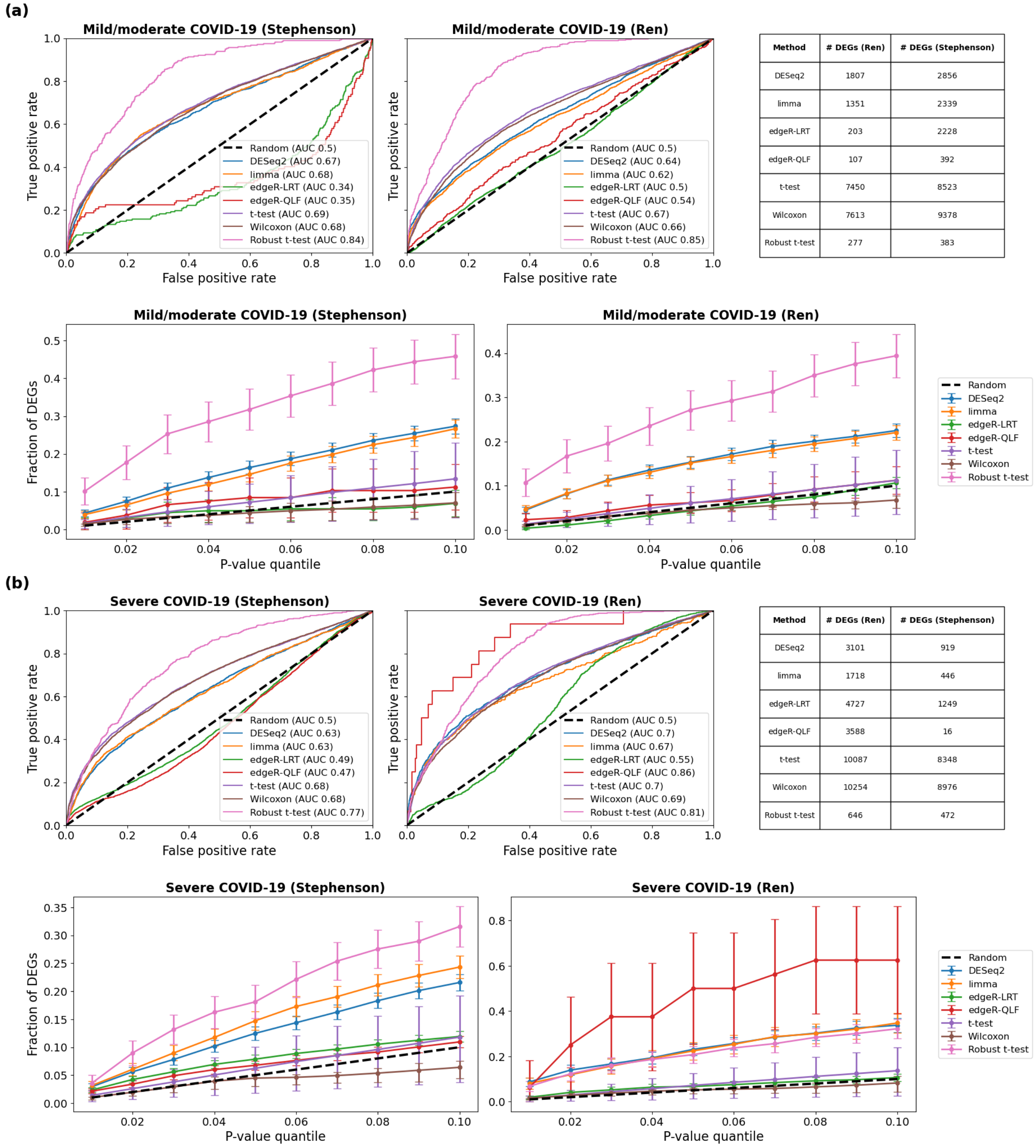

| Method | # DEGs (Ren) | # DEGs (Stephenson) |
| --- | --- | --- |
| DESeq2 | 1807 | 2856 |
| limma | 1351 | 2339 |
| edgeR-LRT | 203 | 2228 |
| edgeR-QLF | 107 | 392 |
| t-test | 7450 | 8523 |
| Wilcoxon | 7613 | 9378 |
| Robust t-test | 277 | 383 |

| Method | # DEGs (Ren) | # DEGs (Stephenson) |
| --- | --- | --- |
| DESeq2 | 3101 | 919 |
| limma | 1718 | 446 |
| edgeR-LRT | 4727 | 1249 |
| edgeR-QLF | 3588 | 16 |
| t-test | 10087 | 8348 |
| Wilcoxon | 10254 | 8976 |
| Robust t-test | 646 | 472 |

Figure S9: (a) Replication of DEGs associated with mild/moderate COVID-19 across seven cell types in the Stephenson et al. and Ren et al. datasets. For each discovery/validation pairing of the two datasets, shown are receiver operating characteristic (ROC) curves, the number of DEGs identified in each dataset, and the fraction of these DEGs validated in the second dataset under varying thresholds of top-ranked genes, defined by quantiles of p-value rankings. (b) Same as (a), but for DEGs between severe COVID-19 cases and healthy controls.

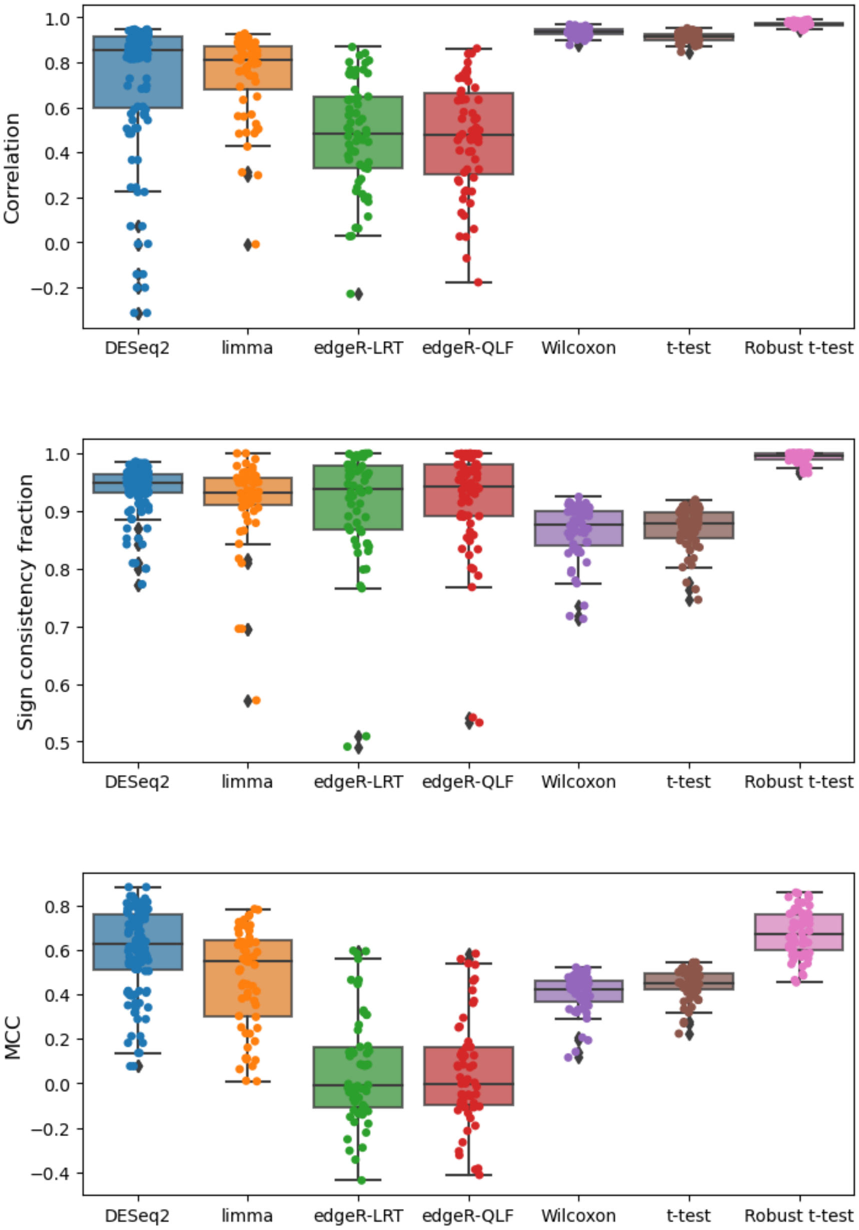

Figure S10: Consistency of DEGs associated with systemic lupus erythematosus (SLE) in nine cell types across random two-way splits of the Perez et al. dataset. For each split, discovery/validation pairings were assessed using the correlation between estimated effect sizes, concordance in effect direction (sign), and the Matthews correlation coefficient (MCC). Shown are the distributions of these performance metrics across ten random two-way splits.

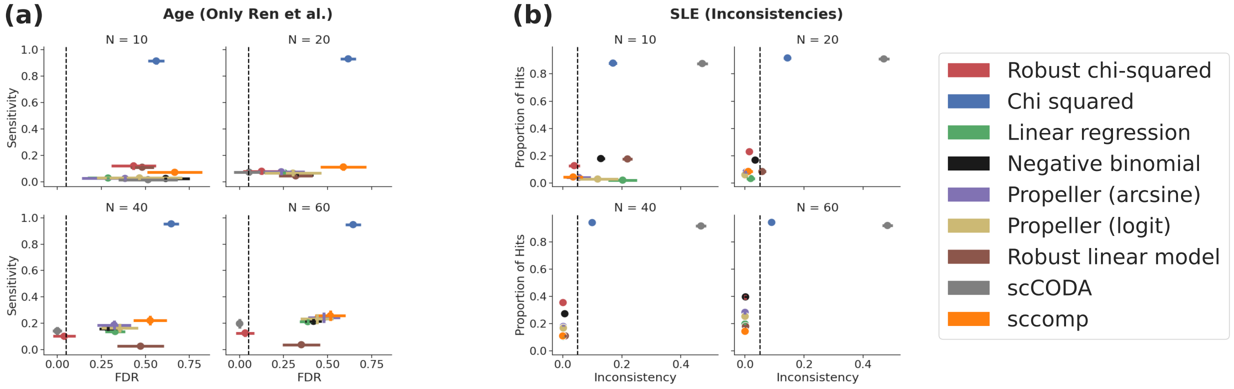

Figure S11: Benchmarking replicability in differential composition analysis. (a) Performance in identifying age-associated changes in peripheral blood cell composition in the Ren et al. dataset. (b) Performance in identifying SLE-associated changes in peripheral blood cell composition, with the $x$-axis showing each method's inconsistency across random data batches and the $y$-axis showing normalized discovery rates (number of differential composition hits divided by the maximum across methods at that sample size).

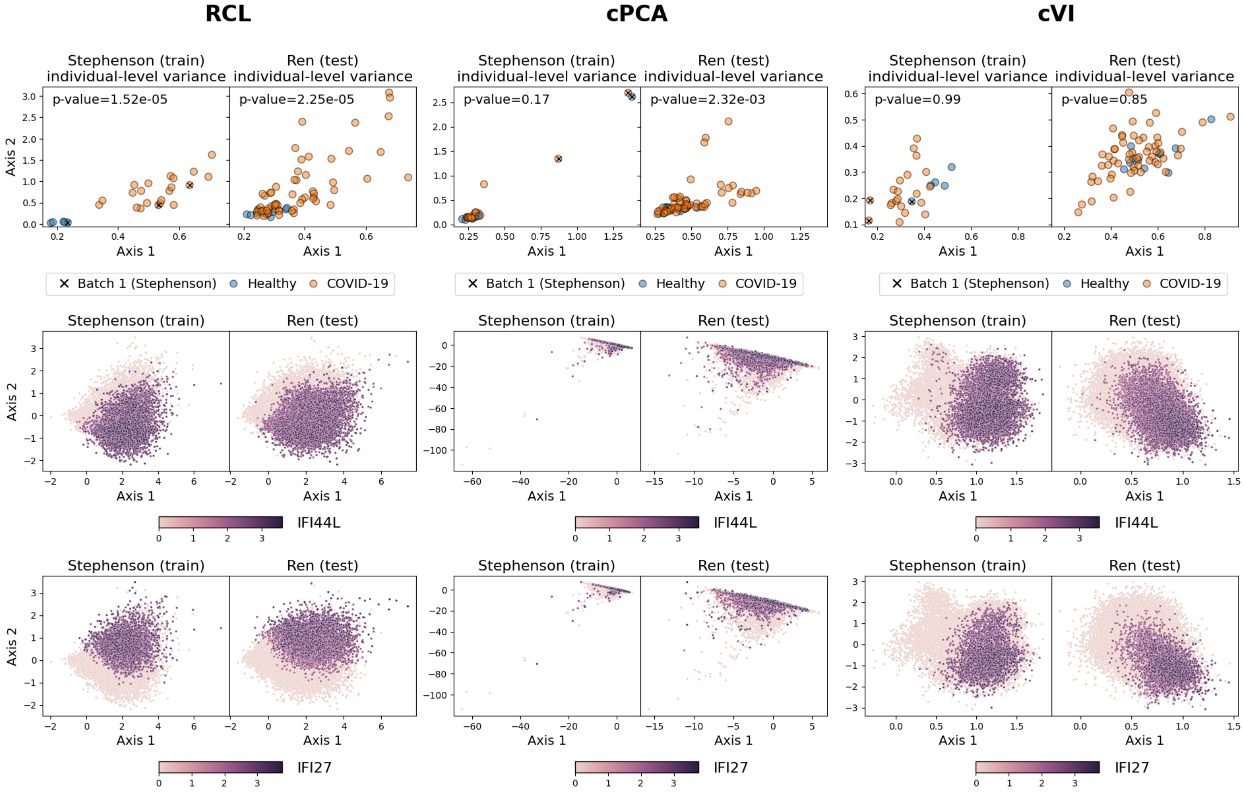

Figure S12: $CD8^+$ terminal effector T cells: contrastive models for COVID-19 trained on the Stephenson data and replicated in the Ren data. Top: individual-level variance of the cell embeddings along the two learned axes, by group (COVID-19 vs. healthy) and model (columns); each point represents one study subject; p-values were calculated using the Wilcoxon rank-sum test. Bottom: single-cell embeddings for the same models, colored by expression of *IFI44L* and *IFI27*.

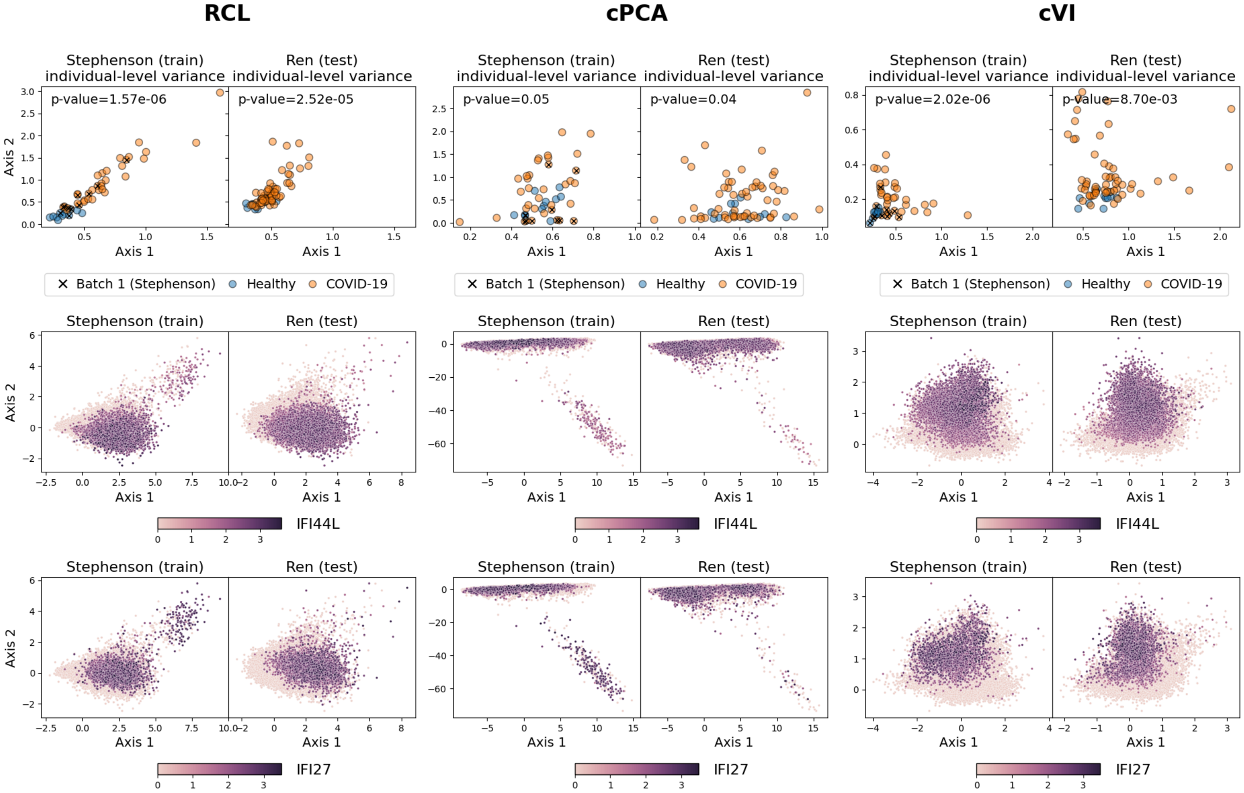

Figure S13: NK T cells: contrastive models for COVID-19 trained on the Stephenson data and replicated in the Ren data. Top: individual-level variance of the cell embeddings along the two learned axes, by group (COVID-19 vs. healthy) and model (columns); each point represents one study subject; p-values were calculated using the Wilcoxon rank-sum test. Bottom: single-cell embeddings for the same models, colored by expression of *IFI44L* and *IFI27*.

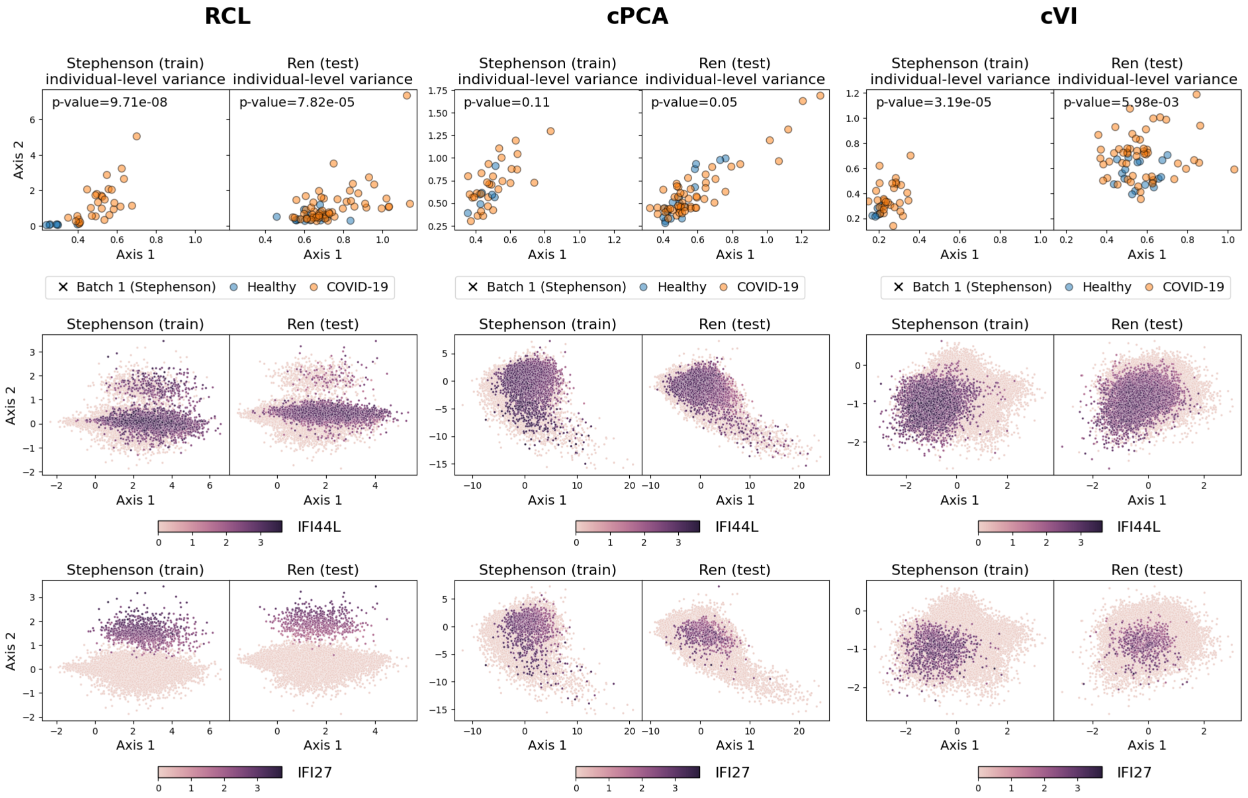

Figure S14: Naive CD4$^{+}$ T cells: contrastive models for COVID-19 trained on the Stephenson data and replicated in the Ren data. Top: individual-level variance of the cell embeddings along the two learned axes, by group (COVID-19 vs. healthy) and model (columns); each point represents one study subject; p-values were calculated using the Wilcoxon rank-sum test. Bottom: single-cell embeddings for the same models, colored by expression of *IFI44L* and *IFI27*.

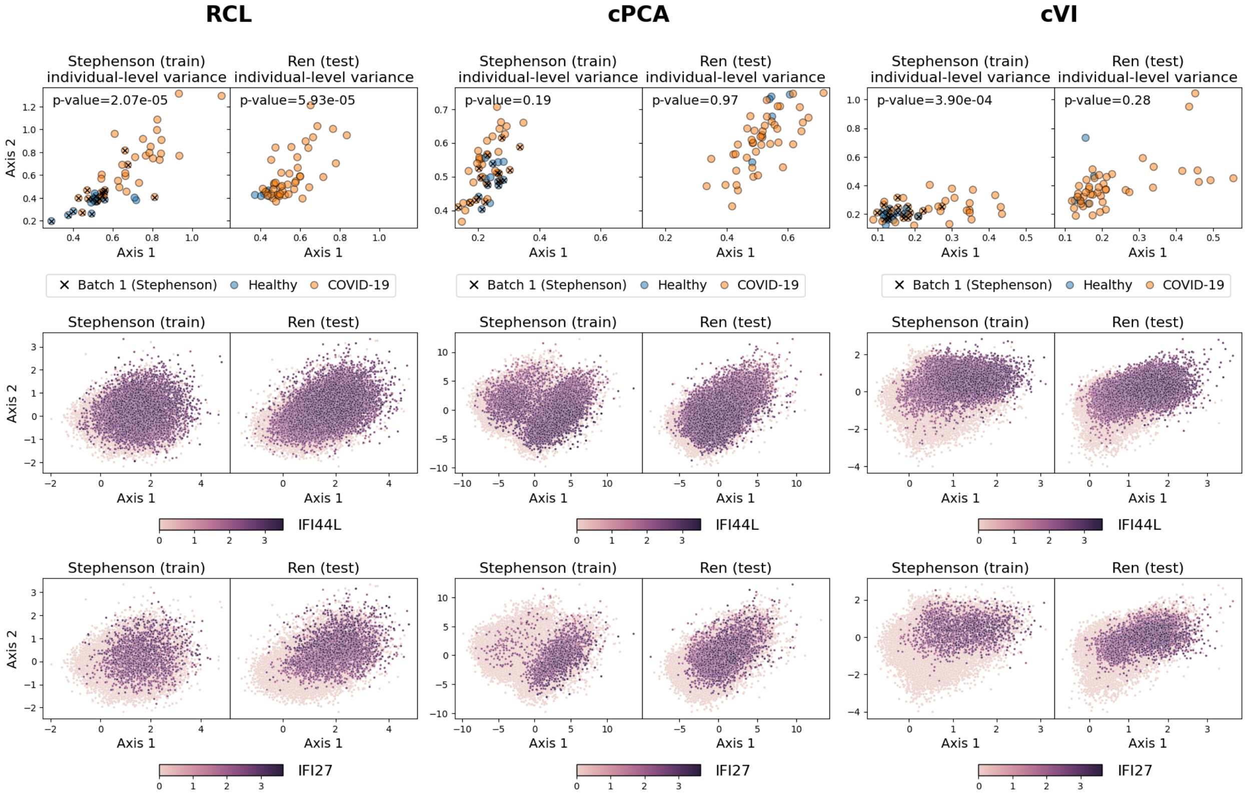

Figure S15: CD4$^+$ central memory T cells: contrastive models for COVID-19 trained on the Stephenson data and replicated in the Ren data. Top: individual-level variance of the cell embeddings along the two learned axes, by group (COVID-19 vs. healthy) and model (columns); each point represents one study subject; p-values were calculated using the Wilcoxon rank-sum test. Bottom: single-cell embeddings for the same models, colored by expression of *IFI44L* and *IFI27*.

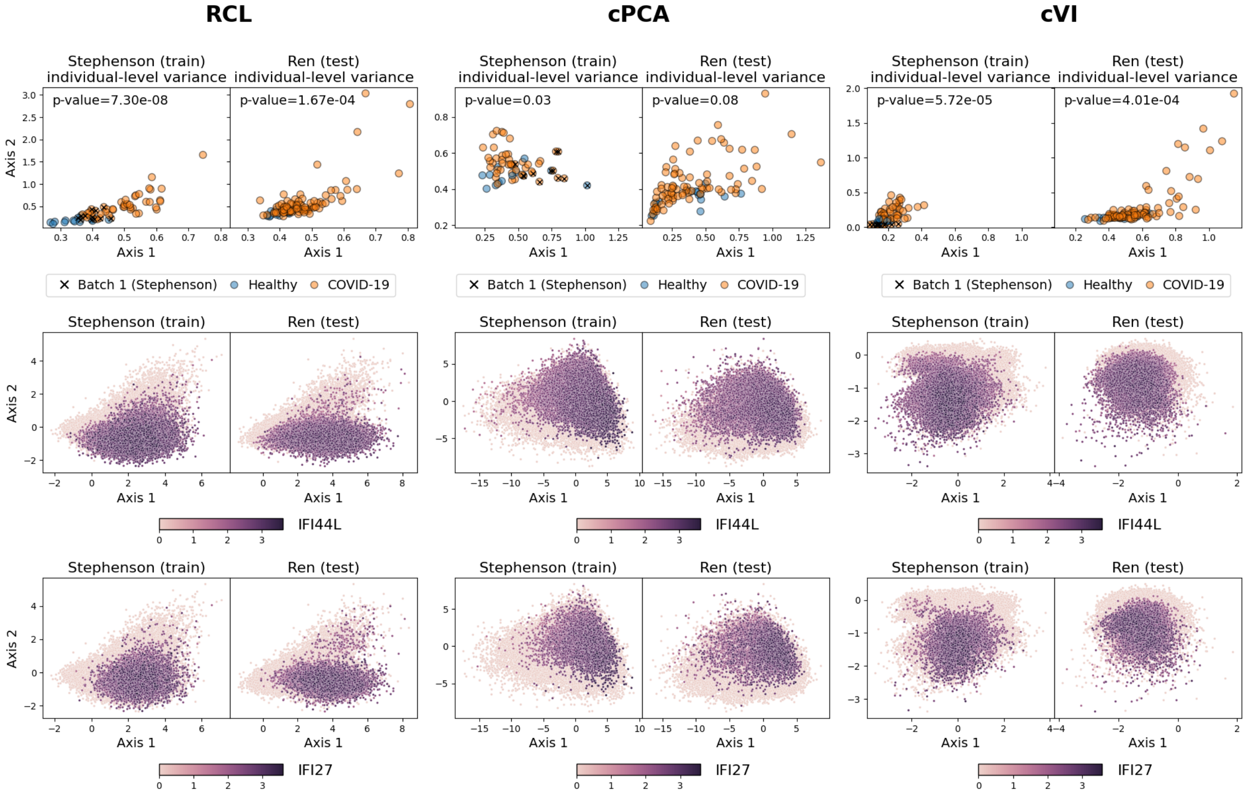

Figure S16: CD16-high NK cells: contrastive models for COVID-19 trained on the Stephenson data and replicated in the Ren data. Top: individual-level variance of the cell embeddings along the two learned axes, by group (COVID-19 vs. healthy) and model (columns); each point represents one study subject; p-values were calculated using the Wilcoxon rank-sum test. Bottom: single-cell embeddings for the same models, colored by expression of *IFI44L* and *IFI27*.

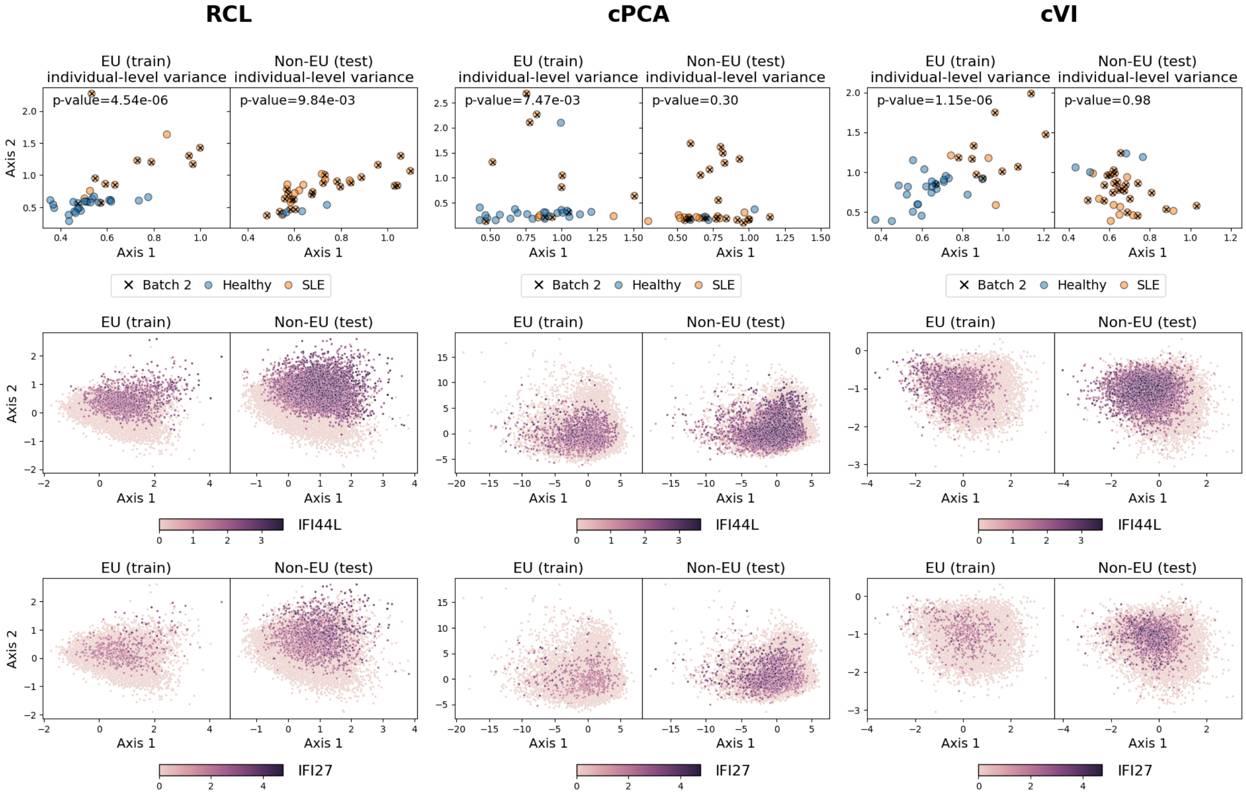

Figure S17: Naive CD8$^+$ T cells: contrastive models for SLE trained on European individuals from the Perez data and replicated in non-European individuals. Top: individual-level variance of the cell embeddings along the two learned axes, by group (SLE vs. healthy) and model (columns); each point represents one study subject; p-values were calculated using the Wilcoxon rank-sum test. Bottom: single-cell embeddings for the same models, colored by expression of *IFI44L* and *IFI27*.

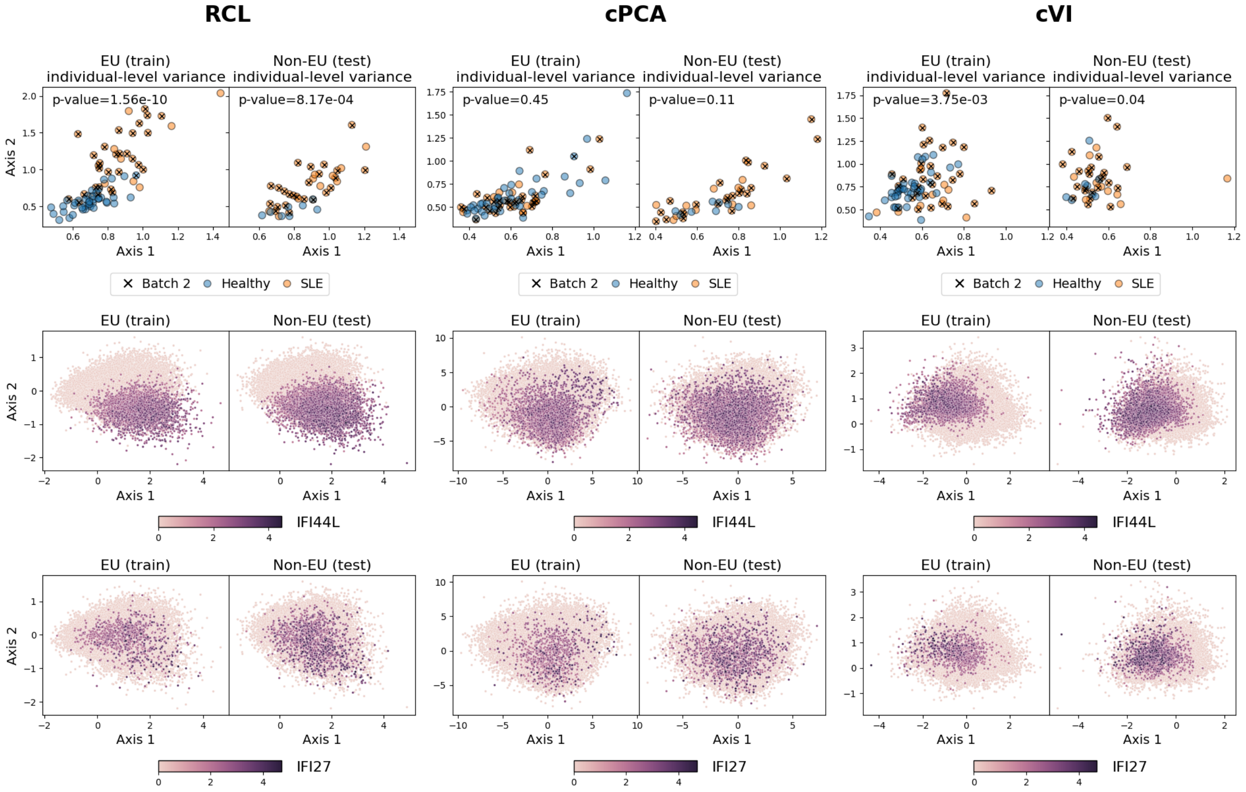

Figure S18: CD16-high NK cells: contrastive models for SLE trained on European individuals from the Perez data and replicated in non-European individuals. Top: individual-level variance of the cell embeddings along the two learned axes, by group (SLE vs. healthy) and model (columns); each point represents one study subject; p-values were calculated using the Wilcoxon rank-sum test. Bottom: single-cell embeddings for the same models, colored by expression of *IFI44L* and *IFI27*.

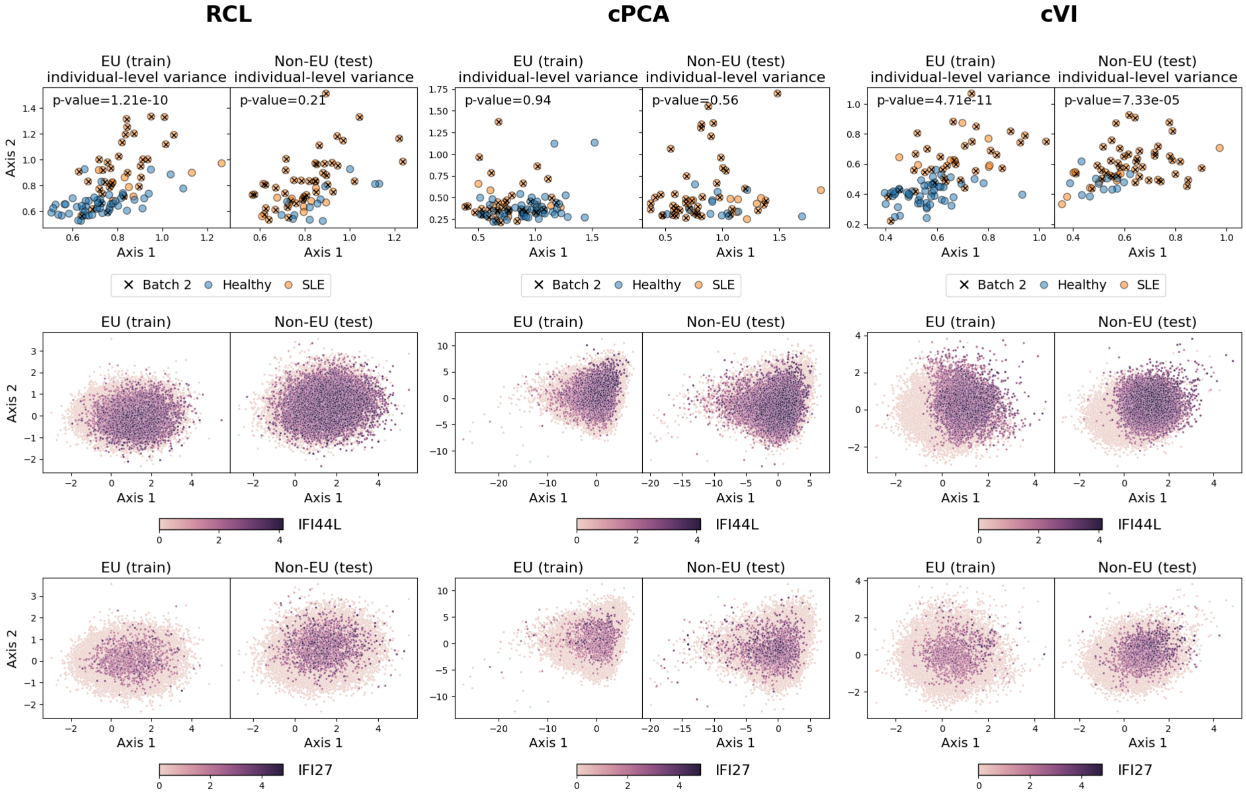

Figure S19: Naive B cells: contrastive models for SLE trained on European individuals from the Perez data and replicated in non-European individuals. Top: individual-level variance of the cell embeddings along the two learned axes, by group (SLE vs. healthy) and model (columns); each point represents one study subject; p-values were calculated using the Wilcoxon rank-sum test. Bottom: single-cell embeddings for the same models, colored by expression of *IFI44L* and *IFI27*.

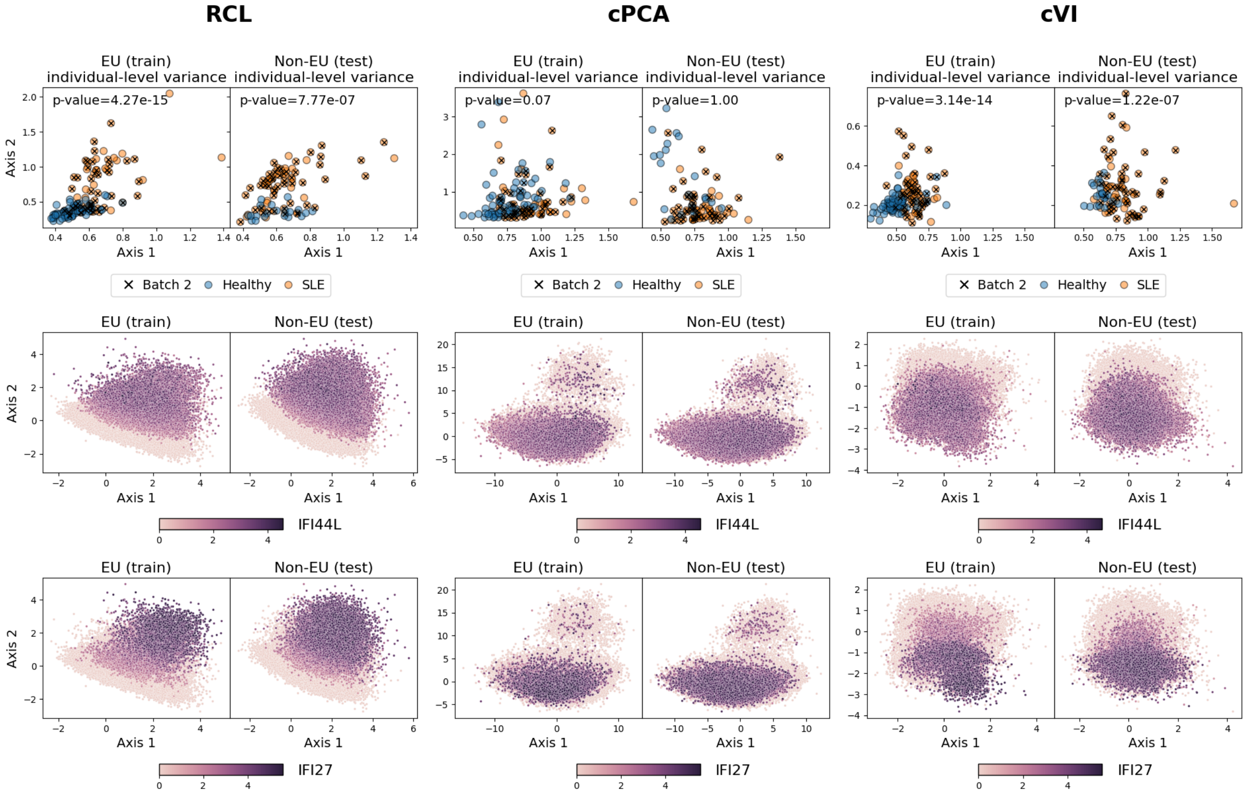

Figure S20: CD14 monocytes: contrastive models for SLE trained on European individuals from the Perez data and replicated in non-European individuals. Top: individual-level variance of the cell embeddings along the two learned axes, by group (SLE vs. healthy) and model (columns); each point represents one study subject; p-values were calculated using the Wilcoxon rank-sum test. Bottom: single-cell embeddings for the same models, colored by expression of *IFI44L* and *IFI27*.

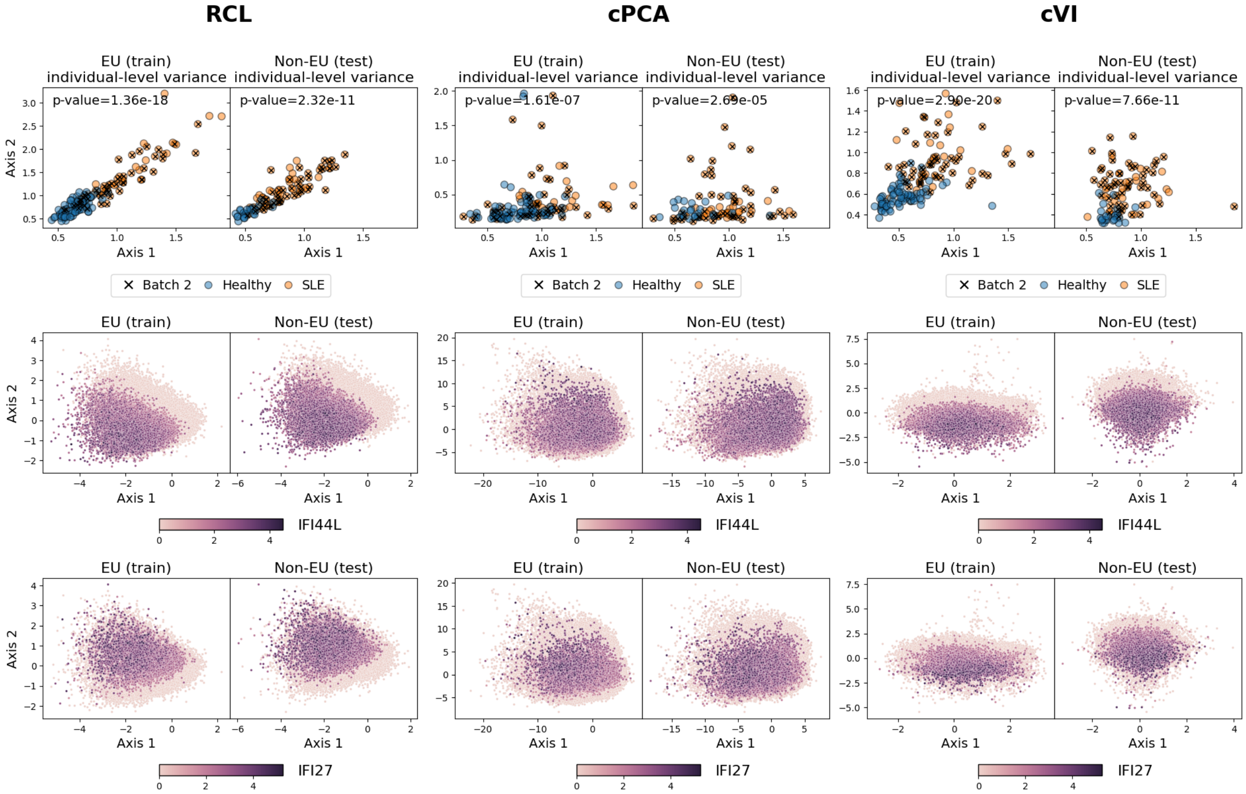

Figure S21: Naive $CD4^+$ T cells: contrastive models for SLE trained on European individuals from the Perez data and replicated in non-European individuals. Top: individual-level variance of the cell embeddings along the two learned axes, by group (SLE vs. healthy) and model (columns); each point represents one study subject; p-values were calculated using the Wilcoxon rank-sum test. Bottom: single-cell embeddings for the same models, colored by expression of *IFI44L* and *IFI27*.

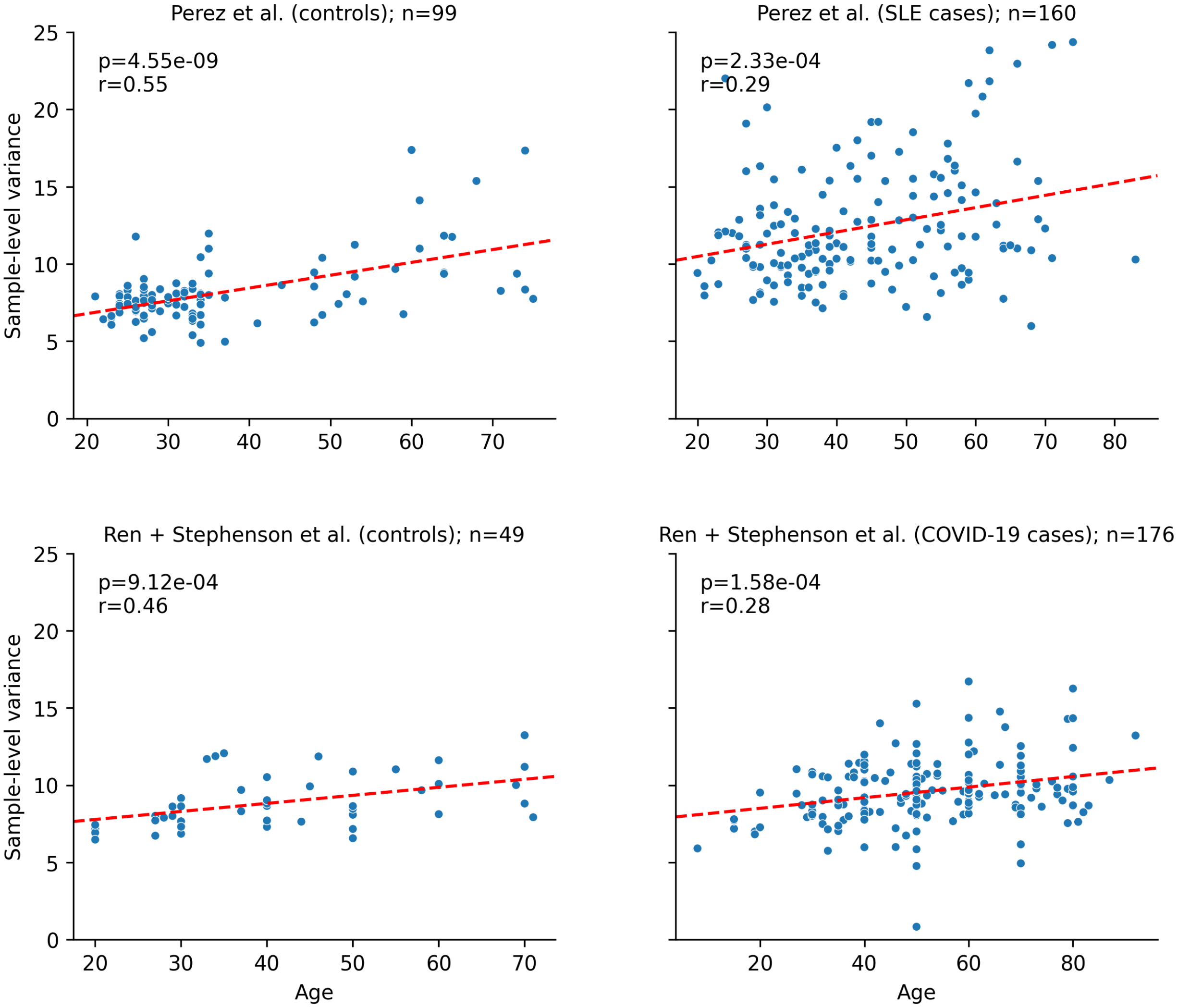

Figure S22: Sample-level variance of the RCL components as a function of age, stratified by disease status. Top: SLE cases and healthy controls from the Perez et al. dataset, analyzed separately. Bottom: COVID-19 cases and healthy controls, analyzed separately after pooling the Ren et al. and Stephenson et al. datasets to increase statistical power.

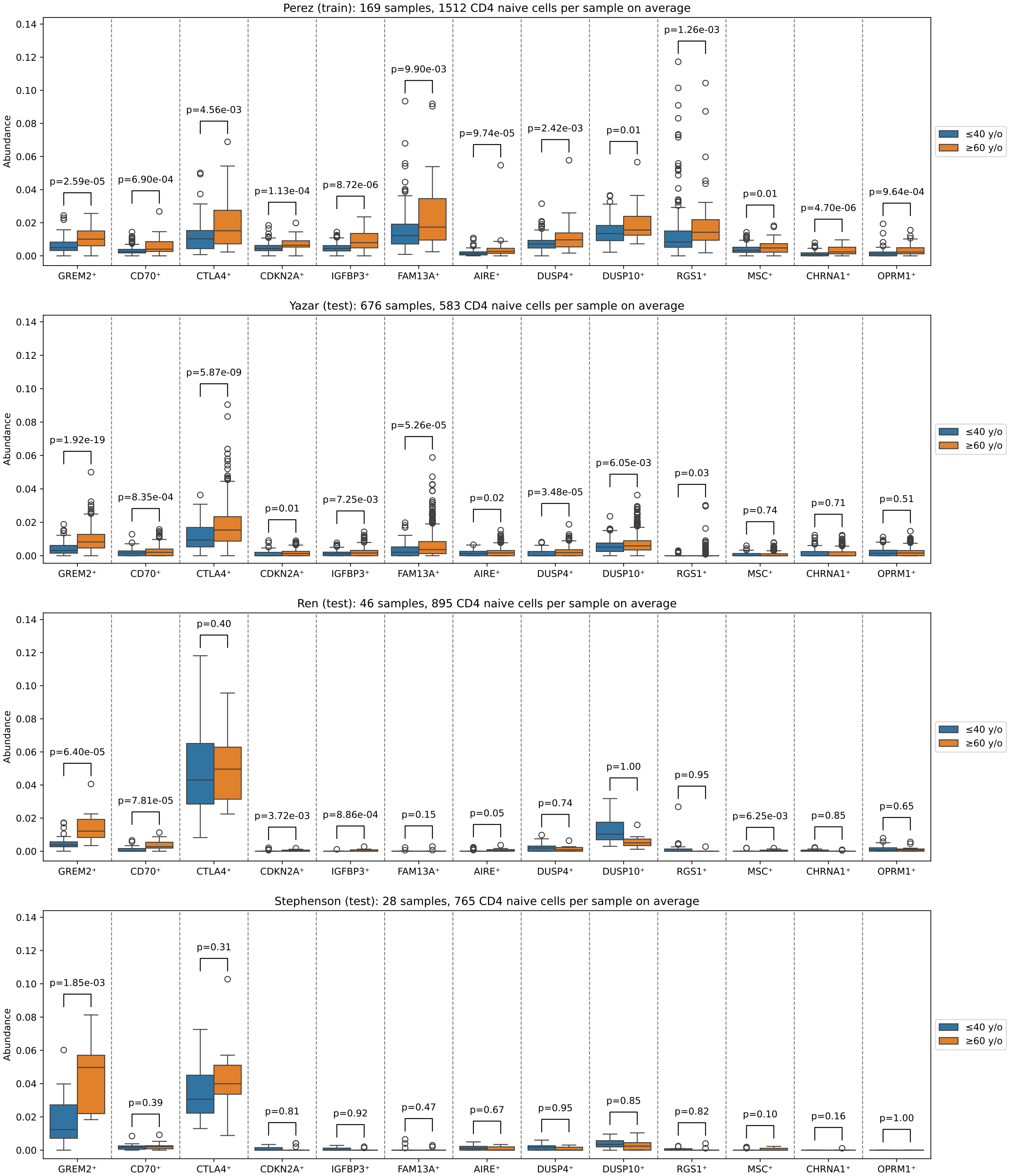

Figure S23: Fraction of $CD4^+$ naive T cells assigned to each of 13 clusters enriched with age, stratified by age group across four independent PBMC datasets.

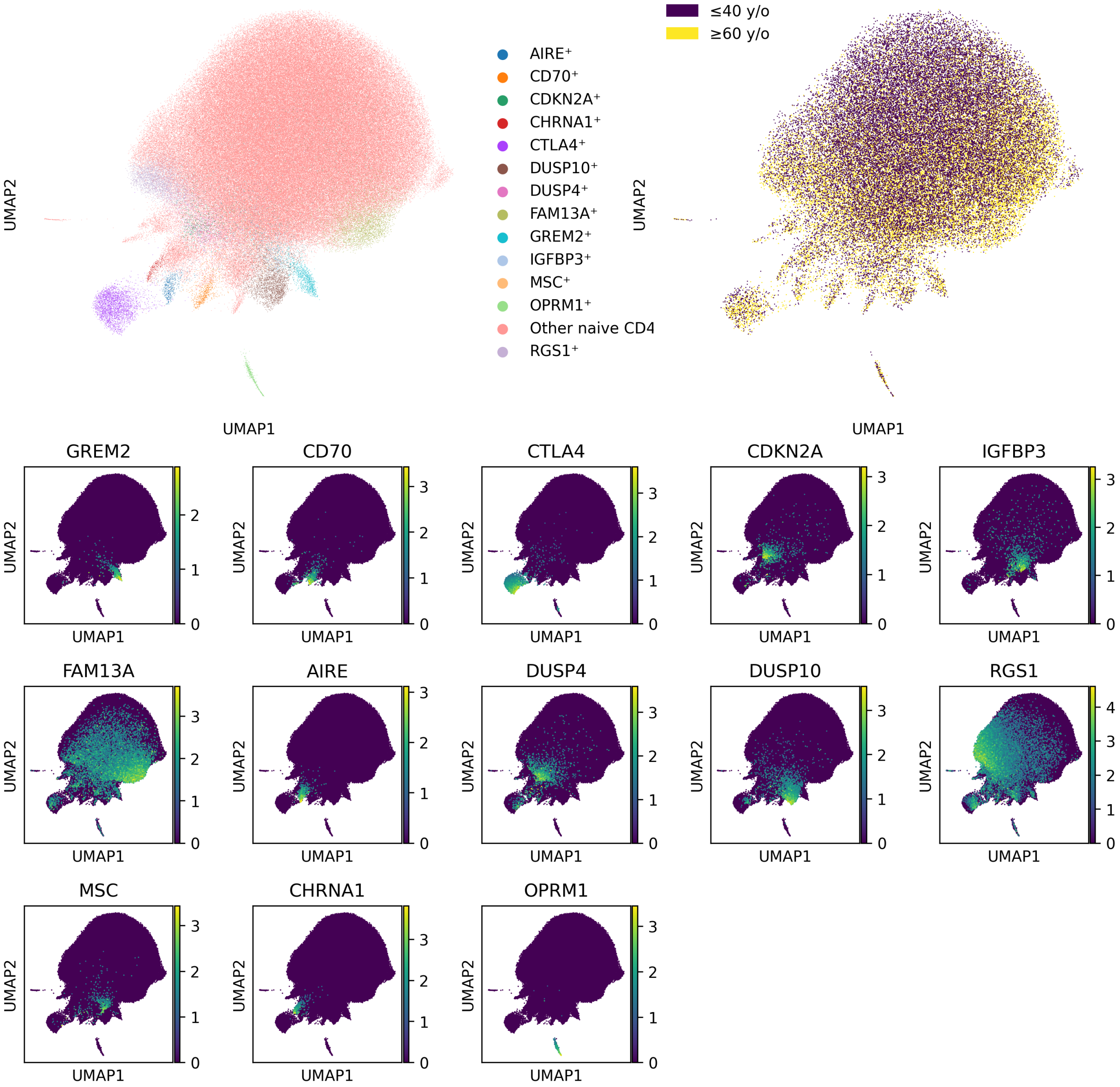

Figure S24: UMAP visualization of the RCL representation for $CD4^+$ naive T cells in the Perez discovery dataset, with 13 age-enriched clusters highlighted.

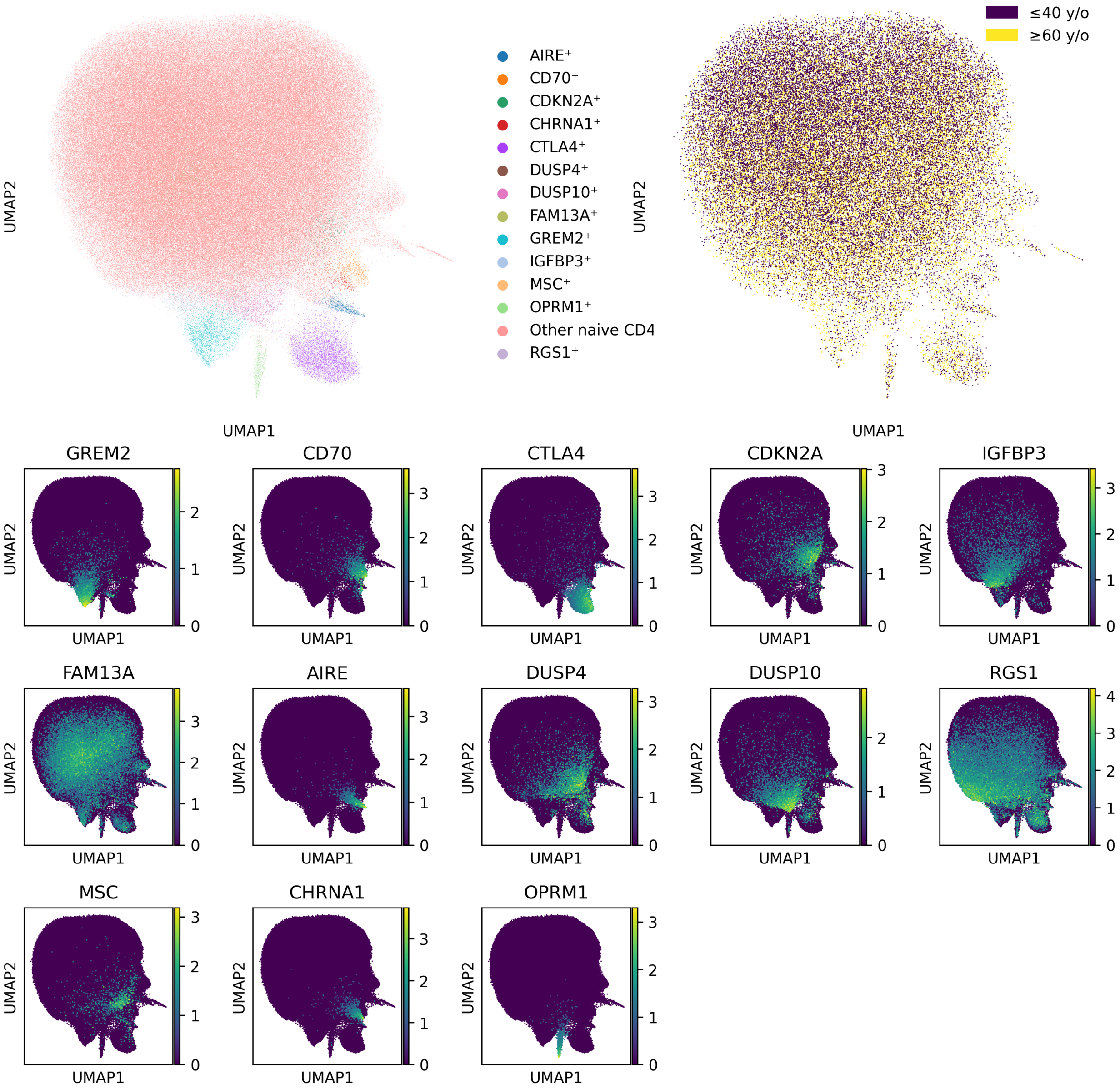

Figure S25: UMAP of the RCL representation for $CD4^+$ naive T cells in the Yazar dataset, highlighting the 13 age-enriched clusters identified in the Perez dataset.

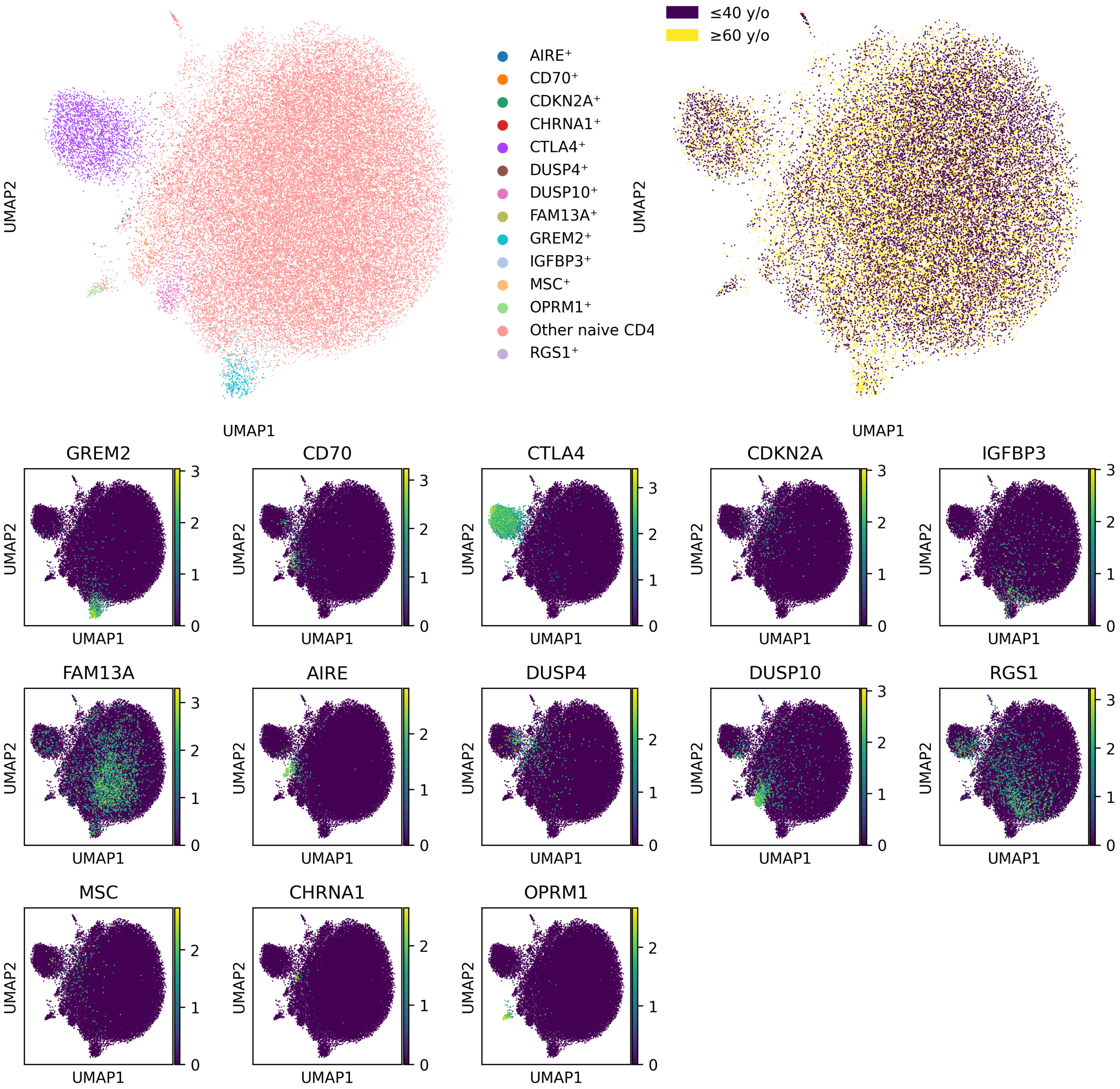

Figure S26: UMAP of the RCL representation for CD4$^+$ naive T cells in the Ren dataset, highlighting the 13 age-enriched clusters identified in the Perez dataset.

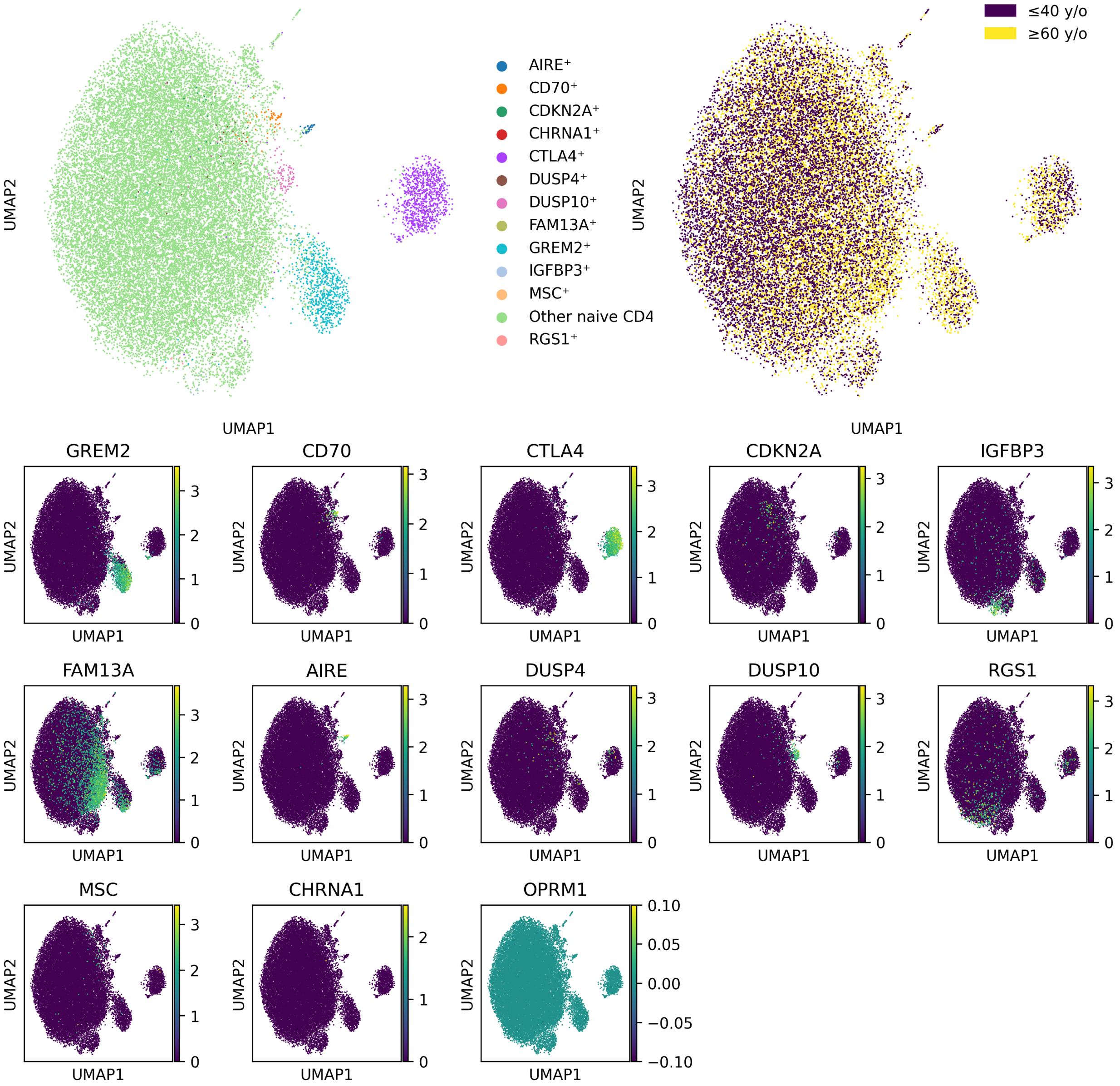

Figure S27: UMAP of the RCL representation for CD4$^+$ naive T cells in the Stephenson dataset, highlighting the 13 age-enriched clusters identified in the Perez dataset.

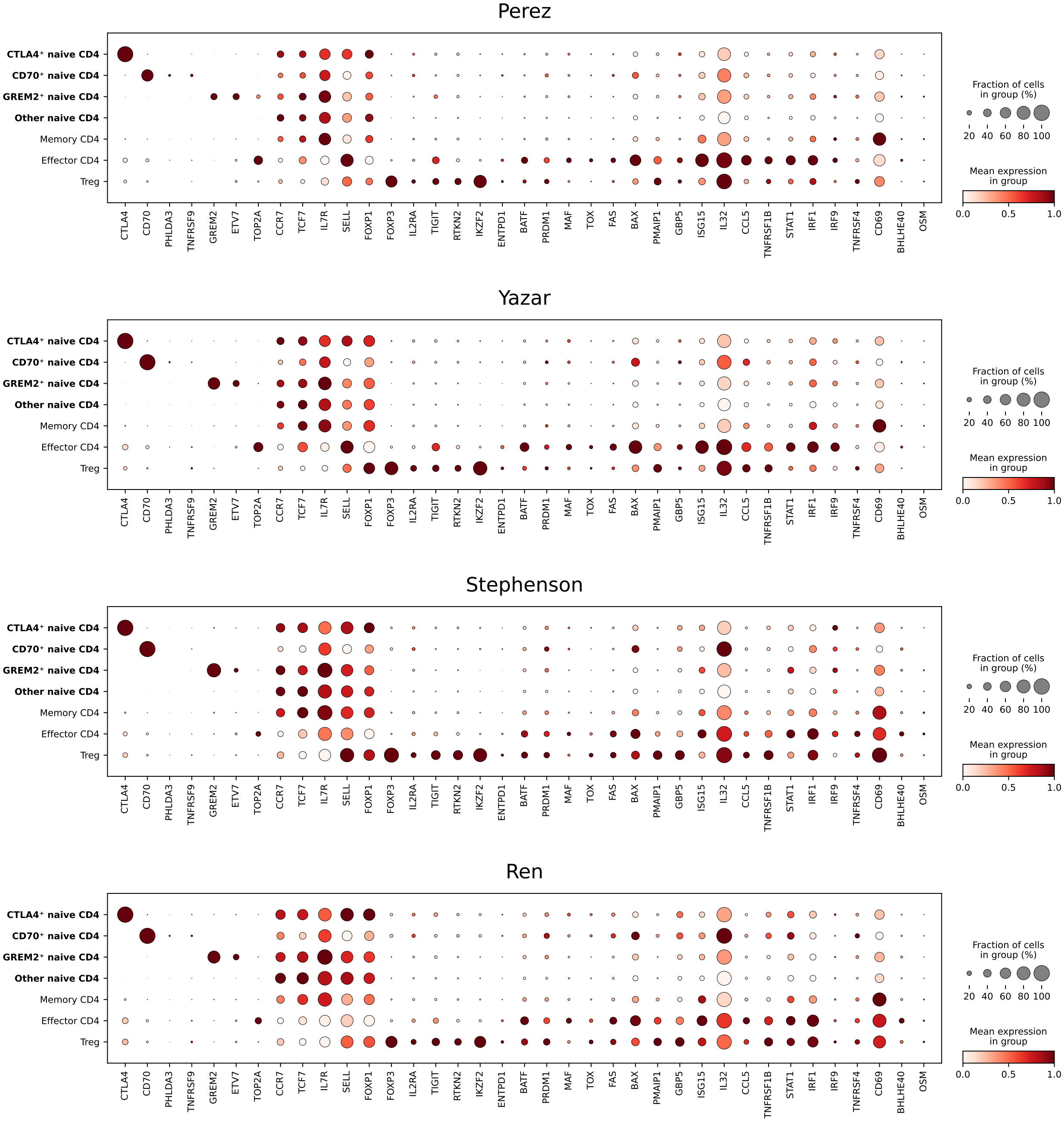

Figure S28: Expression patterns of the CTLA4$^+$, CD70$^+$, and GREM2$^+$ clusters, compared with other naive CD4 T cells and with antigen-experienced CD4 T cell populations, shown separately for each of the four PBMC datasets analyzed. Dot size indicates the fraction of cells expressing each gene; color indicates mean expression, scaled to the maximum across groups.

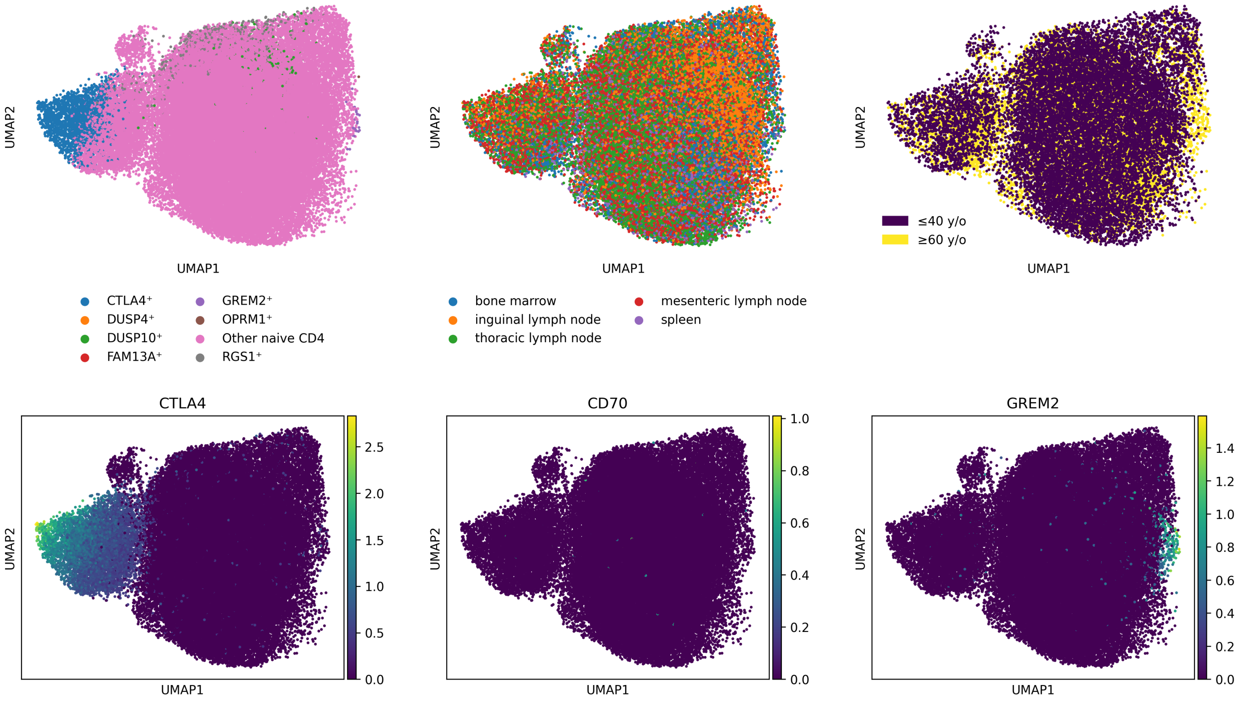

Figure S29: UMAP of the RCL representation for $CD4^+$ naive T cells in the Wells dataset, highlighting the $CTLA4^+$, $CD70^+$, and $GREM2^+$ clusters identified in the Perez dataset.

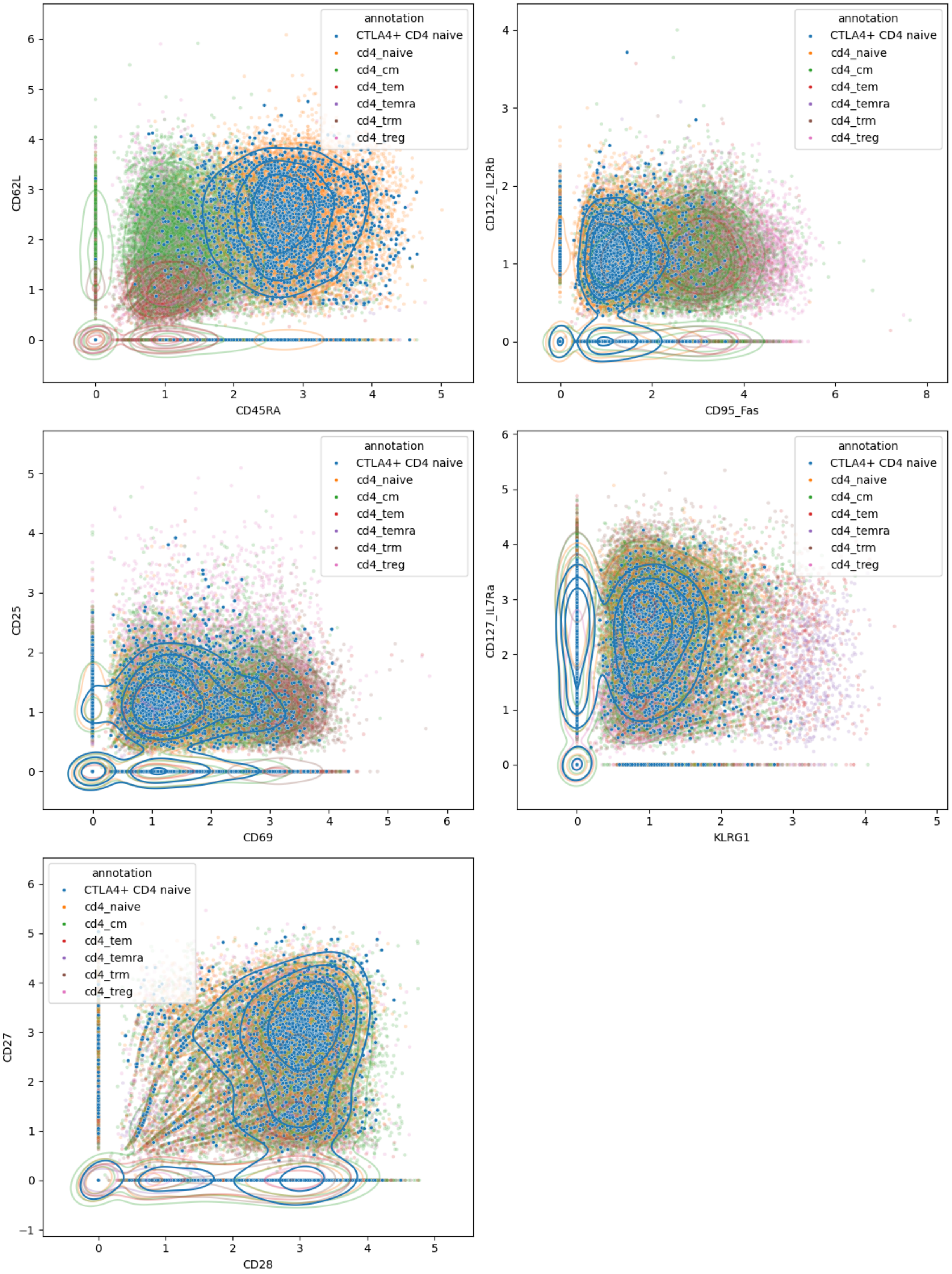

Figure S30: Expression of T lineage-defining surface proteins in $CTLA4^+$ versus $CTLA4^-$ naive T cells and other $CD4^+$ subsets (Wells dataset; all cells of the $CTLA4^+$ cluster and 50,000 randomly sampled other cells shown).

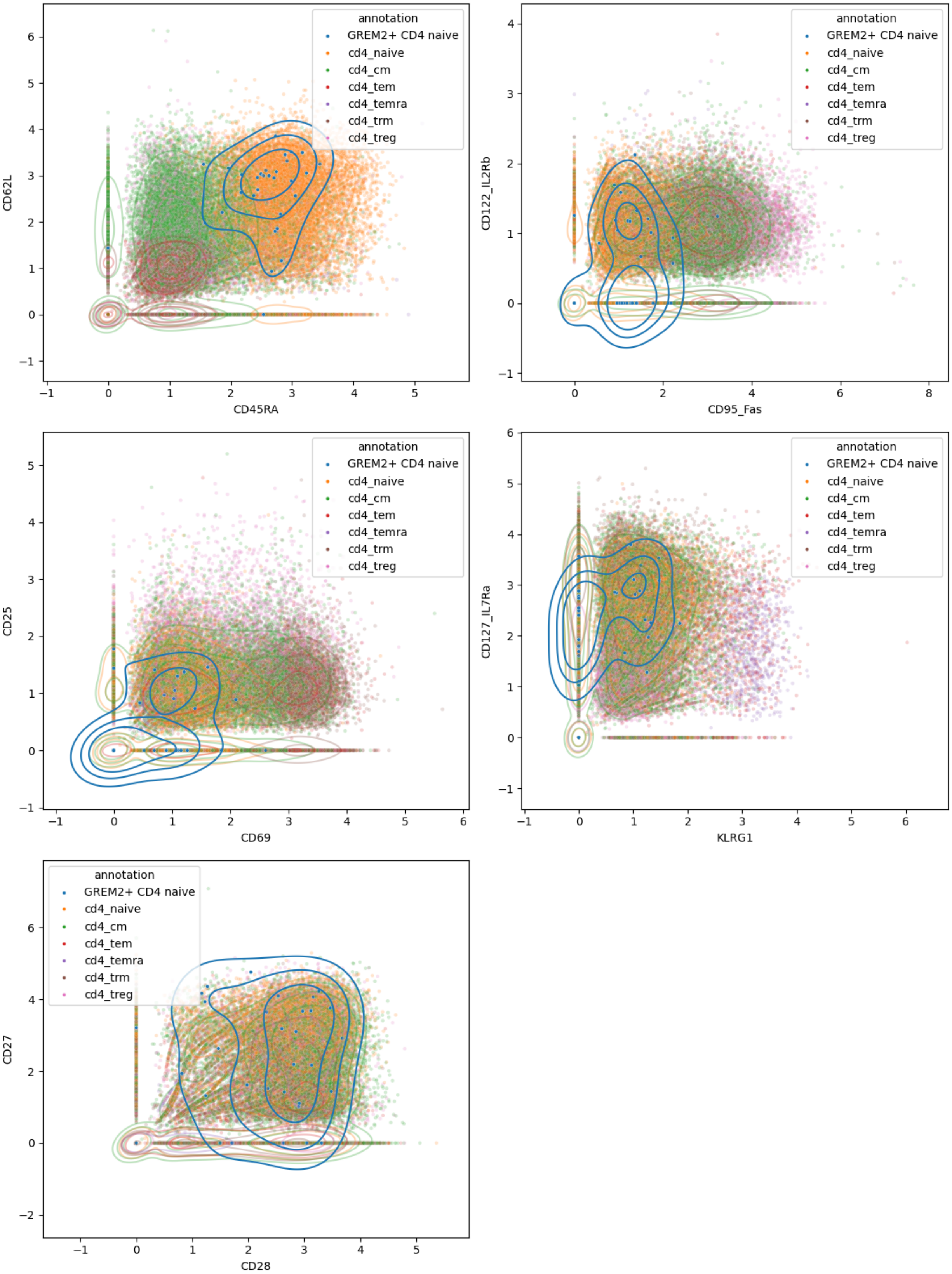

Figure S31: Expression of T lineage-defining surface proteins in $GREM2^+$ versus $GREM2^-$ naive T cells and other $CD4^+$ subsets (Wells dataset; all cells of the $CTLA4^+$ cluster and 50,000 randomly sampled other cells shown).

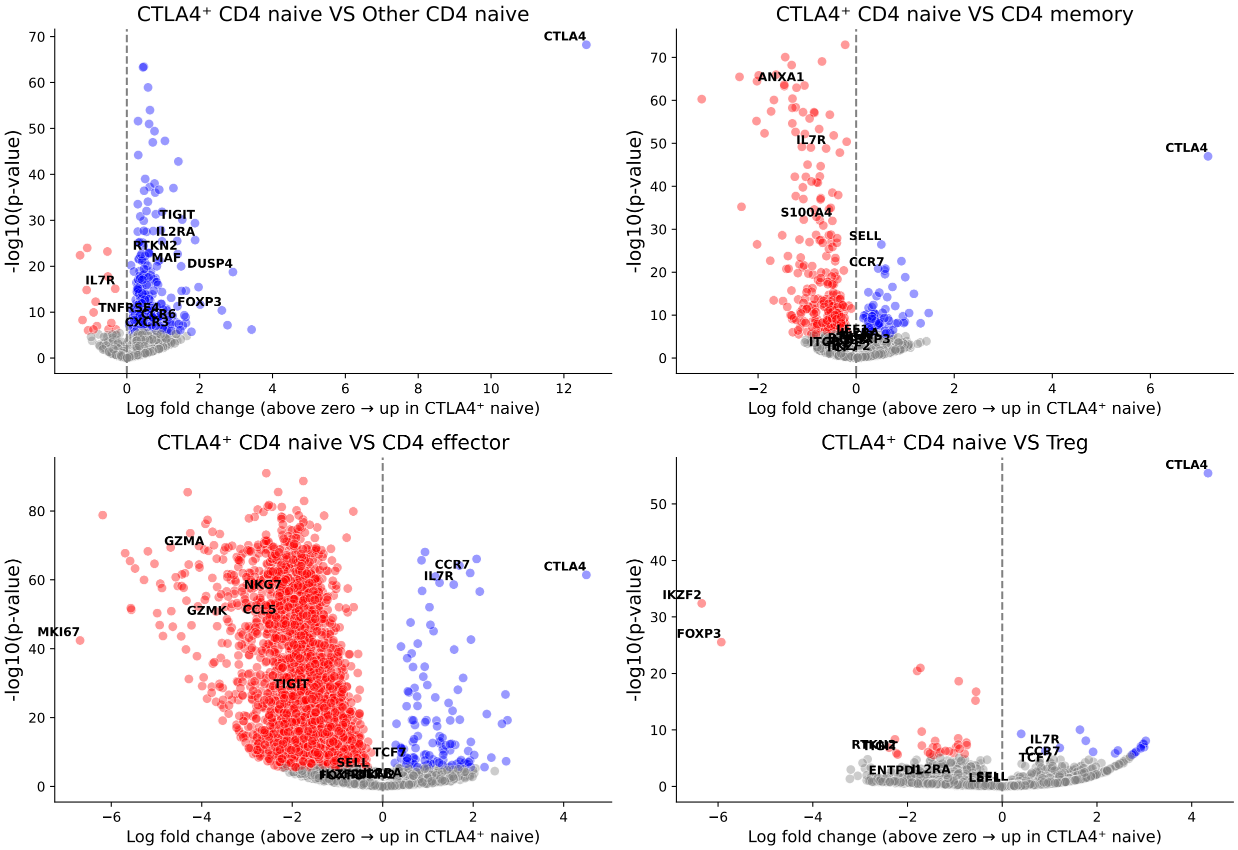

Figure S32: Differential expression in the Perez dataset between the $CTLA4^+$ naive CD4 cells and the remaining naive $CD4^+$ T cells (reference comparison), central memory CD4, effector CD4, and Tregs. Positive LFCs indicate higher expression in the $CTLA4^+$ naive cluster. Colored points passed a Bonferroni-corrected p-value of 0.05; p-values below 1e-60 are truncated for visualization.

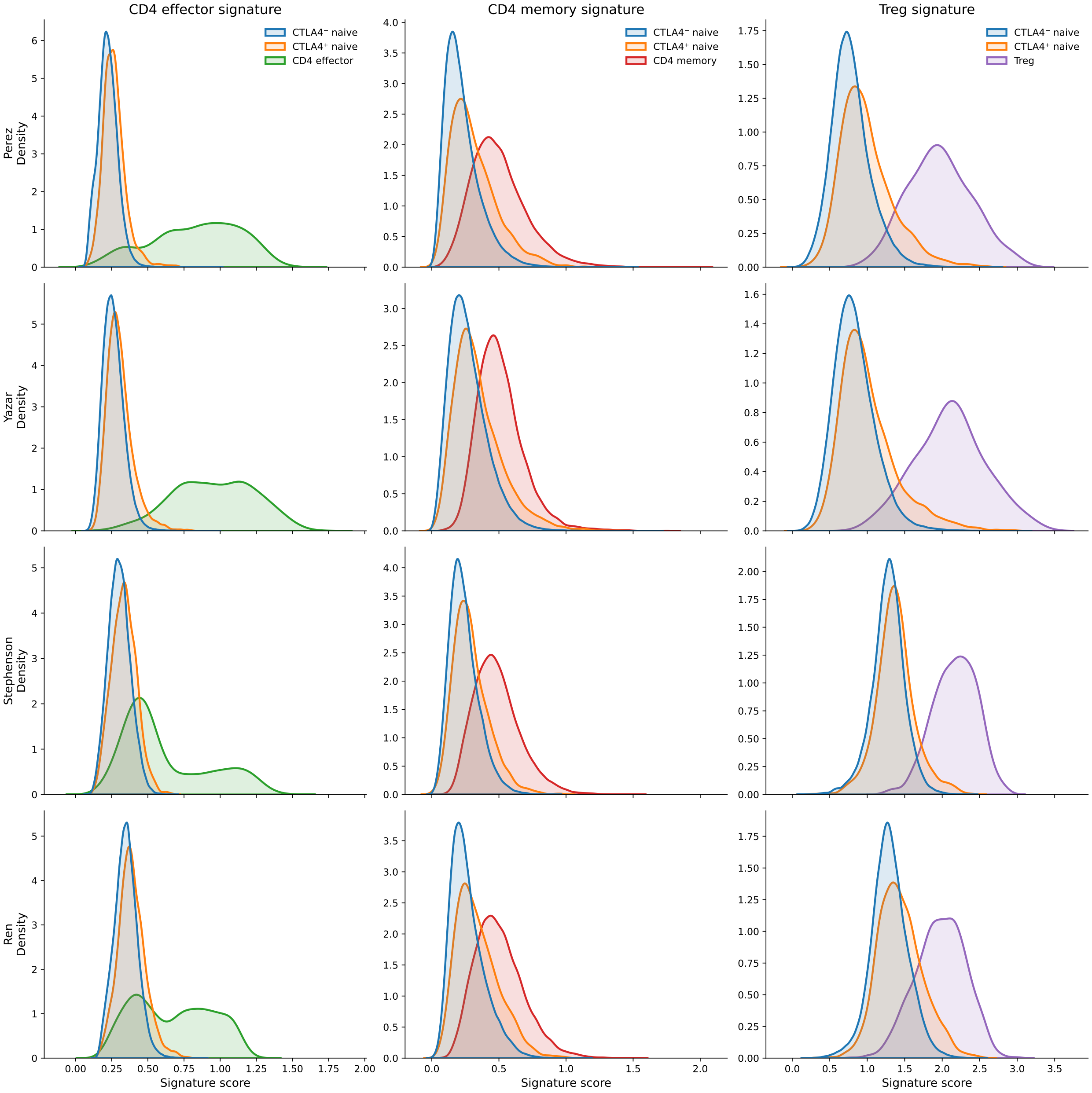

Figure S33: Cell-level scores for the effector CD4, memory CD4, and Treg signatures (columns), each defined in the Perez dataset as the genes upregulated in that compartment relative to all other $CD4^+$ T cells (Bonferroni-corrected p-value of 0.05, LFC $\geq 1$) and applied unchanged to the discovery dataset and three test datasets (rows). Scores are the mean expression across the signature genes, after scaling each gene to unit variance.

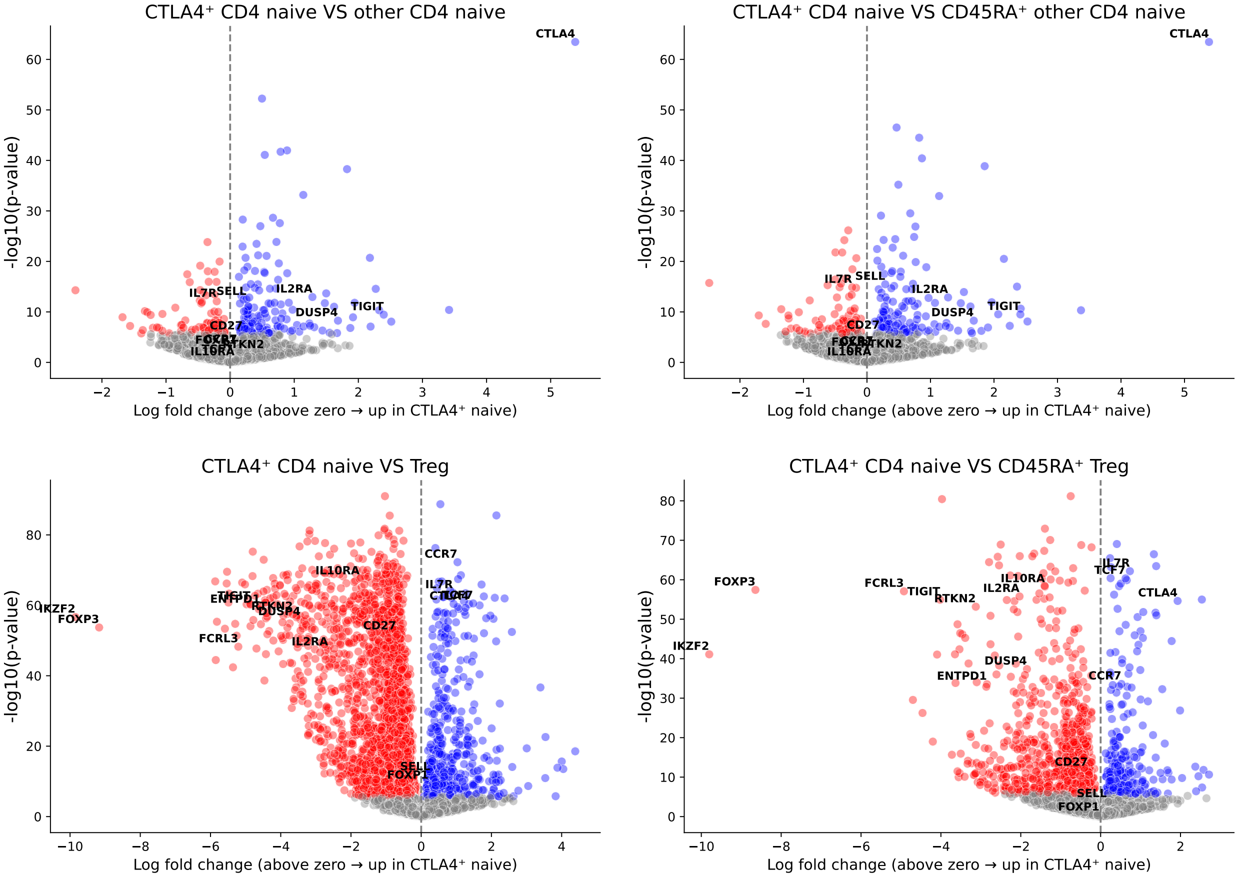

Figure S34: Differential expression in the Wells dataset between the $CTLA4^+$ naive CD4 cluster and other naive $CD4^+$ T cells (top) or Tregs (bottom), using all cells of the compared population (left) or only its $CD45RA^+$ cells (right; gated by a two-component Gaussian mixture on the CITE-seq CD45RA protein). Positive log fold changes (LFCs) indicate higher expression in the $CTLA4^+$ naive cluster. Colored points passed a Bonferroni-corrected p-value of 0.05 and $|LFC| > 0.25$; p-values below 1e-60 are truncated for visualization.

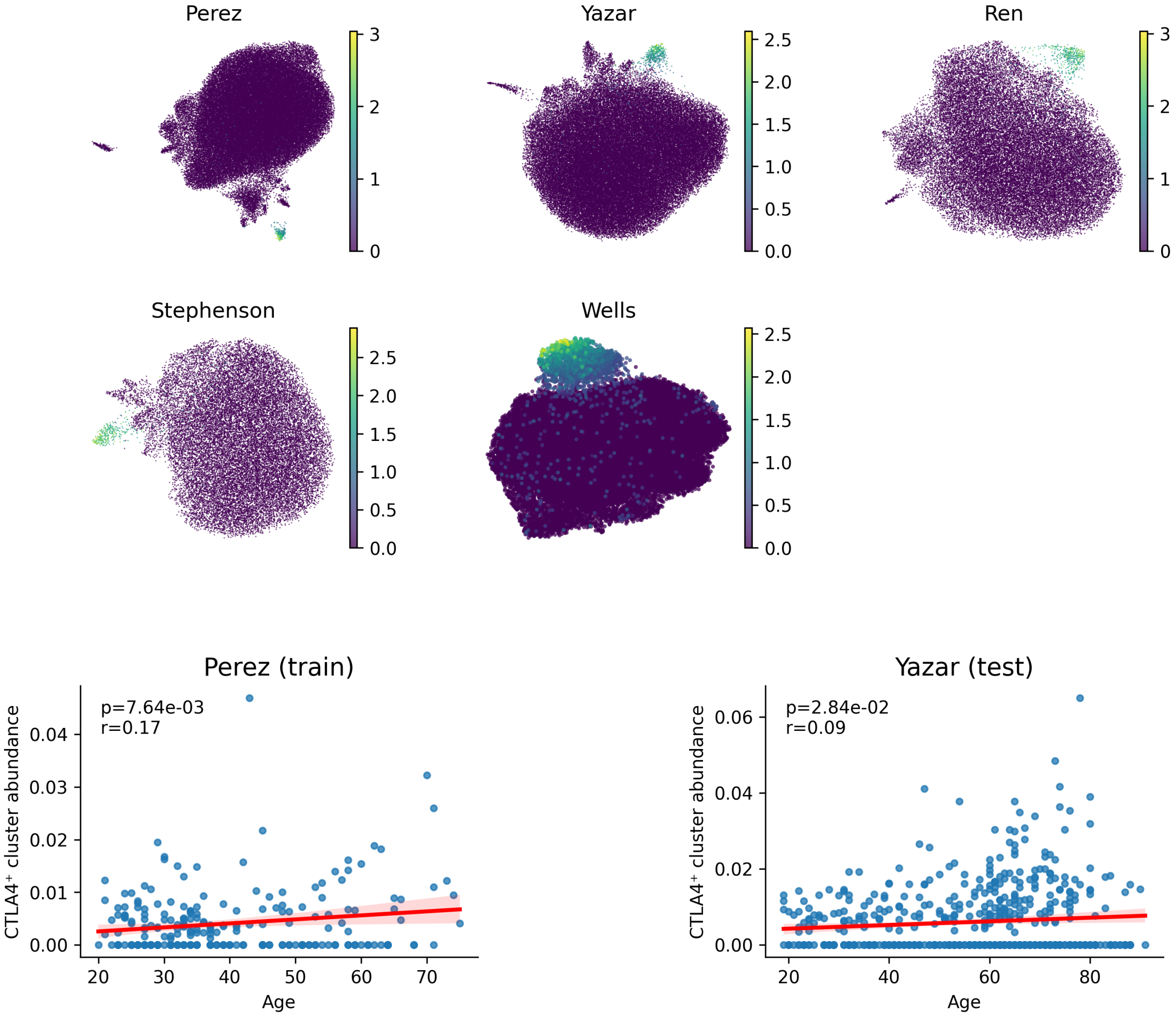

Figure S35: Top: naive CD8$^+$ T cells from five datasets, projected onto the contrastive space learned from naive CD4$^+$ T cells and colored by CTLA4 expression. Bottom: fraction of the CTLA4$^+$ cluster within the naive CD8$^+$ compartment as a function of age in the Perez and Yazar datasets; each point is one sample with at least 50 naive CD8$^+$ T cells, and the p-values and lines are based on linear regression.

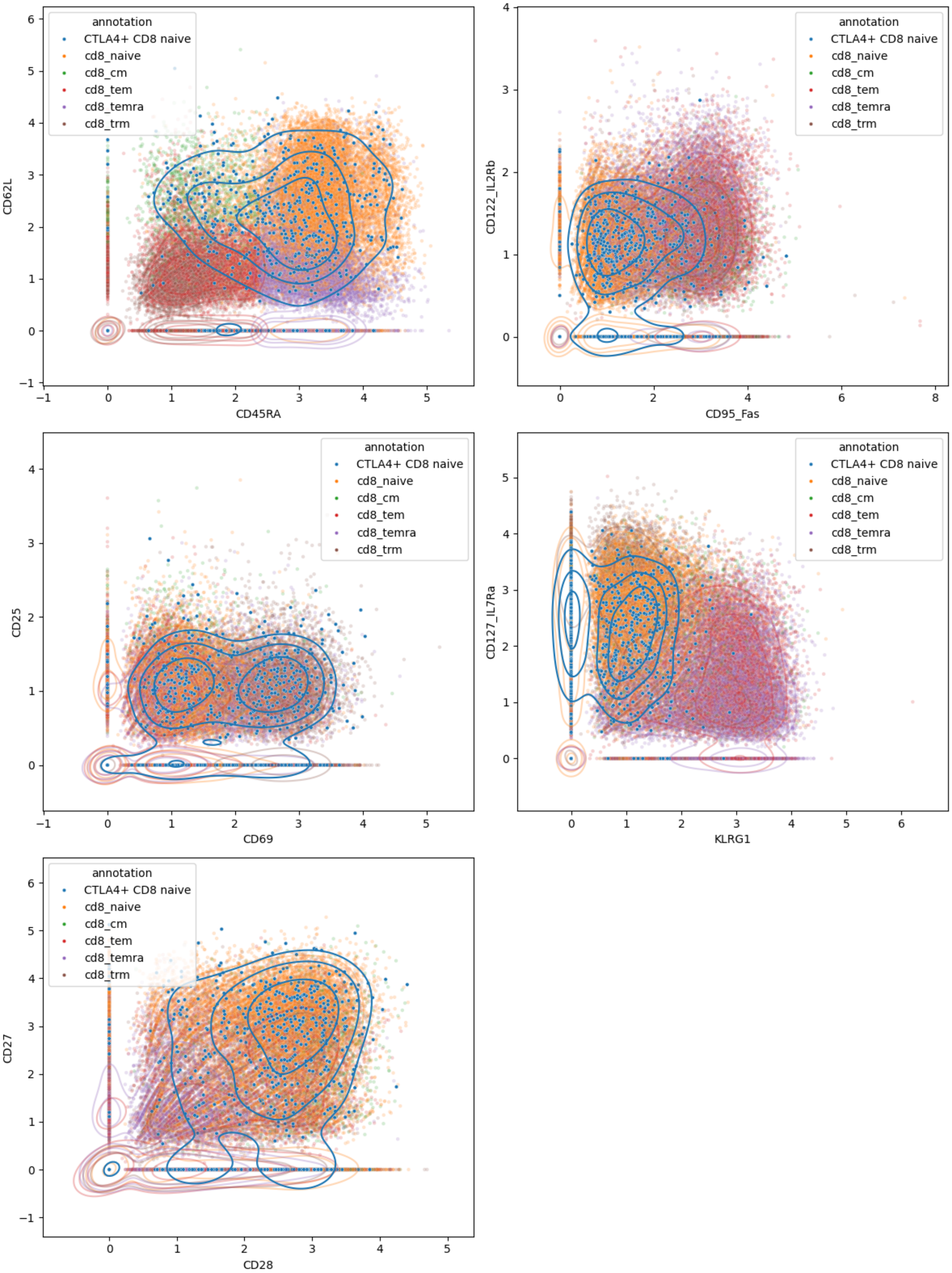

Figure S36: Expression of T lineage-defining surface proteins in $CTLA4^+$ versus $CTLA4^-$ naive T cells and other $CD8^+$ subsets (Wells dataset; all cells of the $CTLA4^+$ cluster and 50,000 randomly sampled other cells shown).

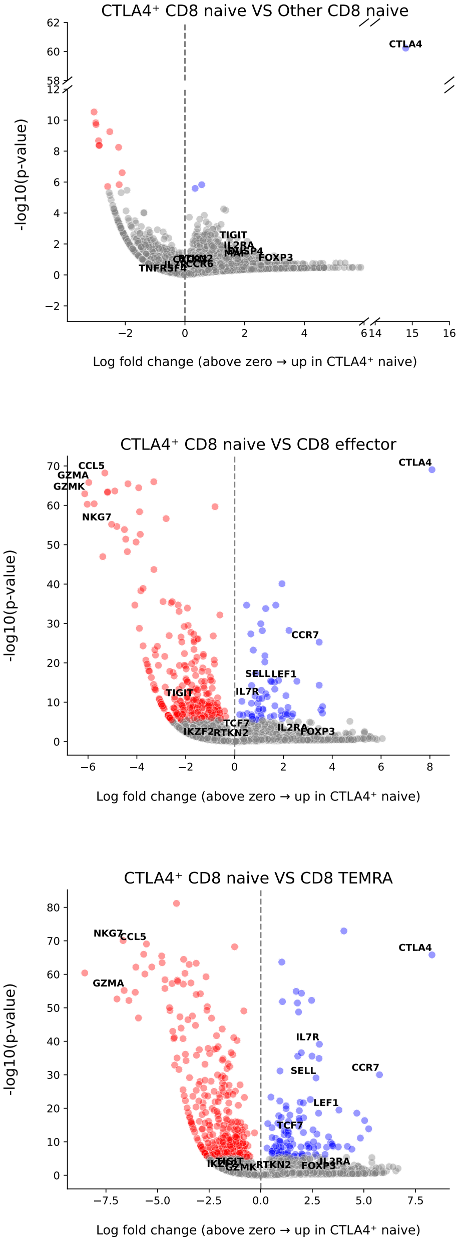

Figure S37: Differential expression in the Perez dataset between the CTLA4$^+$ naive CD8$^+$ cluster and the remaining naive CD8$^+$ T cells (top), CD8$^+$ effector cells (middle), and CD8$^+$ TEMRA cells (bottom). The CTLA4$^+$ cluster was assigned by projecting the naive CD8$^+$ T cells onto the contrastive representation learned in naive CD4$^+$ T cells. Positive LFCs indicate higher expression in the CTLA4$^+$ cluster. Colored points passed a Bonferroni-corrected p-value of 0.05 and $|\text{LFC}| > 0.25$; p-values below 1e-60 are truncated for visualization.

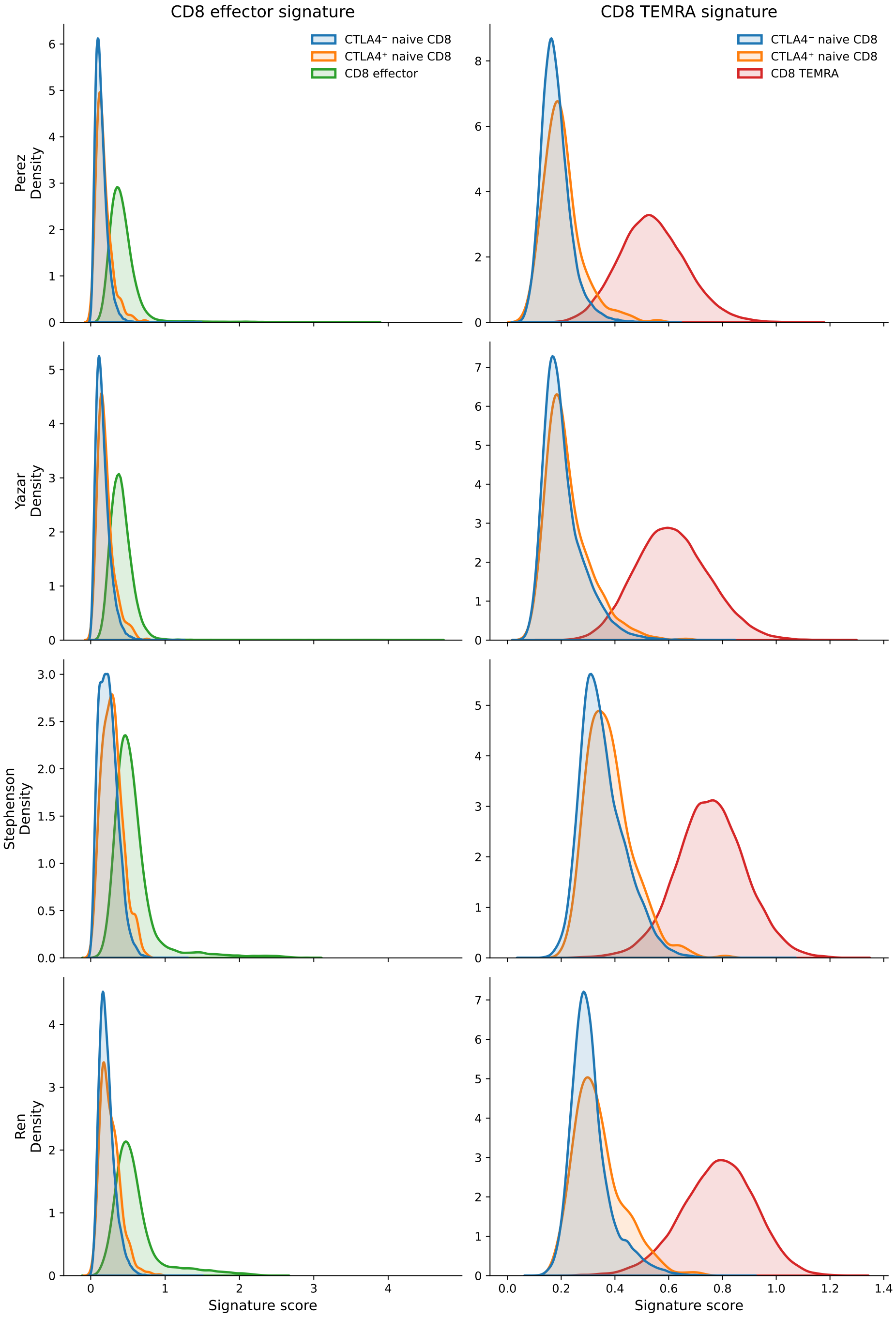

Figure S38: Cell-level scores for the CD8$^+$ effector and CD8$^+$ TEMRA signatures (columns), each defined in the Perez dataset as the genes upregulated in that compartment relative to all other CD8$^+$ T cells (Bonferroni-corrected p-value of 0.05, LFC $\geq 1$) and applied unchanged to the discovery dataset and three test datasets (rows). Scores are the mean expression across the signature genes, after scaling each gene to unit variance.

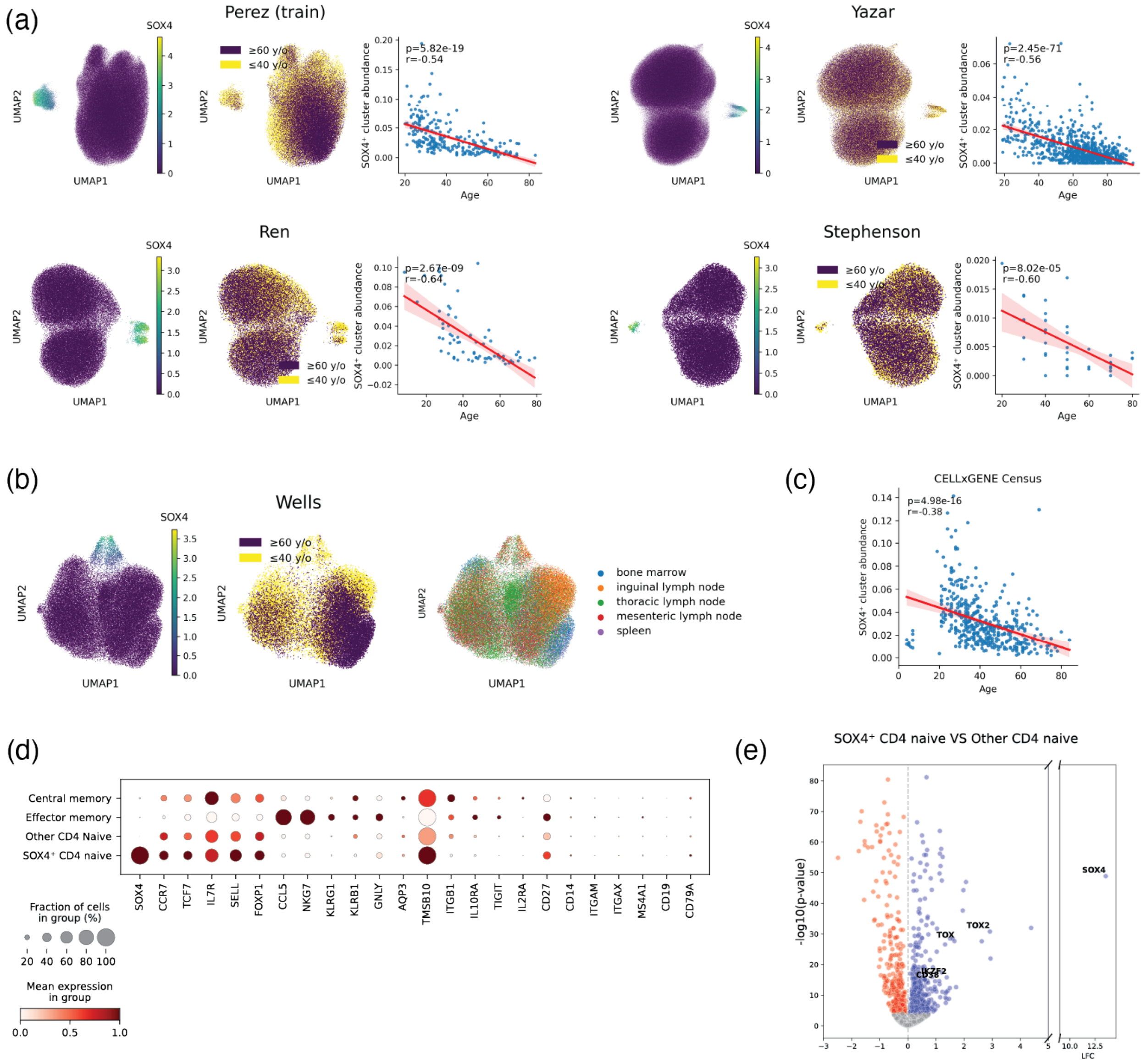

Figure S39: (a) UMAP visualization of the RCL representation for CD4+ naive T cells, highlighting the $SOX4^+$ cluster enriched in younger adults, and fraction of the $SOX4^+$ cluster within the $CD4^+$ naive compartment in peripheral blood as a function of age, across four PBMC datasets. (b) Similar to (a) only for the Wells data showing $CD4^+$ naive T cells from lymphoid organs. (c) Fraction of $SOX4^+$ cells within the $CD4^+$ naive compartment in blood as a function of age in the CellxGene Census data. (d) Expression of T lineage markers. (e) Volcano plot showing differentially expressed genes between $SOX4^+$ and $SOX4^-$ cells in the $CD4^+$ naive compartment.

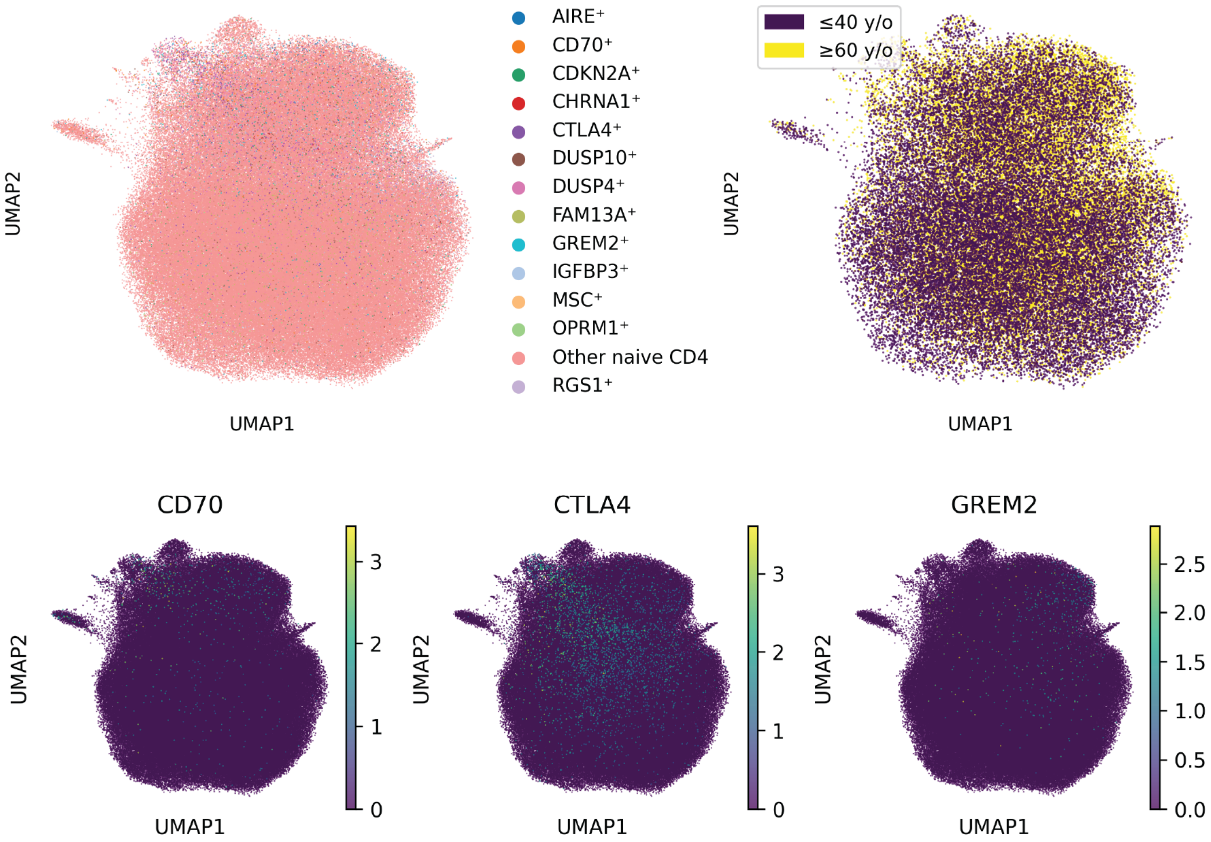

Figure S40: UMAP visualization of the scVI representation for $CD4^+$ naive T cells in the Perez dataset, colored by the 13 age-enriched clusters identified by the RCL model.

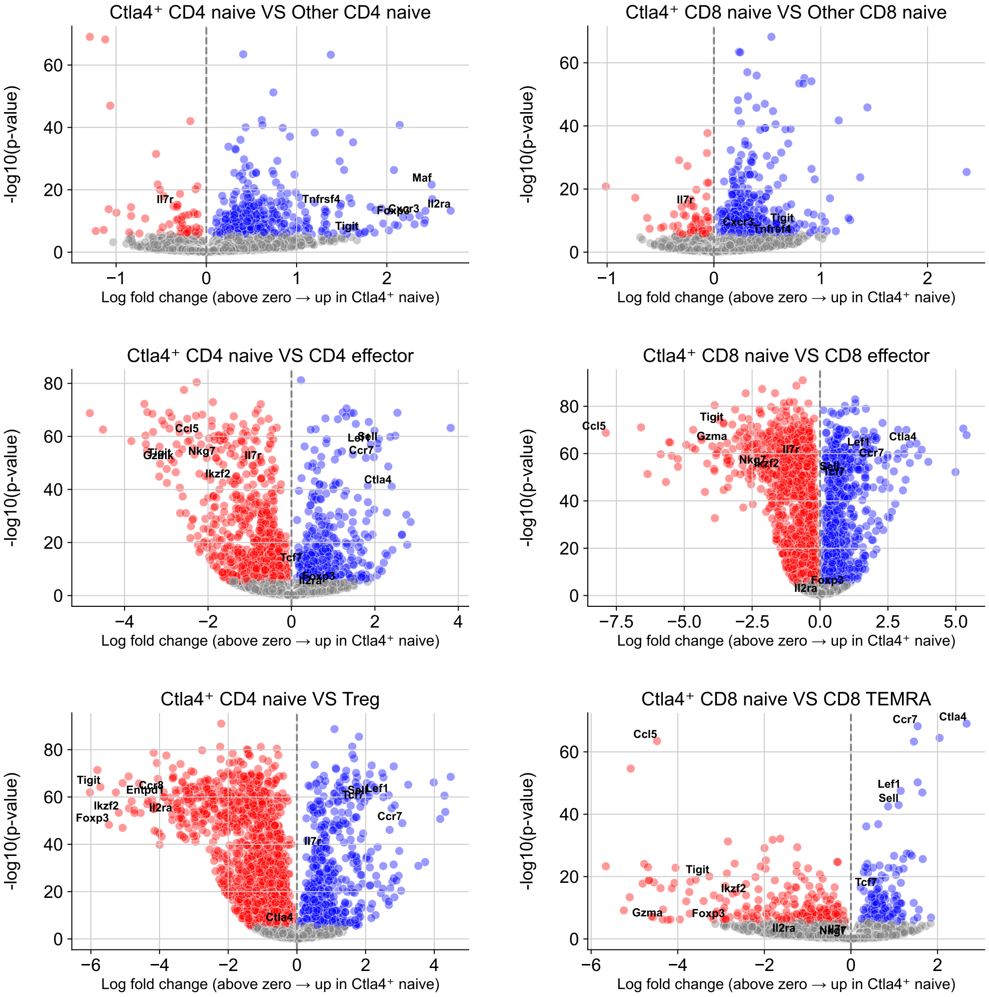

Figure S41: Volcano plots of genes differentially expressed between Ctla4$^+$ naive-phenotype CD4$^+$ (left column) or CD8$^+$ (right column) cells and, from top to bottom, other naive cells and the effector and regulatory (CD4$^+$) or effector and terminal-effector (CD8$^+$) compartments of the same lineage in the He et al. dataset; positive log-fold-change denotes enrichment in the Ctla4$^+$ naive cells, with Treg, naive, and effector markers highlighted.

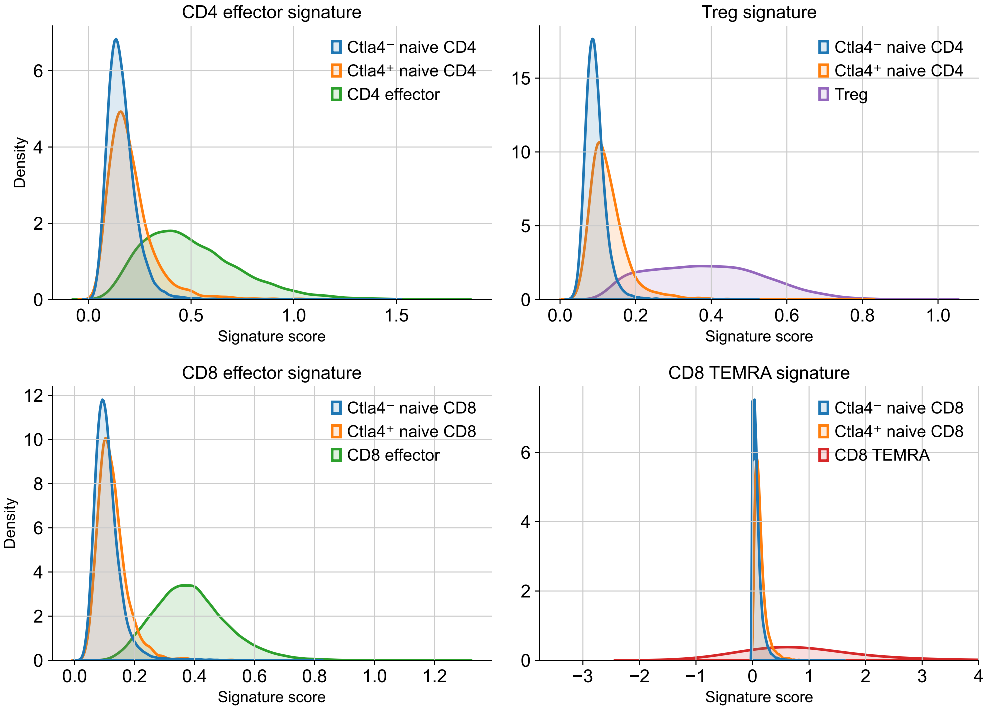

Figure S42: Cell-level scores for the $CD4^+$ effector and Treg signatures (top row) and the $CD8^+$ effector and $CD8^+$ terminal-effector signatures (bottom row), each defined in the He et al. dataset as the genes upregulated in that compartment relative to the naive cells and the other compartment of its lineage (Bonferroni-corrected p-value of 0.05, LFC $\geq 1$), compared across $Ctla4^+$ naive-phenotype cells, other ($Ctla4^-$) naive cells, and the compartment defining the signature. Scores are the mean expression across the signature genes, after scaling each gene to unit variance.

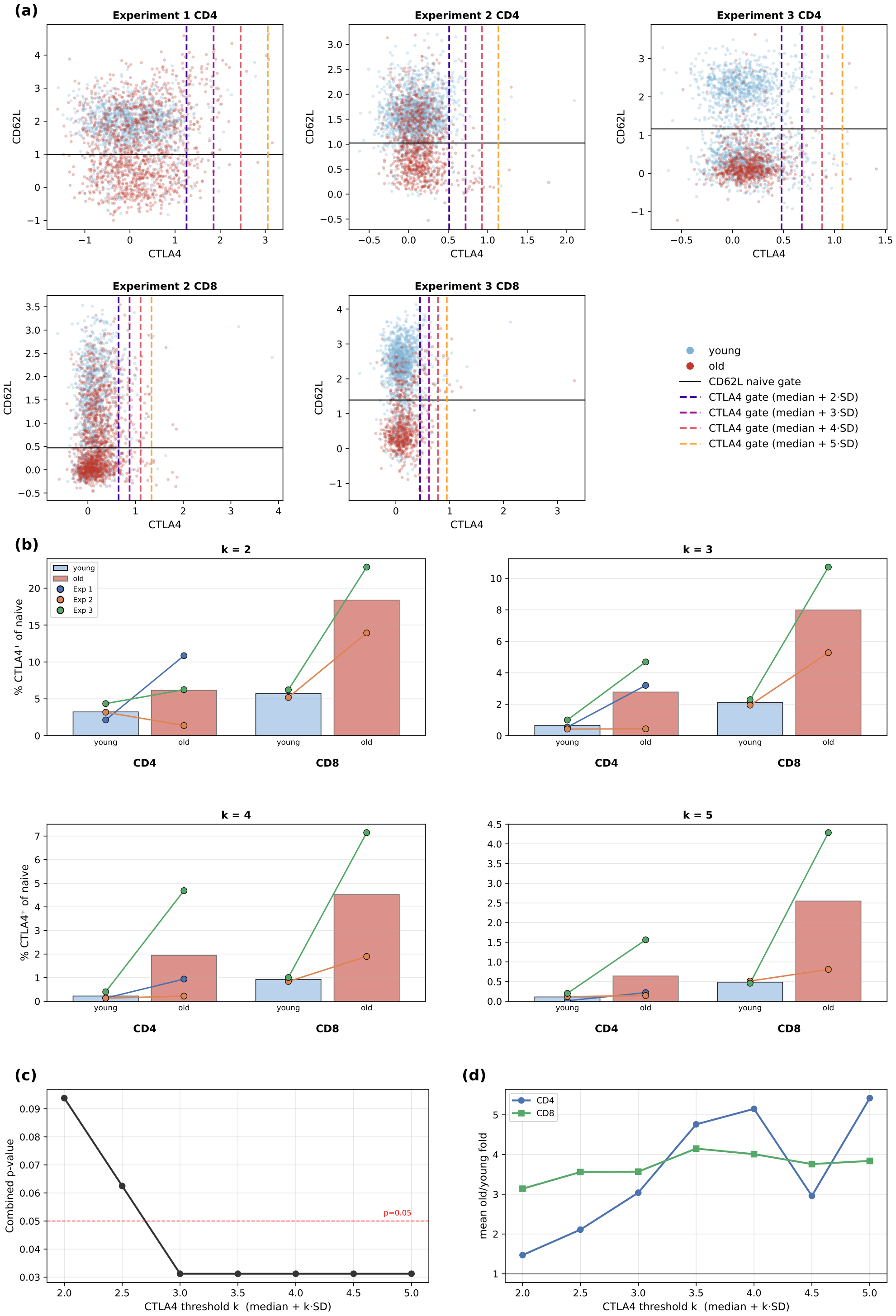

Figure S43: The age effect is robust to the CTLA4-positivity threshold. $CTLA4^+$ is called using flow cytometry at the median + k·SD of the negative half of the CTLA4 distribution, fitted per experiment on pooled old+young naive cells. (a) CD62L vs CTLA4 for each experiment-compartment; solid lines represent the CD62L naive gates and dashed lines represent the CTLA4 cut at different values of k. (b) Per-experiment $CTLA4^+$ fraction in naive T cells, young vs old, grouped by CD4/CD8, at k = 2, 3, 4, 5. Bars represent compartment means, points represent experiments, and lines connect the young and aged samples of one independent experiment. (c-d) Combined one-sided stratified sign-flip p-value and mean old/young fold change per compartment at different values of k.

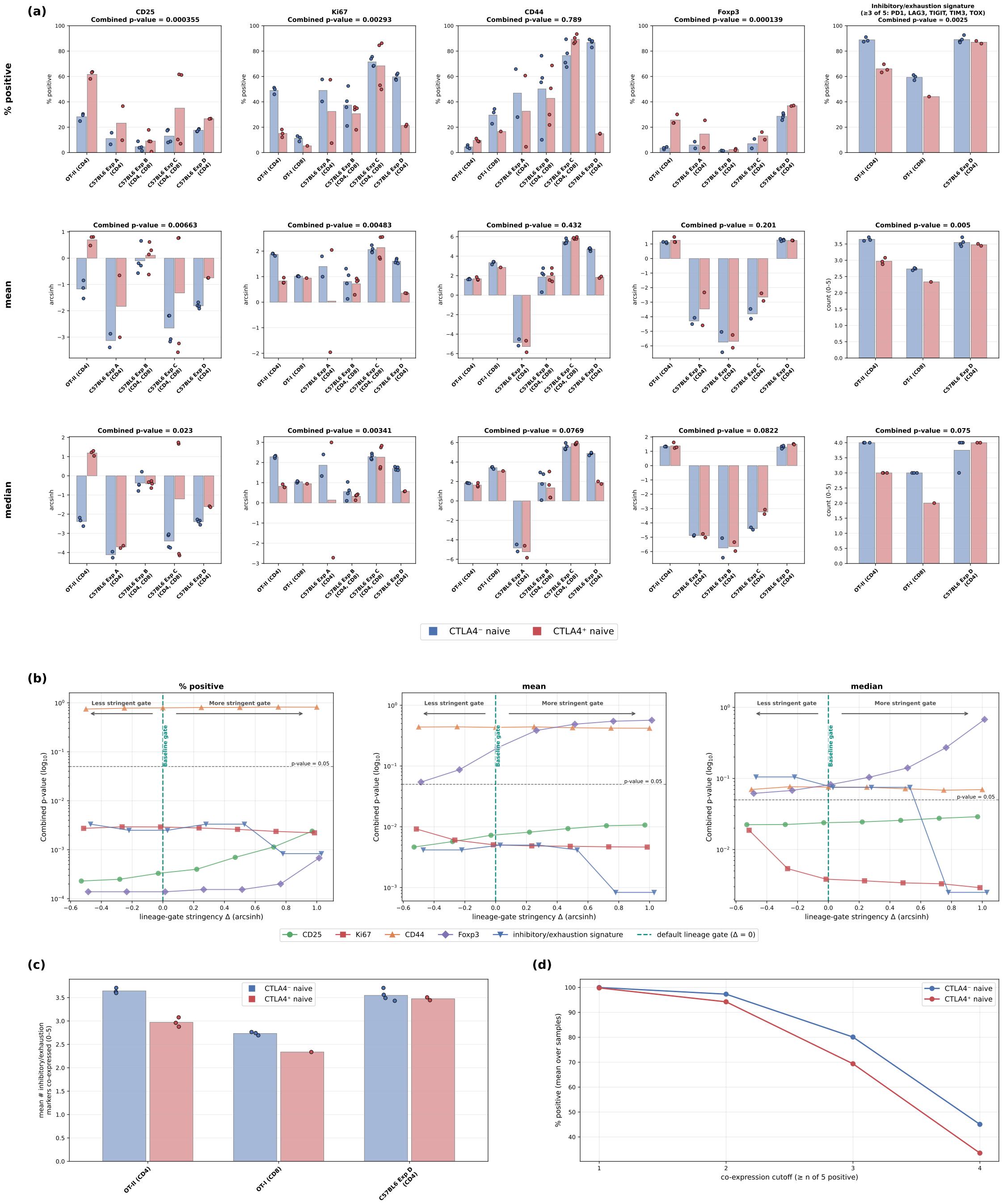

Figure S44: Robustness of the activation-profile readouts across the stimulation experiments (OT-II, $CD4^+$; OT-I, $CD8^+$; four independent C57BL/6 experiments A–D, $CD4^+$ and $CD8^+$ cells pooled, except Foxp3, which is evaluated in $CD4^+$ cells only). (a) Each readout quantified in three ways (% positive, mean, median; rows) for CD25, Ki67, CD44, Foxp3, and the inhibitory/exhaustion signature (columns). (b) Combined p-value for each readout ($\log_{10}$ scale) against the CD4/CD8 lineage-gate stringency $\Delta$, where $\Delta = 0$ is the default gate and lower (higher) values correspond to a less (more) stringent gate. (c) Mean number of inhibitory/exhaustion markers co-expressed per cell (0–5). (d) % positive for the signature as the co-expression cutoff varies.

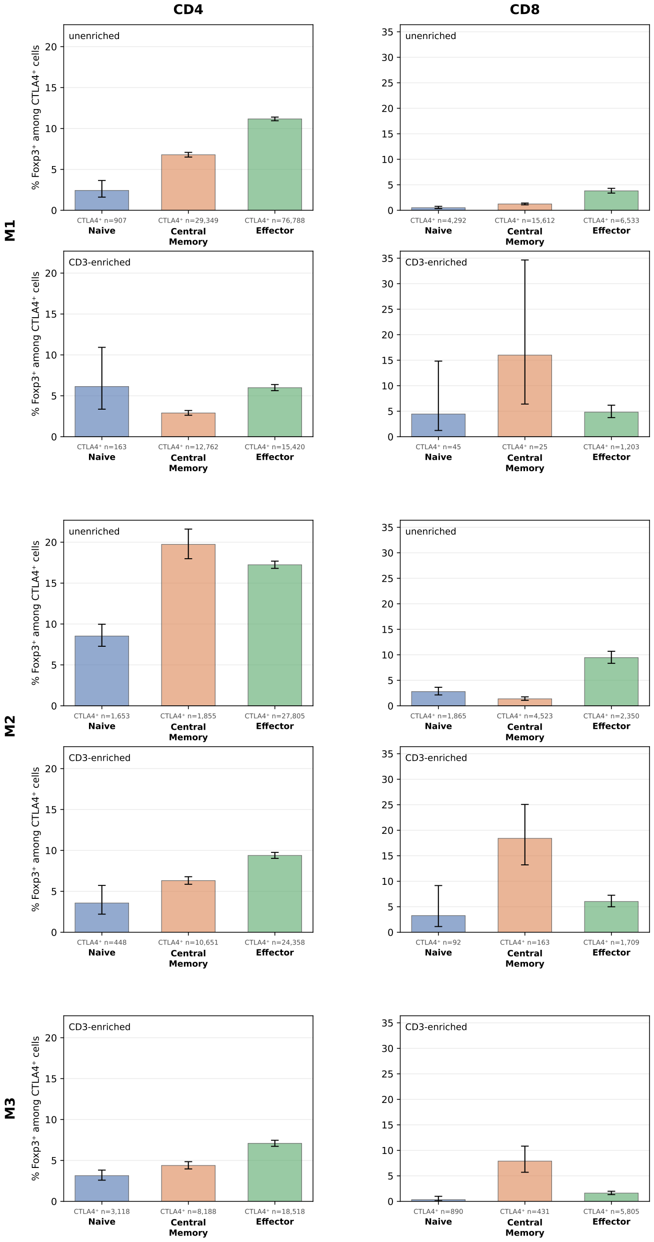

Figure S45: Foxp3 expression in $CTLA4^+$ T cells of unstimulated splenocytes, by differentiation state. Percentage of $Foxp3^+$ cells among $CTLA4^+$ naive ($CD62L^+CD44^-$), central-memory ($CD44^+CD62L^+$), and effector ($CD44^+CD62L^-$) $CD4^+$ (left) and $CD8^+$ (right) T cells, measured by flow cytometry in freshly isolated splenocytes of three mice (M1–M3; for M1 and M2, unenriched splenocytes and anti-CD3-enriched T cells from the same spleen were stained separately). Error bars represent 95% confidence intervals (Wilson) based on the number of $CTLA4^+$ cells in each subset. $CD8^+$ T cells, which express negligible Foxp3 levels, are shown as a negative reference.

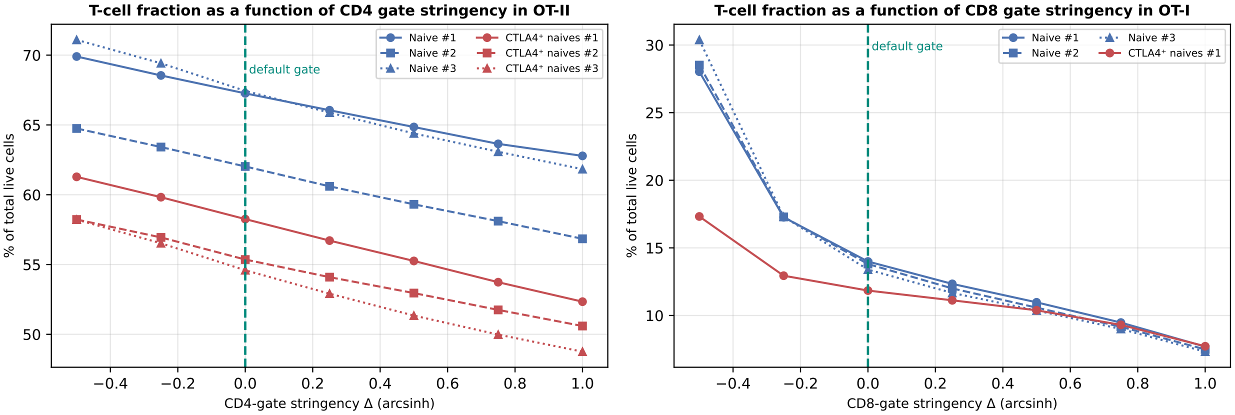

Figure S46: The reduced expansion of $CTLA4^+$ naive-phenotype T cells is robust to the lineage-gate stringency. T-cell fraction of the culture (live T cells as a percentage of all live cells) after stimulation of sorted naive versus $CTLA4^+$ naive-phenotype T cells in the OT-II ($CD4^+$) and OT-I ($CD8^+$) models, against the CD4/CD8 lineage-gate stringency $\Delta$, where $\Delta = 0$ represents the default gate and lower (higher) values represent a less (more) stringent gate. Each line represents one replicate culture (three per group in OT-II; three naive and one $CTLA4^+$ available in OT-I).

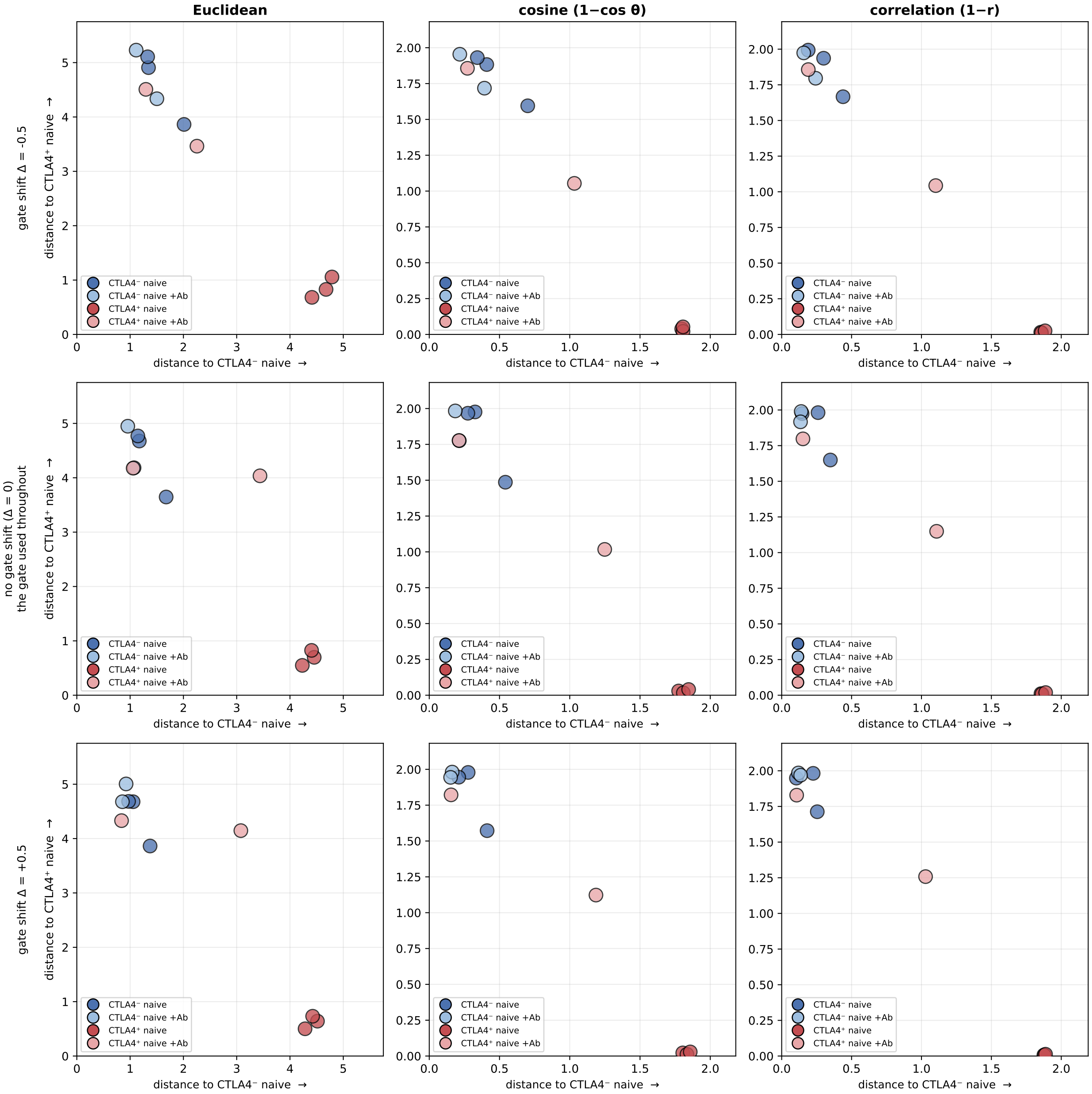

Figure S47: Mean distance of each replicate culture to the naive and to the $CTLA4^+$ naive-phenotype replicates, in standardized marker space, computed over the activation readouts in the OT-II experiment, with and without anti-CTLA4, anti-CD80, and anti-CD86 blocking antibodies (Ab). Rows represent a common offset $\Delta$ added to every group's CD3 and CD4 thresholds, where $\Delta = 0$ represents the gate used throughout. Columns represent the distance metric (Euclidean, cosine, and correlation).

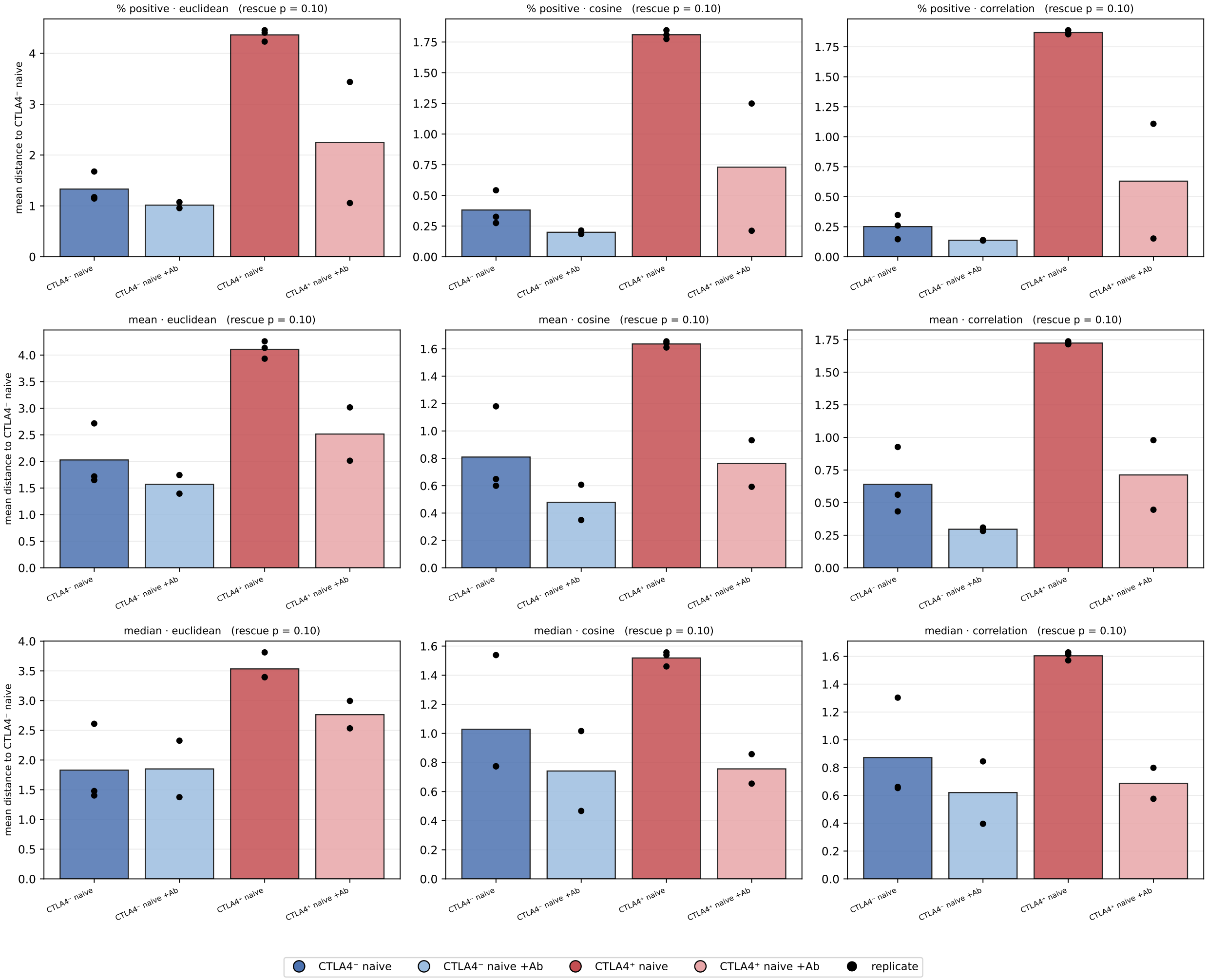

Figure S48: Mean distance to the naive replicates for each of the four groups (Naive, Naive+Ab, CTLA4, and CTLA4+Ab, where Ab denotes anti-CTLA4, anti-CD80, and anti-CD86 blocking antibodies) in standardized marker space, computed over the activation readouts in the OT-II experiment. Rows represent the quantification applied to each readout (% positive, mean, and median), and columns represent the distance metric (Euclidean, cosine, and correlation). Bars represent group means, points represent replicate cultures.

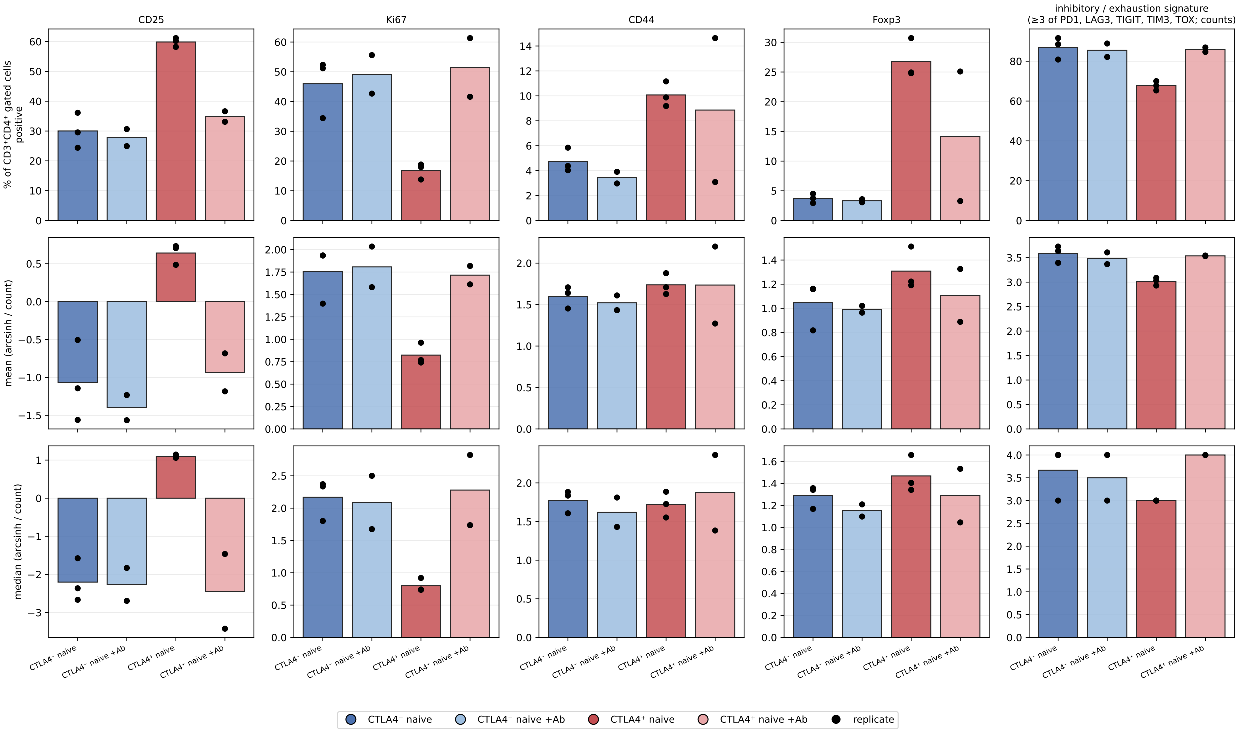

Figure S49: Activation readouts of each of the four groups in the OT-II experiment, where Ab denotes anti-CTLA4 and anti-CD80/CD86 blocking antibodies. Rows represent the quantification applied to each readout (% positive, mean, and median). Bars represent group means and points represent replicate cultures. Positivity thresholds are set once per marker and shared across groups.

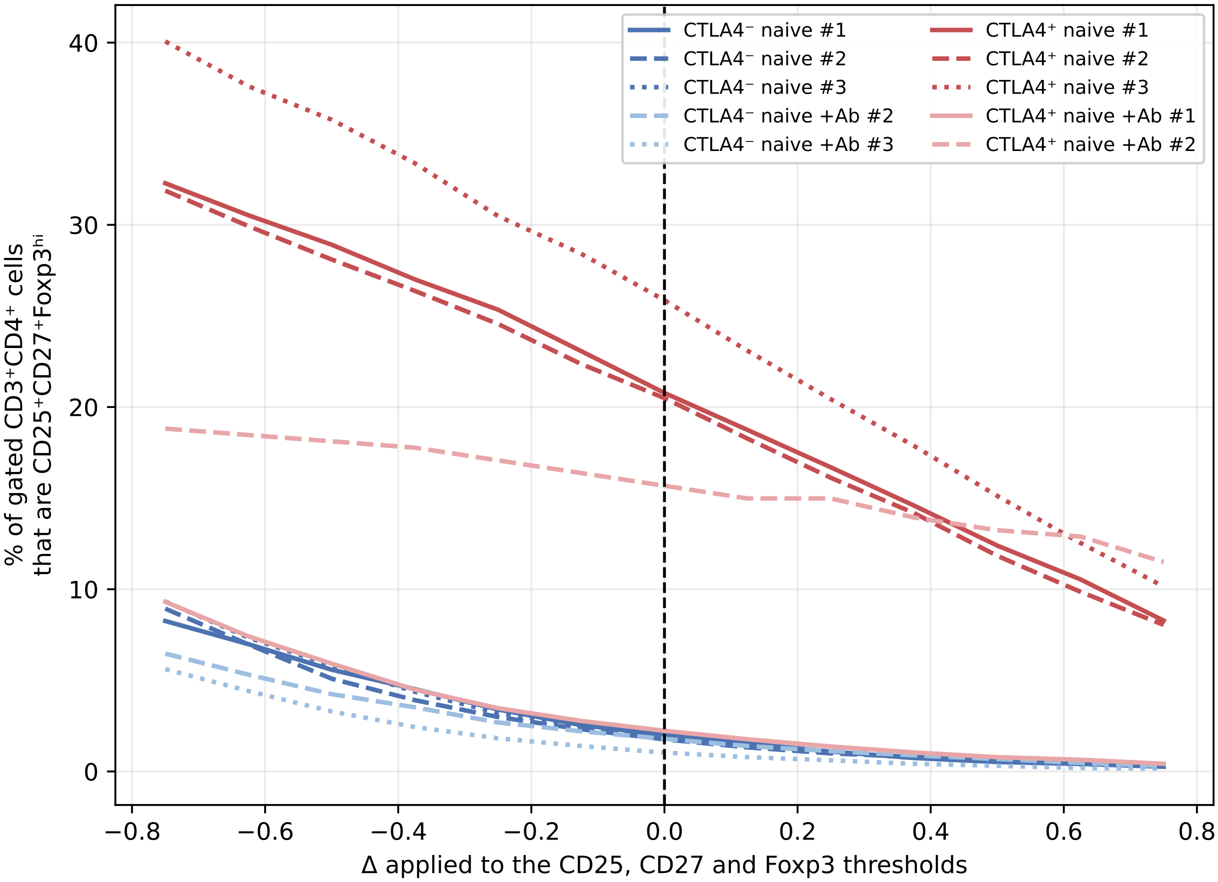

Figure S50: The enrichment of $CD25^+CD27^+Foxp3^{hi}$ cells in the $CTLA4^+$ naive-phenotype cultures is robust to the definition of the readout gate. Percentage of gated $CD3^+CD4^+$ cells that are $CD25^+CD27^+Foxp3^{hi}$ in the OT-II experiment, against a common offset $\Delta$ added to all three positivity thresholds, where $\Delta = 0$ represents the default thresholds and lower (higher) values correspond to a less (more) stringent gate. Each line represents one replicate culture, colored by group.

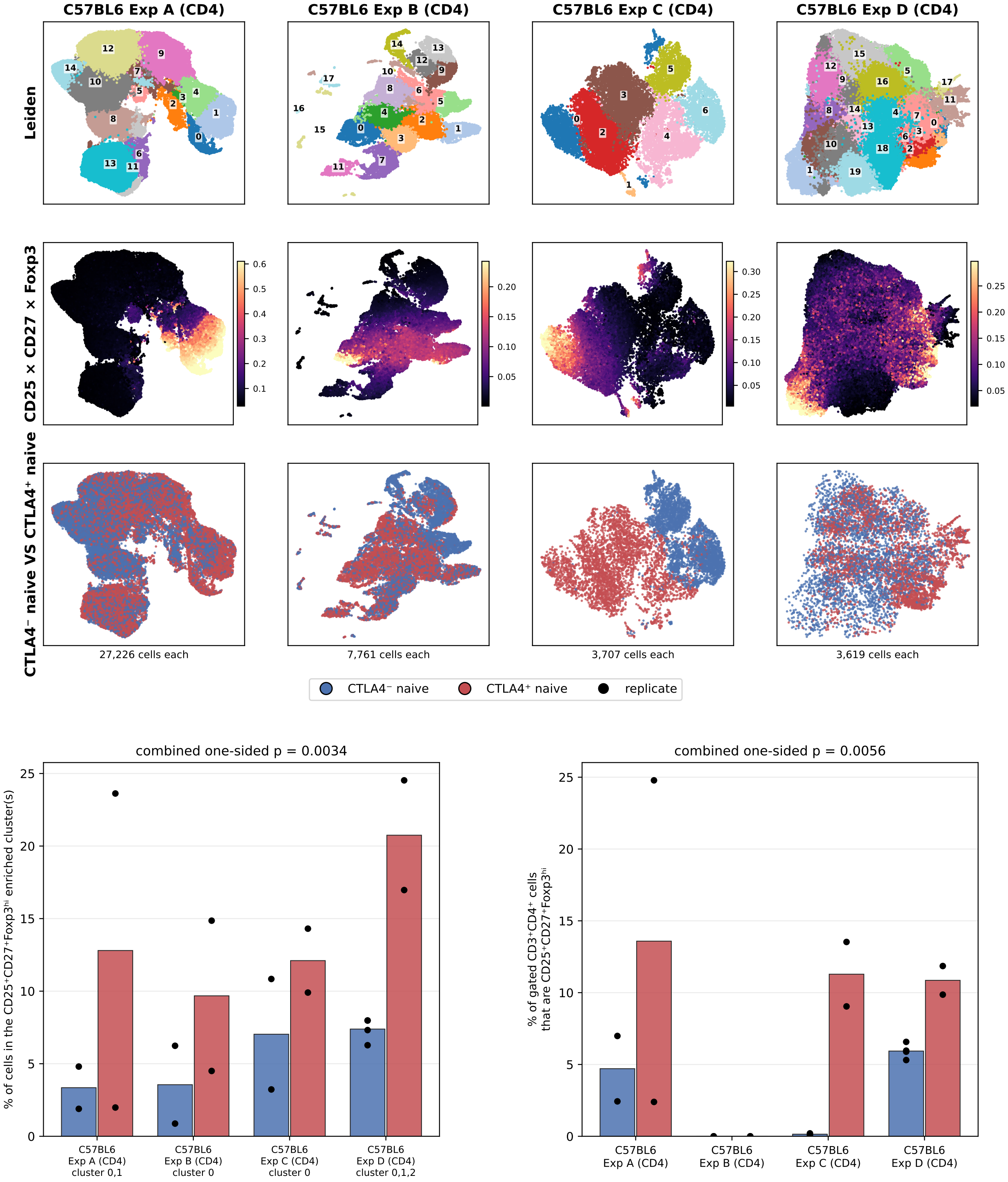

Figure S51: The $CD25^+CD27^+Foxp3^{hi}$ population across four independent C57BL/6 experiments (Exp A–D, $CTLA4^-$ and $CTLA4^+$ naive groups), with a separate CytoVI model fitted per experiment. Top panel: UMAP of each experiment's embedding, columns representing experiments, with cells colored by Leiden cluster (top row), by the CD25 × CD27 × Foxp3 co-expression per cell (middle row), and by group ($CTLA4^-$ vs $CTLA4^+$), with cell numbers matched between the two groups and plotting order randomized (bottom row). Bottom panel: percentage of cells in the manually curated clusters that best correspond to the CD25 × CD27 × Foxp3 co-expression in each experiment (left), and percentage of gated $CD3^+CD4^+$ cells that are $CD25^+CD27^+Foxp3^{hi}$, quantified directly from the markers without clustering (right). Bars represent group means and points represent replicates. Combined p-values are from a one-sided stratified permutation test with experiments as strata and replicates as samples.

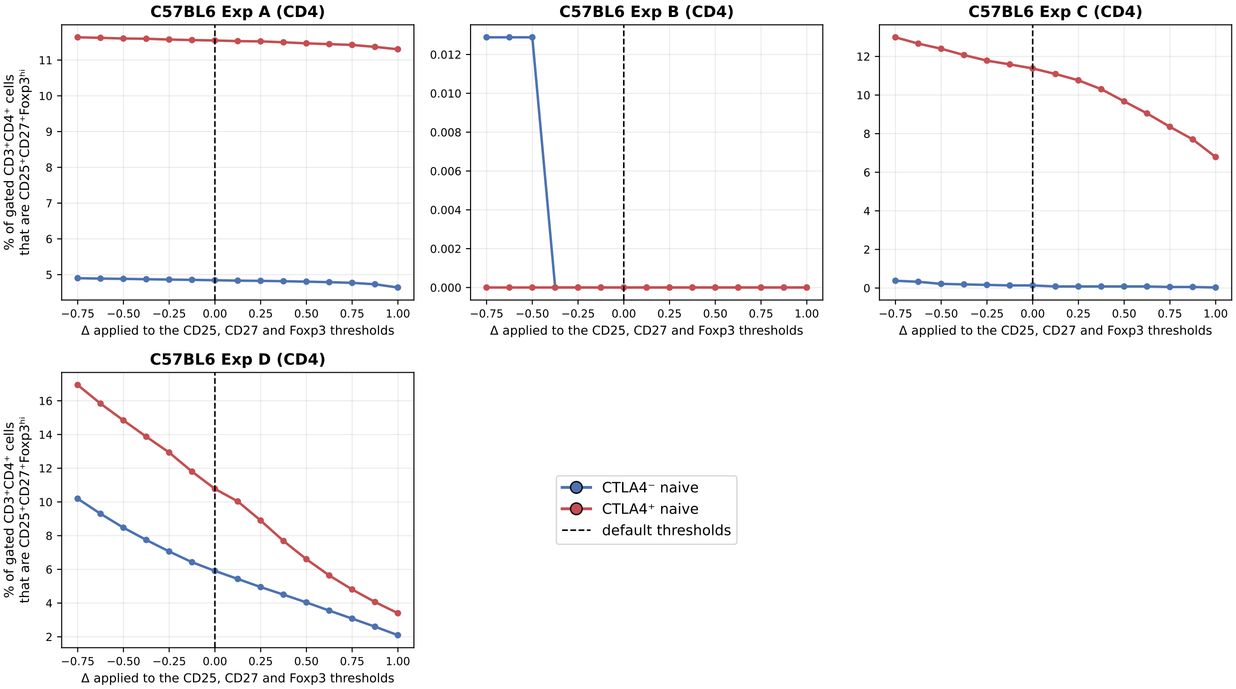

Figure S52: Sensitivity of the $CD25^+CD27^+Foxp3^{hi}$ quantification to the definition of the readout gate, across the four C57BL/6 experiments. Percentage of gated $CD3^+CD4^+$ cells that are $CD25^+CD27^+Foxp3^{hi}$ in each experiment, against a common offset $\Delta$ added to all three positivity thresholds, where $\Delta = 0$ represents the default thresholds and lower (higher) values correspond to a less (more) stringent gate. Thresholds are fitted within each experiment on both groups pooled and applied unchanged to each. Each line represents one group, pooled across that group's replicates.

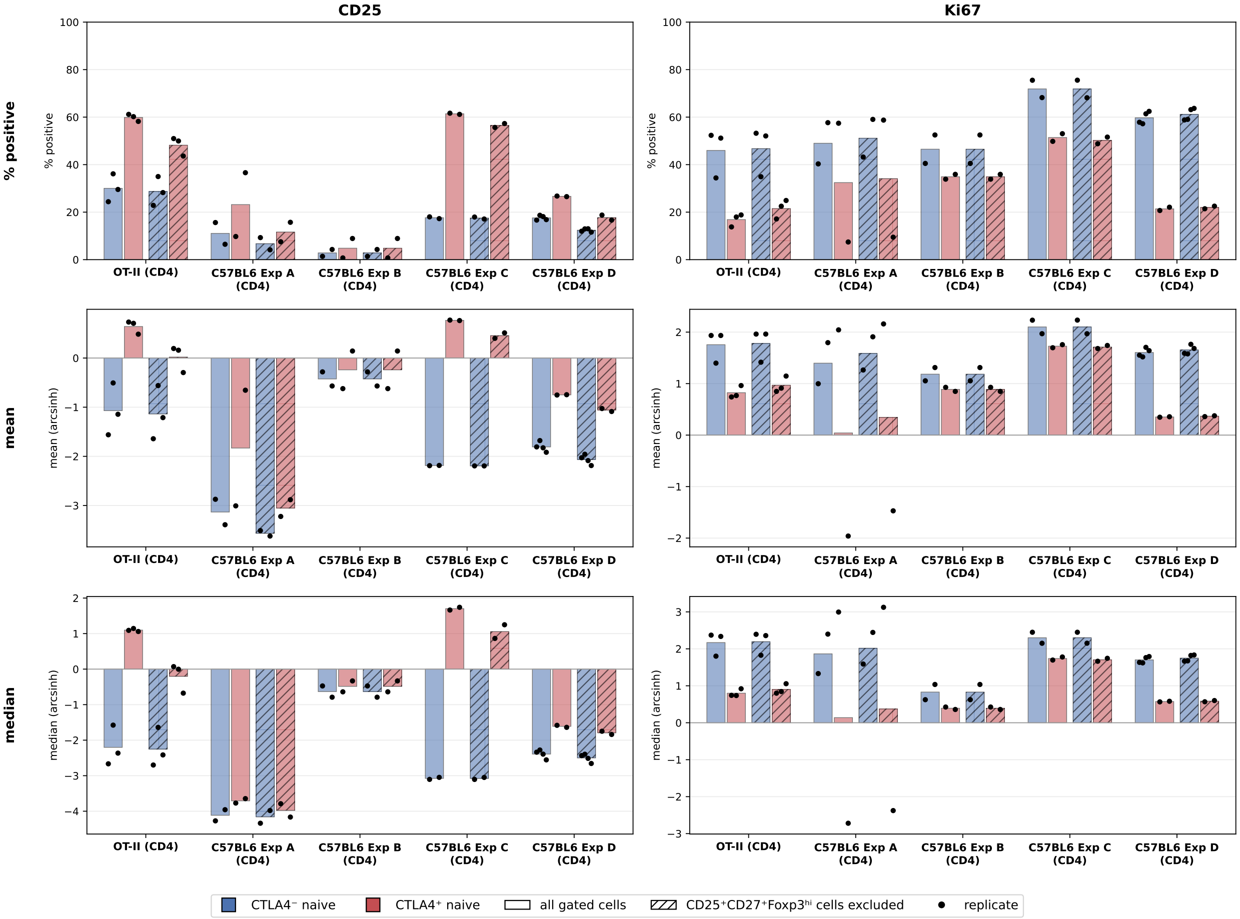

Figure S53: The attenuated activation profile of the $CTLA4^+$ naive-phenotype cultures compared to the $CTLA4^-$ cultures is not driven by the $CD25^+CD27^+Foxp3^{hi}$ subpopulation. CD25 and Ki67 (columns) after stimulation of sorted $CTLA4^-$ naive versus $CTLA4^+$ naive-phenotype CD4 T cells across five independent experiments (OT-II and four C57BL/6, Exp A, C, D, E), quantified as % positive (top) and as the mean (middle) and median (bottom) arcsinh intensity. Within each experiment, both $CTLA4^+$ and $CTLA4^-$ groups are shown twice: quantified over all gated $CD3^+CD4^+$ cells, and after further excluding the $CD25^+CD27^+Foxp3^{hi}$ cells. Positivity thresholds are fitted within each experiment on both groups pooled and applied unchanged to both quantifications, so the two views differ only in which cells are counted. Bars represent group means and points represent replicate cultures.

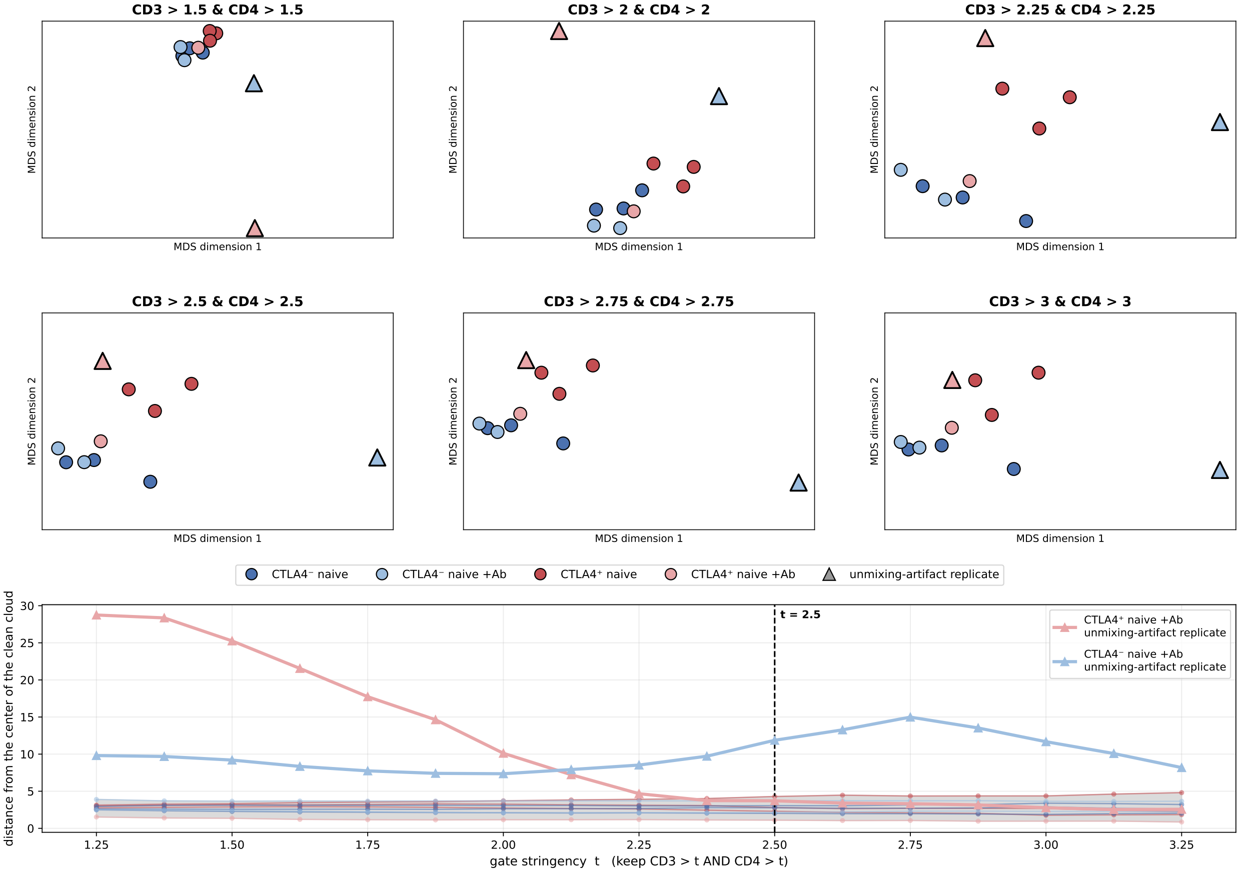

Figure S54: Two replicates of the OT-II experiment carry an unmixing artifact, and only one of them recovers under a stringent lineage gate. Each replicate in the experiment is summarized by the medians of nine available markers that are not used in any reported analysis and do not define the lineage gate (CD62L, CD95, CD5, CD69, CTLA4, Granzyme, Tbet, GATA3, Rorg), each standardized by its standard deviation across the nine clean replicates. Top: multidimensional scaling (MDS) of the eleven replicates at six lineage-gate stringencies (CD3>t and CD4>t), which places replicates with similar marker profiles close together so that outlying replicates stand apart. Colors represent groups and triangles represent the two artifact replicates. Bottom: distance of each replicate from the center of the clean cloud in the same standardized nine-marker space, as a function of t; the gray band represents the range spanned by the nine clean replicates.

### 2 Supplementary Tables

| Cell type (CellTypist label) | Direction in Older Patients | References |
| --- | --- | --- |
| $CD8^+$ Naive | Under | [1, 2] |
| $CD4^+$ Naive | Under | [1, 2] |
| $CD4^+$ Central Memory | Over | [1, 3] |
| $CD8^+$ Terminal Effector | Over | [4, 5] |
| $CD8^+$ Effector Memory | Over | [1, 4] |
| $CD16^{high}$ NK | Over | [6, 7] |
| $CD16^+$ Monocytes | Over | [8, 9] |
| $CD14^+$ Monocytes | Under | [10, 11] |

Table S1: Literature-curated peripheral blood cell–type composition changes with age.

| Cell type (CellTypist label) | Direction in COVID-19 | References |
| --- | --- | --- |
| MAIT | Under | [12, 13] |
| $CD16^+$ Monocytes | Under | [14, 15] |
| $CD14^+$ Monocytes | Over | [12, 16] |
| $CD8^+$ Naive | Under | [17, 18] |
| $CD8^+$ Effector Memory | Under | [17] |
| $CD8^+$ Terminal Effector | Over | [17, 19] |
| NKT cells | Under | [20, 21] |

Table S2: Literature-curated peripheral blood cell–type composition changes in COVID-19.

### 3 Supplementary Methods

#### S1 Robust differential analysis

##### S1.1 Preliminaries and notations

Our approach to robust analysis aims to identify variation that is consistent across many subsamples of the data. This strategy is motivated by theoretical work suggesting that models designed to generalize across different populations or contexts are more likely to detect causal — and therefore generalizable — effects [22–24]. Here, we are not strictly concerned with identifying causal effects. Instead, our goal is to find statistical effects that are expected to generalize across independent studies, regardless of their causality status (e.g., reverse causality is possible too).

Let $X_i \in \mathbb{R}^{s_i \times m}$ be a (normalized) cell-by-gene gene expression count matrix collected from sample $i \in \{1, ..., n\}$. In a typical application, all matrices $\{X_i\}$ include only cells from one cell population of interest (e.g., cells of a particular type). We are interested in studying differential variation with a binary condition of interest $y \in \{0, 1\}^n$ (e.g., control/case status); denote $y_i \in \{0, 1\}$ as the condition of sample (individual) $i$. We denote the set of control samples and the set of case samples as:

$$
\begin{aligned}
G_0(y) &= \{i \mid y_i = 0, i \in \{1, ..., n\}\}, \quad |G_0| = n_0 \\
G_1(y) &= \{i \mid y_i = 1, i \in \{1, ..., n\}\}, \quad |G_1| = n_1
\end{aligned}
$$

We define a subsample of the data as the pool of all cells coming from a subset of the samples in $G_0(y)$ and a subset of the samples in $G_1(y)$. Formally, for some small constant subset size (e.g., two or three samples per subset), subsample $l$ is defined based on a pair of subsets $(S_l^{(0)}, S_l^{(1)})$, such that $S_l^{(0)} \subseteq G_0(y), S_l^{(1)} \subseteq G_1(y)$. Thus, the set $\{(S_l^{(0)}, S_l^{(1)})\}$ represents all possible combinations of a subset from $G_0$ and a subset from $G_1$ under a fixed subset size of choice. The data of subsample $l$ is then the cells in $\{X_i\}_{i \in S_l^{(0)} \cup S_l^{(1)}}$.

We next describe our approach for robust differential analysis. For simplicity of exposition, hereafter, we focus on differential expression (DE). However, the proposed methods can, in principle, be used to study any feature of interest for variation between two condition groups. In particular, we use the same procedures in our differential composition (DC) analysis.

##### S1.2 Strategy overview

We approach robust differential analysis from the viewpoint of confounding effects arising due to insufficient sampling of the target populations. To illustrate the problem, we start by considering randomized clinical trials (RCTs), the gold standard for addressing confounders. RCTs rely on the idea that randomly assigning individuals into two groups enables unbiased estimation of an intervention effect — any observed effect cannot be attributed to pre-existing differences.

The fundamental randomization principle of RCTs typically requires hundreds of samples to avoid significant biases between condition groups [25–27]. In properly designed and sufficiently large randomized trials, condition groups are very unlikely to be severely imbalanced in terms of inter-individual factors, such as genetics, exposures, and morbidities. However, this likelihood increases in the scenario of insufficient sampling due to an increase in the variance between the condition groups.

Since there can be dozens — or even hundreds — of inter-individual factors that correlate with the observed intervention effect, under insufficient sampling, we expect our condition groups to be severely imbalanced in terms of a subset of these factors purely by chance (similar to the multiple hypothesis testing problem). These chance imbalances give rise to *incidental* confounders in the data. We distinguish these from *systematic* confounders, which stem from biases due to study design or experimental flaws, regardless of sample size.

In the context of a case-control single-cell dataset, under the null hypothesis, a gene $j$ under test is not a truly differentially expressed gene (DEG). In a conventional hypothesis testing framework, assuming all systematic confounders are accounted for, we would assume the p-value of a DE test of choice follows $\mathrm{U}(0,1)$ under the null. However, this assumption does not hold in the presence of incidental confounders. Our key insight is that some subsets of the data may be balanced in terms of these confounders and can be leveraged indirectly to draw more reliable conclusions in our analysis.

Let $p_{jl}$ be the p-value of gene $j \in \{1, ..., m\}$ based on subsample $l$. We calculate $p_{jl}$ by applying a DE test of choice to evaluate the difference in the expression of gene $j$ between the cells in $\{X_i\}_{i \in S_l^{(0)}}$ and the cells in $\{X_i\}_{i \in S_l^{(1)}}$. Assuming systematic confounders do not exist (or are accounted for), under the null, if subsample $l$ is not affected by incidental confounders, then $p_{jl}$ follows $\mathrm{U}(0,1)$, and otherwise, it will tend to be deflated (i.e., follow a distribution that is stochastically dominated by $\mathrm{U}(0,1)$).

We define $q_j$ as the minimal quantile of $\{p_{jl}\}_l$ above which all p-values are expected to follow $\mathrm{U}(0,1)$ under the null. Given $q_j$, we can evaluate the statistical evidence for whether gene $j$ is a DEG based on the $1 - q_j$ fraction of subsets with the largest p-values. We denote $\psi(\{p_{jl}\}_l \mid q_j)$ as such an evaluation function, which takes the p-values for gene $j$ across all subsamples and a quantile $q_j$ and returns a gene-level p-value. Since the number of possible subsamples grows polynomially with the sample size, in practice, we consider a set of $u$ randomly selected subsamples, namely $\{(S_1^{(0)}, S_1^{(1)}), ..., (S_u^{(0)}, S_u^{(1)})\}$.

Since different genes may be affected by different sets of confounders, the parameter $q_j$ is not only dataset-specific but also a gene-specific property of gene $j$. In cases where all data subsamples are expected to be confounded, the quantile is considered undefined; symbolically, in such cases, we say that $q_j > 1$, and we do not test gene $j$. This procedure for calculating gene-level p-values is summarized in Algorithm S1.

We next derive $\psi(p_{j1}, ..., p_{ju} \mid q_j)$ for calculating a gene-level p-values given a quantile $q_j$. Then, we use $\psi(p_{j1}, ..., p_{ju} \mid q_j)$ to estimate appropriate gene-specific quantiles $\{q_j\}$, which we then use to calculate final, gene-level p-values that control the Type I error rate at a desired level. Our derivations and algorithms below do not explicitly account for systematic confounders (neither known nor unknown), which are expected to exist and affect all the datasets we analyzed. Later, we discuss why our gene-level p-values empirically control Type I error despite not explicitly accounting for systematic confounders.

##### S1.3 Calculating gene-level p-values

Under the null, p-values calculated based on unconfounded subsamples follow a $\mathrm{Uniform}(0,1)$ distribution. The minimum across $k$ independent and identically distributed (IID) random variables from $\mathrm{Uniform}(0,1)$ follows $\mathrm{Beta}(1,k)$. We use these two facts for calculating a gene-level p-value based on the $q_j$-th quantile of the p-values of the subsamples $\{(S_l^{(0)}, S_l^{(1)})\}$.

Concretely, let $Q(p_{j1}, ..., p_{ju} \mid q_j)$ be the $q_j$-th quantile of the p-values $p_{j1}, ..., p_{ju}$, $Q(p_{j1}, ..., p_{ju} \mid q_j)$ is also

**Algorithm S1** Robust differential analysis

**Input**: $\{X_i\}, \{q_j\}, G_0, G_1, u, s$

Sample $u$ pairs of $s$-sized subsets of samples $(S_1^{(0)}, S_1^{(1)}), ..., (S_u^{(0)}, S_u^{(1)})$,<br>
  s.t., $\forall l : S_l^{(0)} \subseteq G_0(y)$ and $S_l^{(1)} \subseteq G_1(y)$.<br>
**for** $j \leftarrow 1, ..., m$ **do**<br>
 **for** $l \leftarrow 1, ..., u$ **do**<br>
  Calculate p-value $p_{jl}$ by using $\{X_i\}_{i \in S_l^{(0)}}$ and $\{X_i\}_{i \in S_l^{(1)}}$ in differential analysis.<br>
 **end for**<br>
**end for**<br>
**for** $j \leftarrow 1, ..., m$ **do**<br>
 $p_j \leftarrow \psi\left(p_{j1}, ..., p_{ju} \mid q_j\right)$<br>
**end for**

**Output**: $\{p_j\}$

the minimum among the $1 - q_j$ fraction of largest p-values. Thus, under a “calibrated null” (i.e., a sufficiently large $q_j$ leading to a calibrated null distribution), we assume:

$$Q(p_{j1}, ..., p_{ju} \mid q_j) \sim \text{Beta}(1, (1 - q_j)u) \tag{S1}$$

For simplicity, we assume that $(1 - q_j)u$ is an integer. Let $F_{\text{Beta}}(x; \alpha, \beta)$ be the cumulative distribution function (CDF) of the Beta distribution with shape parameters $\alpha, \beta$ evaluated at $x$, we define the function $\psi$ for calculating the final p-value for gene $j$ as:

$$p_j := \psi(p_{j1}, ..., p_{ju} \mid q_j) \triangleq F_{\text{Beta}}\left(Q(p_{j1}, ..., p_{ju} \mid q_j); 1, (1 - q_j)u\right) \tag{S2}$$

Our data subsamples do not represent disjoint sets of individuals. Therefore, although we assume different individuals are independent, the expected overlap in individuals across subsamples renders the different subsamples positively dependent. This means that Equation (S1) does not hold in practice. However, owing to the positive dependence between subsamples, the variance of the p-values $p_{j1}, ..., p_{ju}$ is expected to be lower than the variance of $u$ IID samples from $\text{Uniform}(0, 1)$. Hence, the minimum across $p_{j1}, ..., p_{ju}$ is expected to be higher than a sample from $\text{Beta}(1, (1 - q_j)u)$. This, in turn, leads to inflated $Q(p_{j1}, ..., p_{ju} \mid q_j)$ values under a calibrated null and, thus, to conservative gene-level p-values, which allows us to ensure standard false positive control guarantees.

##### S1.4 Estimating gene-specific quantiles

Under the null, a gene $j$ under test is not a DEG, yet it may appear as such if the null distribution is not calibrated due to incidental confounders. We assume that samples were randomly collected from the population under study (i.e., only conditioned on $y$). Therefore, for a non-DEG, the level of incidental confounding effects is expected to remain the same under permutation of the labels $y$. This allows us to estimate $q_j$ by calibrating the statistical evidence of gene $j$ in the data based on the evidence we observe for the gene under random permutations of the condition.

We consider $N$ random permutations of the condition $y$: $\pi_1(y), ..., \pi_N(y)$, where each permutation essentially corresponds to a random assignment of the binary condition labels of $y$ to the $n$ samples in the data. Given initial values for $\{q_j\}$ (e.g., $\forall j : q_j = 0$), under each permutation $\pi_r(y)$, we calculate the p-values $p_{j1}^{(r)}, ..., p_{ju}^{(r)}$

for gene $j$ based on each of the $u$ data subsamples. These p-values can then be used for calculating a gene-level p-value $p_j^{(r)} = \psi(p_{j1}^{(r)}, ..., p_{ju}^{(r)} \mid q_j)$ under permutation $r$.

The key step of our algorithm for estimating quantiles relies on the idea that $q_j$ can be selected as the minimal value under which the permutation p-values are calibrated. In our context, we consider the permutation p-values to be calibrated if the underlying distribution of $p_j^{(1)}, ..., p_j^{(N)}$ stochastically dominates Uniform$(0, 1)$ with high probability. This approach allows for type I error control, which we achieve by construction by finding a value $q_j$ that satisfies:

$$\mathbb{P}_{H_0}(\psi(p_{j1}^{(r)}, \ldots, p_{ju}^{(r)} \mid q_j) \leq \alpha) \leq \mathbb{P}(\text{Uniform}(0, 1) \leq \alpha) = \alpha \tag{S3}$$

Identifying the minimal $q_j$ that satisfies Eq. (S3) can be either calculated exactly (using all possible permutations) or with high probability (using a sufficiently large number of permutations). To overcome the computational burden of statistically testing a large number of genes in each of the $u$ data subsamples under a large number of permutations, in practice, we estimate the quantiles of all genes $\{q_j\}$ jointly by calibrating the distribution of permutation p-values across all genes jointly. This allows us to avoid testing a large number of permutations.

Let $P = \left\{p_j^{(r)}\right\}_{r,j}$, for given values of $\{q_j\}$, we evaluate whether the underlying distribution of p-values in $P$ stochastically dominates Uniform$(0, 1)$. We approximate the answer to this question by comparing the quantiles of the empirical distribution in $P$ with the theoretical quantiles of Uniform$(0, 1)$. Concretely, let $\tau = \{\tau_1, ..., \tau_k\}$ be a set of quantiles; if $\mathbb{P}\left(p_j^{(r)} \geq \tau_d\right) \geq \tau_d$ for every $d \in \{1, ..., k\}$ then we say that $P$ stochastically dominates Uniform$(0, 1)$.

To test whether $\mathbb{P}\left(p_j^{(r)} \geq \tau_d\right) \geq \tau_d$ for a given $d$, we first calculate a confidence interval for the $\tau_d$-th quantile of Uniform$(0, 1)$. Specifically, we consider the narrowest possible symmetric confidence interval $[l_d, u_d]$ around $\tau_d$ that satisfies:

$$F_{\text{Binom}}(m \cdot N \cdot u_d; m \cdot N, \tau_d) - F_{\text{Binom}}(m \cdot N \cdot l_d; m \cdot N, \tau_d) \geq 1 - \frac{\gamma}{k} \tag{S4}$$

where $F_{\text{Binom}}(x; n, p)$ is the CDF of the Binomial distribution with $n$ trials and probability for success $p$ evaluated at $x$, $m \cdot N$ is the number of p-values in $P$ (a p-value for each of the $m$ features under each of the $N$ permutations), and $\gamma \in (0, 1)$ reflects a controllable confidence level (e.g., $\gamma = 0.05$). Since the $\tau_d$-th quantile of $m \cdot N$ samples from Uniform$(0, 1)$ is at least $l_d$ with high probability, we can establish:

$$\mathbb{P}\left(p_j^{(r)} \geq \tau_d \,\middle|\, Q(P \mid l_d) \geq \tau_d\right) \geq 1 - \frac{\gamma}{k} \tag{S5}$$

In words, if the $l_d$-th quantile of the empirical p-values $P$ is at least $\tau_d$, then the $\tau_d$-th quantile of the underlying distribution of $P$ is at least $\tau_d$ with high probability. If Eq. (S5) holds for each $d \in \{1, ..., k\}$ then we conclude that $P$ is calibrated with probability $\geq 1 - \gamma$ (due to the union bound).

If $P$ is calibrated, then $\{q_j\}$ can be used for deriving final gene-level p-values following Algorithm S1. Otherwise, we update $\{q_j\}$ by increasing by a small value $\delta$ (e.g., 0.01 or 0.05) the quantile $q_{j^*}$ of the gene

$j^*$ with the overall lowest p-values across permutations:

$$j^* = \underset{j \in \{t | q_t \in [0,1]\}}{\operatorname{argmin}} \prod_{r=1}^{N} \psi\left(p_{j1}^{(r)}, ..., p_{ju}^{(r)} \,\middle|\, q_j\right) \tag{S6}$$

We repeat this procedure and keep updating $\{q_j\}$ until we reach calibration. At each iteration, we include in $P$ only genes in $\{j \mid q_j \in [0,1]\}$ (i.e., we exclude genes that we deem not possible to calibrate). Note that Equation (S6) essentially informs us about the gene with the lowest likelihood under the null of a calibrated model (i.e., under $\text{Uniform}(0,1)$). As such, $j^*$ corresponds to the gene with the largest evidence of miscalibration and, therefore, the largest evidence for insufficiently large $q_j$. The full procedure is summarized in Algorithm S2.

**Algorithm S2** Estimating quantiles for robust differential analysis

**Input**: $\{X_i\}, G_0, G_1, u, s, N$

$\forall j : q_j = 0$<br>
Sample permutations $\pi_1(y), ..., \pi_N(y)$<br>
**for** $r \leftarrow 1, ..., N$ **do**<br>
$\quad$ Sample $u$ pairs of $s$-sized subsets of samples $(S_1^{(0)}, S_1^{(1)}), ..., (S_u^{(0)}, S_u^{(1)})$,<br>
$\quad\;\;$ s.t., $\forall l : S_l^{(0)} \subseteq G_0(\pi_r(y))$ and $S_l^{(1)} \subseteq G_1(\pi_r(y))$.<br>
$\quad$ **for** $j \leftarrow 1, ..., m$ **do**<br>
$\quad\quad$ **for** $l \leftarrow 1, ..., u$ **do**<br>
$\quad\quad\quad$ Calculate p-value $p_{jl}^{(r)}$ by using $\{X_i\}_{i \in S_l^{(0)}}$ and $\{X_i\}_{i \in S_l^{(1)}}$ in differential analysis.<br>
$\quad\quad$ **end for**<br>
$\quad$ **end for**<br>
**end for**<br>
**for** $j \leftarrow 1, ..., m$ **do**<br>
$\quad$ $s_j \leftarrow \prod\limits_{r=1}^{N} \psi\left(p_{j1}^{(r)}, ..., p_{ju}^{(r)} \,\middle|\, q_j\right)$<br>
**end for**<br>
**while** the set $\left\{\psi\left(p_{j1}^{(r)}, ..., p_{ju}^{(r)} \,\middle|\, q_j\right)\right\}_{r, j \in \{t | q_t \in [0,1]\}}$ is not *calibrated* **do**<br>
$\quad$ $j^* \leftarrow \underset{j \in \{t | q_t \in [0,1]\}}{\operatorname{argmin}} \{s_j\}$<br>
$\quad$ $q_{j^*} \leftarrow q_{j^*} + \delta$<br>
$\quad$ $s_{j^*} \leftarrow \prod\limits_{r=1}^{N} \psi\left(p_{j^*1}^{(r)}, ..., p_{j^*u}^{(r)} \,\middle|\, q_{j^*}\right)$<br>
**end while**

**Output**: $\{q_j\}$

##### S1.5 Binomial-based gene-level p-values

We consider an alternative approach for calculating gene-level p-values using the Binomial distribution instead of the Beta distribution. Without loss of generality, assume a positive (negative) statistic of the DE test of choice indicates over-expression (under-expression) with condition $y$. Under the null, a statistic calculated based on an unconfounded data subsample is equally likely to admit either a positive or a negative value, a fact that can be used for calibration and quantile estimation.

Formally, let $X_{jl}$ be an indicator random variable for whether the statistic for subsample $l$ is positive. Assuming 0 is a possible statistic value (i.e., a “tie” in expression between the two condition groups), for simplicity, suppose the realization $x_{jl}$ is assigned as either 0 or 1 at random in such tie events. We define

$q_j$ as the minimal quantile of $\{p_{jl}\}_l$ above which all p-values are expected to follow $\mathrm{U}(0, 1)$ under the null. Thus, the $(1 - q_j)u$ data subsamples corresponding to the largest p-values are expected to be unconfounded under the null, and the corresponding $x_{jl}$ of each of these $(1 - q_j)u$ subsets merely reflects a coin flip with probability 0.5 (and a positive or a negative statistic is equally likely). In other words, we assume:

$$X_j := \sum_{l \in B_j} X_{jl} \sim \mathrm{Binom}\left((1 - q_j)u, 0.5\right) \tag{S7}$$

$$\text{s.t., } B_j = \{k \mid p_{jk} \geq Q(p_{j1}, ..., p_{ju} \mid q_j)\}$$

This view allows us to consider an alternative $\psi$ for calculating gene-level p-values:

$$p_j := \psi(p_{j1}, ..., p_{ju} \mid q_j) \triangleq \min\left\{F_{\mathrm{Binom}}\left(x_j; (1 - q_j)u, 0.5\right), 1 - F_{\mathrm{Binom}}\left(x_j; (1 - q_j)u, 0.5\right)\right\} \tag{S8}$$

where $x_j$ is the realization of $X_j$. Note that $p_j$ is a two-sided gene-level p-value, which accounts for the possibility that the gene may be either over- or under-expressed with the condition.

Similarly to the Beta-based $\psi$ function, the definition in Eq. (S8) can, in principle, be used for calibrating quantiles and calculating gene-level p-values. However, unlike the Beta case, the expected violation of the inter-subsample independence assumption in Eq. (S8) does not necessarily result in conservative p-values. Particularly, $\{X_{jl}\}_l$ may be biased even under the null due to the expected positive dependence across subsamples, potentially leading to systematic enrichment of either positive or negative statistics (and, therefore, to deflated p-values). Furthermore, in true DEGs, if the true DE signal is stronger than the confounding effects, then the $(1 - q_j)u$ subsamples with the largest p-values are expected to be enriched in confounded subsamples. This may bias the direction of effect (and thus the p-value) due to the confounding effects and, therefore, either attenuate real signals or emphasize confounding effects.

In spite of their expected limitations, Binomial-derived p-values have one compelling property: in some cases, such as samples with small numbers of cells, pooling signals across subsamples based on their direction rather than p-values may be more sensitive. In particular, Binomial-derived p-values may be more sensitive to identify weak confounding effects and alleviate the risk of underestimating $\{q_j\}$. Therefore, in practice, we leverage the benefits of the Binomial-derived p-values while avoiding their drawbacks.

We learn $\{q_j^{(0)}\}$ by applying Algorithm S2 while using Binomial-derived p-values and then setting $\{q_j^{(0)}\}$ as the initial $\{q_j\}$ values for a subsequent calibration using Algorithm S2, this time based on Beta-derived p-values. Since the second calibration step cannot decrease the values $\{q_j\}$, and given the potentially better sensitivity of Binomial-based p-values to detect confounding effects, this “double calibration” procedure is expected to improve our confidence that the estimated $\{q_j\}$ are sufficiently large. Eventually, given the estimated quantiles, we use the conservative and theoretically justified Beta-derived p-values for calculating the final p-values.

In our robust DC analysis, however, we empirically observe that double calibration is not needed (and may result in overly stringent quantile estimation). Therefore, in the application of our framework to robust DC analysis, we only consider Beta-based p-values for calibration.

##### S1.6 The effect of systematic confounders

In Algorithm S2, we estimate the quantiles $\{q_j\}$ using random permutations of the condition labels. Under the assumption of no systematic confounding, this is justified since, under the null, we expect the same level of incidental confounding whether the labels are permuted or not. This rationale does not hold in the presence of systematic confounders, such as ascertainment and experimental biases, which we expect to be present in observational single-cell data. Permutations tend to break such systematic confounders, which may result in the underestimation of $\{q_j\}$.

Empirically, somewhat surprisingly, we observe that our approach controls FDR across tasks (DE and DC), datasets, and conditions. We observe this result even in large datasets, which are not expected to be greatly affected by incidental confounders, and despite the fact that we do not explicitly account for any covariates in our analysis. This suggests that, in practice, our approach effectively mitigates both incidental and systematic confounders.

Systematic confounders that are not consistent across all data subsamples can, in principle, be addressed, provided that sufficiently large $\{q_j\}$ quantiles are used in Algorithm S1. While our quantile estimation does not explicitly account for systematic confounders, the empirical control of FDR can be explained, at least in part, by our conservative p-value calculation and quantile estimation. As described earlier, the Beta-based p-values are conservative. In addition, our permutation-based quantile calibration is based on calibrating p-values with respect to a distribution that stochastically dominates $\text{Uniform}(0, 1)$. In conjunction with the double calibration combining Binomial-based p-values, these factors are expected to lead to an overestimation of the quantiles with respect to the level of incidental confounding effects. This, in turn, is expected to mitigate the effect of systematic confounding. That said, in the presence of sufficiently strong systematic confounding effects, this overestimation of the quantiles may not be sufficient to control FDR.

##### S1.7 Implementation notes

Instead of initializing $\forall j : q_j = 0$ at the beginning of Algorithm S2, we speed up computation by initially assigning each gene the lowest quantile that does not show statistically significant evidence for non-calibration at a genome-wide level. Specifically, for every gene $j \in \{1, ..., m\}$, we define and set the initial $q_j$ as follows:

$$
\begin{gathered}
q_j = \min_{q \in [0,1]} q \\
\text{s.t.,} \ \min_{r \in \{1,...,N\}} \left\{ \psi \left( p_{j1}^{(r)}, ..., p_{ju}^{(r)} \mid q \right) \right\} > \frac{\alpha}{mN}
\end{gathered}
\tag{S9}
$$

where $\alpha \in (0, 1)$ reflects a user-defined confidence level; in our analysis, we used $\alpha = 0.05$. Note that for some genes, Equation (S9) may not be satisfied for any quantile (i.e., not even for $q_j = 1$); such genes are excluded from the analysis. Finally, when calculating $\{s_j\}$ in Algorithm S2, we replace the products with sums of logarithms to avoid numerical instability.

##### S1.8 Choice of statistical tests and hyperparameters

In principle, any statistical test that allows calculating p-values can be used in Algorithms S1 and S2 for robust differential analysis. In our analysis, we used a simple t-test for DE analysis and a simple chi-squared test for DC analysis. We chose these tests for several reasons. First, they are known to perform poorly on single-cell data in terms of their calibration [28, 29]; calibrating these methods is, therefore, expected to be more challenging than calibrating less sensitive methods. Therefore, these methods provide a better test case for our framework. Second, these tests are computationally very efficient, which allowed us to benchmark our framework on a wide range of scenarios and bootstrap each scenario to quantify the variation in performance, despite the large number of data subsamples and the multiple permutations evaluated in each run.

Another reason is that both tests are overly sensitive when applied in the cell space (as opposed to “pseudo-bulk” tests), as we do here. In the context of our robust analysis, this property allows both calibration by estimating sufficiently high quantiles (due to the high sensitivity to detect confounding effects) and high power in the presence of a true signal. Pseudo-bulk tests, on the other hand, are known to be far less sensitive and are, therefore, likely to be underpowered when used in our robust differential analysis.

The subset size parameter controls both the power to identify differential features and the level of calibration. Specifically, small subset sizes are more likely to generate data subsamples matched for confounders and, thus, more likely to allow calibration. This, however, comes at the cost of reduced power. Conversely, large subset sizes are expected to be more sensitive to detect real signal; however, that comes at an increased risk of miscalibration and Type I error inflation. One consideration in determining the subset size is the dataset size (i.e., the number of samples). Large datasets allow more diverse combinations of samples, increasing the likelihood of obtaining subsamples matched for confounders, even with relatively large subset sizes; more data subsamples may be needed in that case, though. Hence, a sensible strategy is to increase the subset size and the number of data subsamples with the sample size. If strong systematic confounding effects are known to be present in the data, one should favor using a small subset size (1 or 2), regardless of the sample size.

##### S1.9 On the estimation of robust effect sizes

Our framework tests, per gene, whether a robust differential signal exists while controlling FDR; it does not provide robust estimates of effect size (e.g., log fold-changes). The reason lies in what makes the testing procedure work. For hypothesis testing, we have a known reference distribution under the null: p-values computed from an unconfounded subsample follow $\mathrm{U}(0, 1)$. This known null is what lets us calibrate the gene-specific quantile $q_j$ and, from the $(1 - q_j)$ fraction of subsamples with the largest p-values, produce a gene-level p-value that controls Type I error (Algorithms S1, S2).

Effect sizes have no comparable known null distribution to calibrate against. The only reference at hand is the quantile $q_j$ already estimated from the p-values, so a natural attempt at robust estimation would reuse it — estimating gene $j$’s effect from the per-subsample effect size estimates over the same $(1 - q_j)$ fraction of largest-p-value subsamples in the observed, unpermuted data. This fails for two reasons.

First, the subsamples above the quantile are not guaranteed to be unconfounded. The quantile is calibrated so that the resulting gene-level p-value is valid (more precisely, conservative; see S1.3) under the null; it does not certify that any individual retained subsample is free of confounding in the observed data. For a true DEG, these largest-p-value subsamples can in fact be enriched for confounded subsamples in which the confounding opposes the true effect, so effect sizes estimated from them would be biased — possibly toward zero, or even in the wrong direction. This does not compromise the binary DE decision, because the effect values themselves are never used for testing: confounding that weakens the apparent signal in a retained subsample only reduces the statistical evidence (i.e., larger gene-level p-value), making the test more conservative rather than inflating false positives. For estimation, by contrast, this same bias is not absorbed into a conservative direction but propagates directly into any direct effect-size estimate based on these subsamples.

Second, even if none of the $(1 - q_j)$ fraction of retained subsamples are confounded, using them for a direct effect size estimation (e.g., by taking the mean effect size across them) is conservative by construction. The estimated $q_j$ is, by construction, conservative with high probability (see S1.3), so the retained $(1 - q_j)$ fraction consists of the subsamples with the weakest apparent signal. Estimating an effect from the weakest-signal subsamples is expected to systematically underestimate its magnitude, and the more conservative the quantile, the stronger this attenuation.

Effect sizes may still be reported as descriptive, non-robust summaries computed on the full data. Robust effect-size estimation would require a different approach and is beyond the scope of this work.

### S2 Robust contrastive learning

#### S2.1 Preliminaries: contrastive learning

A standard single-cell analysis workflow involves learning cell representations or embeddings that capture cellular heterogeneity in the data. These representations are typically learned using unsupervised latent variable models, such as principal component analysis (PCA) [30] and variational autoencoders (VAE)[31]. These methods learn representations that emphasize dominant variation — sources of variation that correlate with many features in the data. In single-cell data, these dominant sources of variation typically represent cell identity, cell state, and technical artifacts.

As a result, standard embeddings may obscure subtle but biologically meaningful cellular heterogeneity that may hinge on small numbers of features. This limitation is particularly relevant in case-control studies aiming to uncover meaningful variation within the case group, which may be more subtle compared to the dominant sources of variation in the data. To address this, we learn contrastive representations that highlight intra-case heterogeneity, offering a more nuanced, condition-centric view that may be masked in standard embeddings.

Contrastive learning is most commonly regarded as a technique for training machine learning models to distinguish between similar and dissimilar data points by learning a representation space where related samples are closer together and unrelated samples are farther apart [32]. However, this technique can be more broadly defined as leveraging group labels to guide unsupervised pattern detection, capturing patterns that are enriched, unique, or distinct across different groups. We focus on learning intra-case heterogeneity via contrastive representations that demonstrate higher cellular heterogeneity among cells from case samples compared to cells from controls.

Unlike most contrastive models, we are not interested in reducing within-group variation in both condition groups. Instead, we seek a representation that captures low within-group variation in control cells but high within-group variation in case cells. Moreover, while most contrastive learning models enforce dissimilarity between the two groups in the representation space, we refrain from this constraint, acknowledging that some cells from case samples may have the control phenotype. Several methods for contrastive representation of intra-case heterogeneity have been proposed in the context of single-cell genomics [33, 34].

##### S2.2 A simple contrastive learning objective

Using the same notation as in the robust differential analysis, we denote $X^{(0)} = \{X_i\}_{i \in G_0}$ and $X^{(1)} = \{X_i\}_{i \in G_1}$. Our goal is learning a contrastive representation in which cells from $X^{(1)}$ demonstrate increased variation compared to cells from $X^{(0)}$. We consider an objective that aims at finding a projection of the data that maximizes the ratio of variances between these two groups of cells in the representation space:

$$
\begin{gathered}
\max_{v \in \mathbb{R}^m} \frac{v^T K(X^{(1)}, X^{(1)}) v}{v^T K(X^{(0)}, X^{(0)}) v} \\
\text{s.t. } \|v\|_2 = 1
\end{gathered}
\tag{S10}
$$

where $K \in \mathbb{R}^{m \times m}$ is a pre-computed gene-by-gene kernel matrix. In our work, we set the kernel function to be a linear dot product, that is, $K(X, X) = X^T X$, which is not only computationally convenient but also appears sufficiently powerful in our analysis. More generally, however, $K$ can be pre-computed based on any cell embedding model, or alternatively, the kernel function can be learned as part of the optimization (i.e., we can learn the parameters of the kernel function jointly with $v$).

An intuition into the objective in Eq. (S10) can be obtained by eliminating its denominator. In that case, under a linear kernel, the optimization is equivalent to finding the top eigenvector of the covariance matrix of $X^{(1)}$, which is also the top principal component of $X^{(1)}$ (assuming the data is centered). The denominator in Eq. (S10) contributes a contrastive regularization component, by which we constrain the solution to a subspace of the features in which cells from $X^{(1)}$ are more variable compared to cells from $X^{(0)}$.

Similarly to finding principal components, learning multiple contrastive projection vectors $\{v_i\}$ is possible by conditioning on previously computed vectors. To learn the $k$-th projection vector, we add to Eq. (S10) a set of constraints requiring the projection result $X^{(1)}v$ to be orthogonal to the projection result based on each of the previously learned vectors $v_1, ..., v_{k-1}$.

Eq. (S10) reduces to a solution similar to the one proposed by contrastive PCA (cPCA) [33], which optimizes the difference between the numerator and denominator of Eq. (S10) under a linear $K$. However, optimizing the difference requires the cPCA formulation to consider a contrastive hyperparameter that scales the term in the denominator of Eq. (S10), thereby determining the level of subspace regularization [33]. Switching the difference to a ratio, on the other hand, renders this contrastive hyperparameter unnecessary since including a single multiplicative term will no longer affect the solution when using a ratio objective.

This ratio objective yields a steeper gradient compared to a linear term, and while numerical optimization of a ratio objective can be unstable, its robust version that we describe next induces considerable constraints on the ratio. Empirically, this leads to stable optimization. For these reasons, we consider Eq. (S10) to be a natural objective for developing a robust contrastive learning model.

##### S2.3 A max-min formulation

Eq. (S10) may fail to learn a generalizable contrastive model in the presence of contrastive confounding effects — sources of variation enriched in $G_1$ compared to $G_0$. To find a robust solution that is more likely to generalize, we adapt Eq. (S10) to direct the solution based on the subsets $S_l^{(0)}, S_l^{(1)}$ that represent the data subsample with the worst (i.e., lowest) variance ratio:

$$
\begin{gathered}
\max_{v \in \mathbb{R}^m} \min_{S_l^{(0)}, S_l^{(1)}} \frac{\sum_{i \in S_l^{(1)}} v^T K(X_i, X_i) v}{\sum_{j \in S_l^{(0)}} v^T K(X_j, X_j) v} \\
\text{s.t., } \|v\|_2 = 1
\end{gathered}
\tag{S11}
$$

This formulation falls into a well-studied class of min-max (or max-min) problems that are often used to induce robustness to out-of-sample distributions [35–38]. Intuitively, if unconfounded subsamples $(S_l^{(0)}, S_l^{(1)})$ exist, then a large ratio of the inner term of Eq. (S11) is possible for these subsamples only if $v$ captures a real (i.e., unconfounded) contrastive signal. In such cases, an optimal solution will not target confounding effects; otherwise, it will result in a low final ratio due to the confounding effects being absent from the unconfounded subsamples.

The underlying assumption of the proposed approach is that generalizable contrastive variation exists in all subsamples. This assumption would be overly stringent for the differential analysis application, which may be severely underpowered to identify statistical evidence for differential expression or composition in every possible data subsample. However, in Eq. (S11), we seek a generalizable combination of the genes rather than an association with a single feature, which allows pooling statistical signals across multiple genes involved or correlated with the intra-case heterogeneity of the condition.

Solving the problem in Eq. (S11) is not straightforward since the objective is not smooth. Instead of minimizing over discrete subsets of samples in the inner term, we consider weighted combinations of the samples that represent all possible weighted data subsamples. In place of subsamples $\{S_l^{(0)}, S_l^{(1)}\}$, we consider non-negative weight vectors $w_0 \in \mathbb{R}^{n_0}, w_1 \in \mathbb{R}^{n_1}$ for the samples in $G_0$ and the samples in $G_1$, respectively, and solve:

$$
\begin{gathered}
\max_{v \in \mathbb{R}^m} \min_{w_0 \in \mathbb{R}^{n_0}, w_1 \in \mathbb{R}^{n_1}} \frac{\sum_{i \in G_1} (w_1)_i v^T K(X_i, X_i) v}{\sum_{j \in G_0} (w_0)_j v^T K(X_j, X_j) v} \\
\text{s.t., } \|v\|_2 = 1 \\
\|w_0\|_1 = s \\
\|w_1\|_1 = s \\
\forall i : 0 \leq (w_1)_i \leq 1 \\
\forall j : 0 \leq (w_0)_j \leq 1
\end{gathered}
\tag{S12}
$$

where $s$ is the subset size. The following result further justifies the formulation in Eq. (S12).

**Theorem 1.** *The relaxed problem in Eq. (S12) and the original problem in Eq. (S11) have the same solutions.*

*Proof.* We first note that the original problem in Eq. (S11) corresponds to selecting exactly $s$ samples from each of $G_0, G_1$ and assigning them weights of 1, while all other weights are 0, making it a feasible solution for the relaxed problem in Eq. (S12). Since the relaxed problem minimizes over a larger feasible set, its inner minimum cannot exceed that of the original problem; it therefore remains to show that it cannot be strictly lower either.

Fix $v$ and let $g(i) = v^T K(X_i, X_i) v$, which is non-negative since $K(X_i, X_i)$ is positive semi-definite. The numerator in Eq. (S12) then depends only on $w_1$, the denominator depends only on $w_0$, and the constraints on $w_0$ and $w_1$ are separable. Since $g$ is non-negative, the inner minimum is therefore attained by minimizing the numerator with respect to $w_1$ and, separately, maximizing the denominator with respect to $w_0$.

The weights $w_0$ and $w_1$ are each constrained to a set of the form $W_s = \{w \mid \|w\|_1 = s, \forall i : 0 \leq w_i \leq 1\}$, differing only in dimension. We note that for any such $w$, the weighted sum $\sum_i w_i g(i)$ cannot fall below the sum of the $s$ smallest values of $g$. To see this, let $S$ be the set of indices of these $s$ values and let $\tau = \max_{i \in S} g(i)$. Compared with assigning a weight of 1 to each element of $S$, the constraint $w_i \leq 1$ implies that $w$ can only remove weight from indices in $S$, while the constraint $w_i \geq 0$ implies that it can only add weight at indices outside $S$. Since $\|w\|_1 = s = |S|$, the total weight removed equals the total weight added. The weight is removed from values of at most $\tau$ and added at values of at least $\tau$, and the sum therefore cannot decrease. The same rationale, applied to the $s$ largest values of $g$, shows that $\sum_i w_i g(i)$ cannot exceed their sum.

Applying this to the numerator and to the denominator, both are optimized by binary weights — assigning 1 to the $s$ samples in $G_1$ with the smallest values of $g$, and to the $s$ samples in $G_0$ with the largest values of $g$. These correspond to a pair of discrete data subsets of size $s$, and the inner minimum of Eq. (S12) therefore coincides with the inner minimum of Eq. (S11).

Since the above holds for any $v$, the two problems share the same objective as a function of $v$, and therefore the same solutions.

$\square$

##### S2.4 Optimization

For $j \in G_0, i \in G_1$ let $Z_j^{(0)} \equiv K(X_j, X_j)$ and $Z_i^{(1)} \equiv K(X_i, X_i)$. In this work, we use a linear kernel, thus, $Z_j^{(0)} = X_j^T X_j, Z_i^{(1)} = X_i^T X_i$. We further define $Z^{(0)} \equiv (X^{(0)})^T X^{(0)}$ and $Z^{(1)} \equiv (X^{(1)})^T X^{(1)}$.

We reformulate the problem in Eq. (S12) to the following equivalent min-max problem, to which we further add constraints to allow learning multiple contrastive projection vectors:

$$\min_{v \in \mathbb{R}^m} \max_{w_0 \in \mathbb{R}^{n_0}, w_1 \in \mathbb{R}^{n_1}} f(v, w_0, w_1) \tag{S13}$$

$$f(v, w_0, w_1) \equiv \frac{v^T \left( \sum_{j \in G_0} (w_0)_j Z_j^{(0)} \right) v}{v^T \left( \sum_{i \in G_1} (w_1)_i Z_i^{(1)} \right) v}$$

$$\text{s.t., } \|v\|_2 = 1 \tag{S14}$$

$$\|w_0\|_1 = s \tag{S15}$$

$$\|w_1\|_1 = s \tag{S16}$$

$$\forall j : 0 \leq (w_1)_j \leq 1 \tag{S17}$$

$$\forall i : 0 \leq (w_0)_i \leq 1 \tag{S18}$$

$$\forall h \in \{1, ..., k - 1\} : v^T Z^{(1)} v_h = 0 \tag{S19}$$

The constraints in Eq. (S19) require that applying the projection $v$ to the data of the samples in $G_1$ will result in a component orthogonal to the projection results based on the $k - 1$ previously computed components.

We concurrently minimize $f(v, w_0, w_1)$ with respect to $v$ and maximize it with respect to $w_0, w_1$ via gradient descent ascent, based on the gradient of $f$:

$$
\nabla f \begin{pmatrix} v_1 \\ \vdots \\ v_m \\ (w_0)_1 \\ \vdots \\ (w_0)_{n_0} \\ (w_1)_1 \\ \vdots \\ (w_1)_{n_1} \end{pmatrix} = \begin{pmatrix} | \\ \frac{2\left(v^T \tilde{Z}^{(1)} v\right)\tilde{Z}^{(0)} v - 2\left(v^T \tilde{Z}^{(0)} v\right)\tilde{Z}^{(1)} v}{\left(v^T \tilde{Z}^{(1)} v\right)^2} \\ | \\ \frac{v^T Z_1^{(0)} v}{v^T \tilde{Z}^{(1)} v} \\ \vdots \\ \frac{v^T Z_{n_0}^{(0)} v}{v^T \tilde{Z}^{(1)} v} \\ -\frac{\left(v^T Z_1^{(1)} v\right)\left(v^T \tilde{Z}^{(0)} v\right)}{\left(v^T \tilde{Z}^{(1)} v\right)^2} \\ \vdots \\ -\frac{\left(v^T Z_{n_1}^{(1)} v\right)\left(v^T \tilde{Z}^{(0)} v\right)}{\left(v^T \tilde{Z}^{(1)} v\right)^2} \end{pmatrix} \tag{S20}
$$

where $\tilde{Z}^{(0)} = \sum_{j \in G_0} (w_0)_j Z_j^{(0)}$ and $\tilde{Z}^{(1)} = \sum_{i \in G_1} (w_1)_i Z_i^{(1)}$. Effectively, this reduces to applying a standard gradient descent based on $\tilde{\nabla} f$, a modified version of $\nabla f$, in which we negate the partial derivatives with respect to $w_0, w_1$.

To satisfy the problem's constraints, in each iteration of the optimization, following a standard gradient descent update step, we apply a projection step using quadratic programming. The projection step allows us to find the closest parameters vector (in terms of Euclidean distance) that satisfies the linear constraints in Eq. (S15)-(S19). The result of this projection is then normalized to satisfy the non-linear constraint in Eq. (S14). This projected gradient descent-ascent procedure is summarized in Algorithm S3.

**Algorithm S3** Projected gradient descent ascent for robust contrastive learning

**Input**: $\{Z_j^{(0)}\}, \{Z_i^{(1)}\}, G_0, G_1$

Initialize $v^{(0)} \in \mathbb{R}^m, w_0^{(0)} \in \mathbb{R}^{n_0}, w_1^{(0)} \in \mathbb{R}^{n_1}$.<br>
$\theta := [v^{(0)}, w_0^{(0)}, w_1^{(0)}]^T$<br>
**while** $\theta$ did not converge **do**<br>
$\quad \theta \leftarrow \theta - \eta \tilde{\nabla} f$ $\triangleright$ Gradient descent step<br>
$\quad \theta \leftarrow \underset{\theta^*}{\operatorname{argmin}} \, \|\theta^* - \theta\|_2^2$ s.t., the constraints in Eq. (S15)-(S19) are satisfied $\triangleright$ Projection step<br>
$\quad \theta[1:m] \leftarrow \frac{\theta[1:m]}{\|\theta[1:m]\|_2}$ $\triangleright$ For satisfying Eq. (S14)<br>
**end while**

**Output**: $\theta$
